# Proteomic and phenotypic profiling link diphthamide biosynthesis proteins to ergosterol and membrane biology

**DOI:** 10.64898/2026.12.18.775285

**Authors:** Lauren E. Mazurkiewicz, Zhejing Xu, Scott M. Coyle, Amy M. Weeks

## Abstract

Diphthamide is a highly conserved post-translational modification of translation elongation factor 2 whose biosynthesis in eukaryotes requires at least seven conserved proteins that catalyze four chemical transformations. Disruption of the diphthamide biosynthesis pathway causes severe developmental and physiological defects in higher organisms, but how the established biochemical functions of the Dph proteins relate to these consequences remains unresolved. Here, we applied multiple complementary proteomics approaches focused on Dph2, an enzyme involved in the first step of diphthamide biosynthesis, to uncover new roles for Dph2 in ergosterol biology and membrane-associated processes in *Saccharomyces cerevisiae*. Interaction proteomics experiments showed that Dph2 physically associates with enzymes in the ergosterol biosynthetic pathway, and phenotypic profiling revealed that loss of Dph2 alters sensitivity to drugs targeting ergosterol biosynthesis. Deletion of *DPH2* also disrupts the normal intracellular distribution of ergosterol, alters the localization of the plasma membrane arginine permease Can1, confers resistance to the toxic arginine analog canavanine, and alters sensitivity to cell wall stress. Consistent with these phenotypic observations, thermal proteome profiling revealed that loss of Dph2 alters the thermal stability of several proteins involved in membrane-associated biological processes. Together, our results reveal a previously unappreciated connection between diphthamide biosynthesis proteins and ergosterol and membrane biology, and demonstrate the utility of an enzyme-centric proteomics approach for interrogating the cellular roles of specialized post-translational modification enzymes.

## Introduction

Diphthamide (Dph) is a unique post-translational modification of translation elongation factor 2 (EF2) that is highly conserved in eukaryotes and archaea (1). Together with hypusine, Dph belongs to a small class of highly specialized modifications involved in the elongation steps of translation (2). Dph modification of EF2 contributes to translational fidelity by suppressing ribosomal frameshifting (3, 4) and serves as the molecular target of diphtheria toxin, which ADP-ribosylates EF2 to inhibit protein synthesis and induce cell death (5, 6). Although yeast lacking Dph retain relative normal cell viability (3, 7), disruption of the Dph biosynthesis pathway causes severe developmental and physiological defects in higher organisms (8–12). Understanding how the established biochemical functions of Dph relate to its high evolutionary conservation and the diverse consequences associated with disruption of the Dph pathway is therefore an important challenge.

Dph modification of eukaryotic EF2 (eEF2) occurs on a specific His residue and requires at least seven conserved proteins that catalyze four biosynthetic steps (**Fig. 1A**) (1). In the first step of the reaction, Dph1-Dph4 are required for transfer of a 3-amino-3-carboxypropyl (ACP) group from *S*-adenosylmethionine to C-2 of the imidazole ring (13). Dph5 then catalyzes trimethylation of the amine and methylation of the carboxylate of the eEF2-bound ACP group (14, 15). Dph7 catalyzes removal of the *O*-methyl group (15), which is then amidated to produce diphthamide (16). To date, EF2, a conserved G-protein involved in ribosome translocation during translation, is the only known site of Dph modification (**Fig. 1B**) (2). Dph modification of EF2 plays a role in a critical step of protein biosynthesis, the coordinated movement of mRNA and tRNA on the ribosome (17). Dph is proposed to enhance translational fidelity by directly interacting with mRNA and rRNA in the ribosomal decoding center, suppressing frameshifting (4, 18). Consistent with this biochemical function, deletion of individual Dph biosynthetic genes has been linked to altered translation of specific transcripts. For example, deletion of Dph2 in yeast altered translation of two proteins in the target of rapamycin complex 1 (TORC1) pathway (19), while deletion of Dph4 in human cells altered translation of the ribonucleotide reductase subunit RRM1 (20).

**Figure 1.**
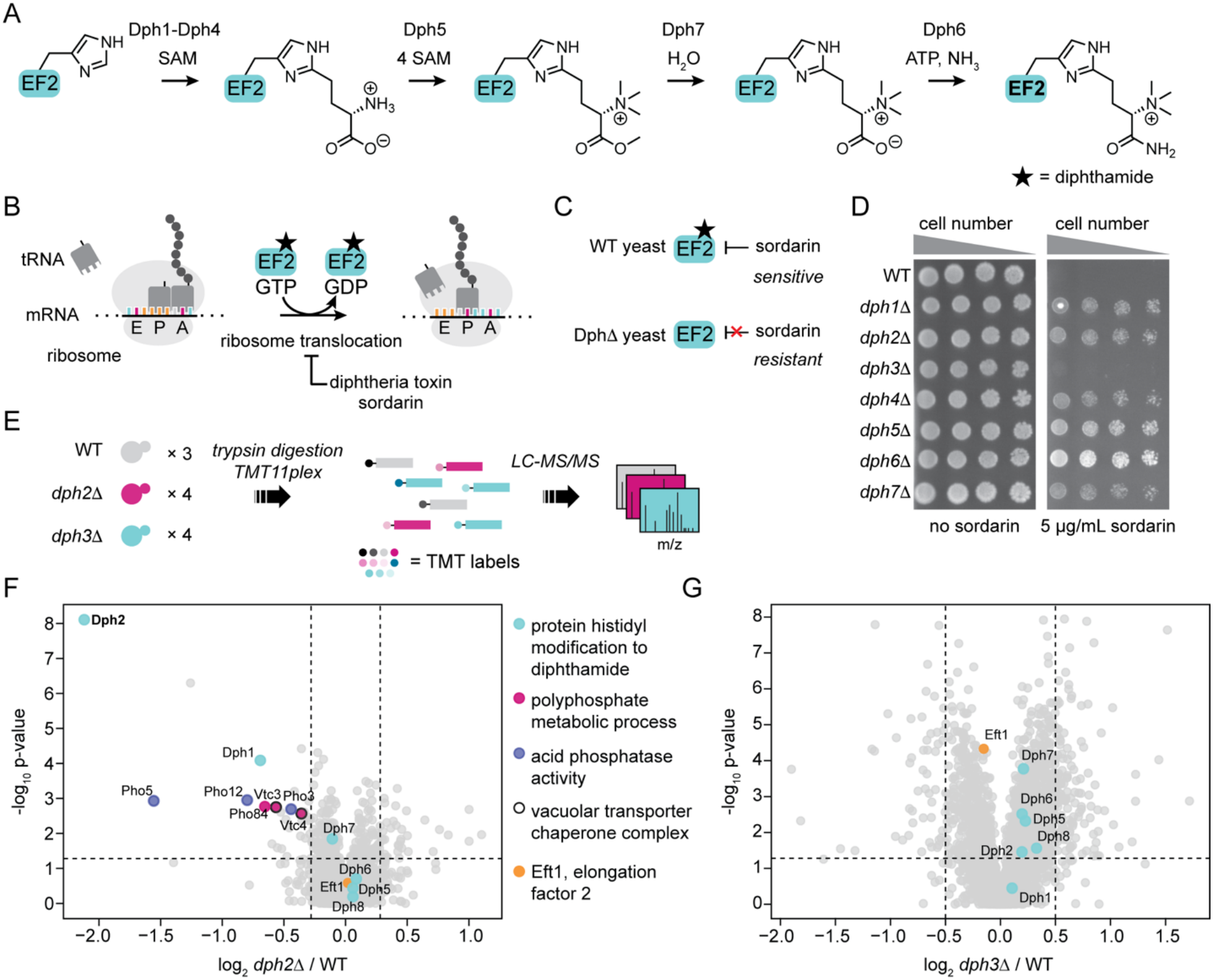
Individual deletions of the diphthamide biosynthetic genes *DPH2* and *DPH3* have distinct effects on global protein abundance. (A) Diphthamide (Dph) is a post-translational modification of histidine that is biosynthesized in at least four steps involving seven proteins (Dph1-Dph7). (B) Eukaryotic elongation factor 2 (eEF2), a G-protein involved in ribosome translocation during translation, is the only known target of Dph modification. (C) Yeast sensitivity to the protein synthesis inhibitor sordarin requires Dph-modified eEF2. (D) *DPH* gene deletion strains are resistant to sordarin while wild-type yeast are sensitive as determined using serial dilution spot assays in the absence (left) or presence (right) of 5 µg/mL sordarin. (E) Comparison of global protein abundance in wild-type (WT), *dph2Δ*, and *dph3Δ* yeast using TMT11plex quantitative proteomics. (F and G) Volcano plots showing changes in global protein abundance in (F) *dph2Δ* yeast and (G) *dph3Δ* yeast compared to wild-type yeast. Vertical lines indicate ±2 standard deviations (σ) from the mean abundance ratio and the horizontal line indicates a -log_10_ p-value of 1.3, corresponding to p = 0.05.

Genetic studies in both yeast and humans have implicated Dph biosynthetic genes in biological processes whose mechanistic connection to Dph’s role in translation is unclear. While some Dph-associated phenotypes can be interpreted in the context of translational fidelity, others arise based on the well-documented moonlighting functions of individual Dph proteins. For example, in yeast, Dph3 (also known as Kti11) plays a role in electron transfer to the Elongator complex (21, 22), Dph4 (also known as Jjj3) functions as a chaperoning factor in SRP-independent protein translocation (23), and Dph7 (also known as Ere1 and Rtt2) is involved in endosomal recycling through its membership in the retromer complex (24) and also modulates ribosomal DNA transcription (25). While genetic and biochemical approaches have proven powerful for revealing functions of many Dph proteins, few studies have applied mass spectrometry (MS)-based proteomics methods to interrogate Dph pathway biology (20). Such approaches have transformed our understanding of many other PTM pathways. For example, PTM enrichment proteomics and signaling enzyme interactomics studies have revealed substrates and partners of kinases (26, 27) and ubiquitin ligases (28–30), while thermal proteome profiling has been applied for discovery of functional PTM sites (31, 32) and protein-protein interactions (33). Application of MS-based, enzyme-centric proteomics approaches to the Dph pathway would enable unbiased interrogation of the biological functions of Dph biosynthetic proteins without assuming that these functions depend on the Dph modification.

Here, we applied multiple complementary proteomics approaches to gain new insights into Dph protein function in *Saccharomyces cerevisiae*. We show that deletion of *DPH2* has a modest impact on the global proteome, including a decrease in the abundance of proteins involved in polyphosphate metabolism, while deletion of *DPH3* remodels the proteome more dramatically, consistent with its pleiotropic functions. Using multiple interaction proteomics methods, we show that Dph2 physically interacts with the biosynthetic machinery for ergosterol, a fungal sterol similar to cholesterol that serves to maintain cell membrane integrity, fluidity, and function (34). Thermal proteome profiling of wild-type and *dph2*Δ yeast revealed altered thermal behavior of proteins with known functional relationships to Dph2 as well as several proteins involved in lipid transfer, membrane organization, and protein trafficking. Consistent with a functional relationship between Dph proteins and ergosterol biology, deletion of *DPH2* altered sensitivity to drugs that target ergosterol biosynthesis, disrupted the normal intracellular distribution of ergosterol, and altered the localization of the plasma membrane arginine permease Can1 during arginine starvation. Together, our results reveal a previously unappreciated connection between Dph biosynthetic proteins and ergosterol biology and demonstrate the utility of an enzyme-centric approach to proteomics for interrogating the cellular roles of specialized post-translational modification enzymes.

## Experimental Procedures

### Yeast strains and growth conditions

Yeast strains used in this study are listed in **Supplementary Table S1**. Yeast knockout strains were derived from the haploid parental strain BY4742 (*MATα his3Δ1 leu2Δ0 lys2Δ0 ura3Δ0*) and were obtained from Horizon Discovery. The *dph1Δ*-*dph7*Δ gene deletion strains were verified by PCR (**Supplementary Figure S1**). Primers used for gene deletion verification are listed in **Supplementary Table S2.** Expected PCR product sizes are given in **Supplementary Table S3.** Yeast strains carrying TAP-tagged proteins were generated from the haploid parental strain BY4741 (*MATa his3Δ1 leu2Δ0 met15Δ0 ura3Δ0*) and were obtained from Horizon Discovery. *S. cerevisiae* strains were grown in YPD or synthetic complete media (SC) as described for each experiment. Yeast strains transformed with plasmids carrying the *LEU2* auxotrophic marker were grown in synthetic complete media lacking leucine (SC-Leu). Yeast strains were streaked onto agar media and each colony selected represents a different biological replicate. All yeast were grown at 30°C with 180 rpm shaking for liquid cultures unless otherwise noted. Overnight starter cultures were prepared prior to inoculation of fresh media for the experiments described.

### Construction of plasmids

Plasmids used in this study are listed in **Supplementary Table S4**. Plasmids were prepared using Gibson assembly and propagated using *E. coli* XL10. Primers were obtained from Integrated DNA Technologies, and full plasmid sequencing was completed by Plasmidsaurus. All plasmids use the pRS415 centromeric *S. cerevisiae* vector backbone containing the *LEU2* selection marker. Endogenous promoters were obtained by PCR amplification of 1000 bp upstream of the open reading frame of interest in the BY4742 genome (*Saccharomyces* Genome Database). Open reading frames for *DPH* genes were also amplified directly from the BY4742 genome. The TurboID sequence was obtained from Addgene plasmid #107167. The following V5 DNA sequence was used: 5ʹ-ggcaagcccatccccaaccccctgctgggcctggacagcacc-3ʹ. A 5× SG linker was used between *DPH2* and TurboID, encoded by the DNA sequence 5ʹ-tcaggaagcggatcaggaagcggatcagga-3ʹ. Site directed mutagenesis of *DPH* genes was carried out via overlap extension PCR using primers containing the mutations of interest. The Agilent Quikchange tool was used for primer design. Primers used for cloning and site directed mutagenesis are listed in **Supplementary Table S5**.

### Yeast transformation

Yeast were transformed using the lithium acetate-polyethylene glycol method as describe previously (35).Yeast (50 mL) were grown to mid-log phase and resuspended in 0.2 mL – 1 mL of LiAc/TE buffer (100 mM lithium acetate, 10 mM Tris-HCl pH 7.5, 1 mM EDTA). To 100 µL of yeast suspension, 10 µL boiled salmon sperm DNA (10 mg/mL), 2 µL purified plasmid (50 ng/µL), and 750 µL 40% (w/v) PEG 3350 in LiAc/TE were added, with brief, gentle vortexing between additions. Yeast transformation mixtures were incubated at 30°C for 45 min. DMSO (100 µL) was added to each transformation mixture, and cells were heat shocked for 15 min at 42°C. The cells were then pelleted, resuspended in YPD, and spread onto appropriate selection plates.

### Knockout yeast TMT quantitative proteomics sample preparation

Yeast culture (50 mL) were grown to an OD_600_ of 0.6 - 0.8 in synthetic complete media. Yeast were pelleted at 2,000 × g for 20 min at 4°C and were resuspended in urea lysis buffer (100 mM HEPES, pH 8, 8 M urea, 75 mM NaCl, 100 µM phenylmethylsulfonyl fluoride, Halt Protease Inhibitor Cocktail (Thermo Fisher Scientific), 5 mM EDTA). Cells were lysed via vortexing with glass beads for 2 min at room temperature followed by 2 min of cooling on ice. The vortex/cooling cycle was repeated two additional times. Lysate was clarified by centrifugation at 8,000 × g for 25 min at 4°C. The protein concentrations of clarified lysates were determined using the Pierce BCA Protein Assay Kit (Thermo Fisher Scientific). Reduction, alkylation, quenching, and digestion were performed in a ThermoMixer (Eppendorf) with shaking at 500 rpm. Samples were reduced with 5 mM DTT at 37°C for 1 h, followed by alkylation with 10 mM iodoacetamide at 25°C in the dark for 1 h. Alkylation was quenched by adding 10 mM DTT and incubating for 15 minutes at 25°C. Each sample was diluted using 50 mM HEPES, pH 8 such that the urea concentration was less than 1 M. For each sample, 150 µg of protein was combined with 5 µg trypsin/Lys-C (Promega) in a total volume of 500 µL and incubated overnight at 37°C.

Digested samples were acidified to pH < 3 with 5% TFA (approximately 1% TFA final concentration) and centrifuged at 10,000 × g for 10 min at room temperature to remove precipitate. Soluble peptides were desalted using SOLA HRP SPE 10mg/1mL cartridges (Thermo Fisher Scientific) using the following protocol: cartridges were conditioned with 500 µL acetonitrile and equilibrated with 2 × 1 mL 0.1% TFA. The acidified samples were loaded onto cartridges and the cartridges were washed with 2 × 1 mL 0.1% TFA. Peptides were eluted from the cartridge with 2 × 150 µL 50% acetonitrile in 0.1% FA. After addition of each solution, a 1 min centrifugation step at 100 × g at room temperature was performed, with the exception of elution where liquid was passed through the cartridge using a pipette. LC-MS grade reagents were used for all desalting steps. The eluted samples were dried in a vacuum centrifuge. Desalted samples were resuspended in 100 mM HEPES, pH 8 and peptide concentration was measured using the Pierce Quantitative Colorimetric Peptide Assay kit (Thermo Fisher Scientific). To perform TMT labeling, 50 µg of peptides in 50 µL of 100 mM HEPES, pH 8.0, were combined with 0.4 mg of TMT11plex reagent (Thermo Fisher Scientific) dissolved in 20 µL of acetonitrile. Samples from yeast strain biological replicates were labeled as follows: *dph2*Δ: 126, 127N, 127C, 128N; *dph3*Δ: 128C, 129N, 129C, 130N; WT: 130C, 131N, 131C. Reactions proceeded for 1 h at room temperature then were quenched with 4 µL 5% hydroxylamine for 15 min at room temperature. Equal amounts of peptide from each channel were pooled and dried in a vacuum centrifuge. The pooled sample was resuspended in LC-MS grade water and acidified to pH < 3 with 5% TFA and centrifuged at 10,000 × g for 10 min at room temperature. The acidified sample was desalted using a SOLA HRP SPE cartridge as described above.

The pooled TMT-labeled peptides were fractionated using high-pH reversed phase HPLC on an Agilent 1260 Infinity II HPLC system equipped with an XBridge BEH C18 VanGuard guard cartridge (5 µm, 3.9 × 5 mm, Waters cat. no. 186007771) and an XBridge Peptide BEH C18 analytical column (130 Å, 5 µm, 4.6 × 250 mm, Waters cat. no. 186003581). Mobile phase A was 10 mM ammonium formate (pH 10) and mobile phase B was 10 mM ammonium formate in 90% acetonitrile (pH 10). A gradient of 0% mobile phase B to 35% mobile phase B over 60 min, followed by a gradient of 35% mobile phase B to 50% mobile phase B over 15 minutes and a final 5 min wash of 100% mobile phase B. For the entire HPLC method, a flow rate of 0.6 mL/min was applied and 1-min fractions were collected. Fractions were concatenated by combining every 12 fractions to 12 final pooled fractions. The concatenated fractions were dried in a vacuum centrifuge for LC-MS/MS analysis.

### TAP affinity purification MS sample preparation

Yeast strains were grown in 350 mL YPD for 6 h to an OD600 of 1. Yeast were harvested by centrifugation at 4,000 × g at 10°C for 10 min. Harvested yeast were resuspended in IP lysis buffer (50 mM Tris-HCl pH 8.0, 150 mM NaCl, 1 mM EDTA, 0.25% NP-40 Surfact-Amps (Thermo Fisher Scientific), 10% glycerol, 1 mM PMSF, 1× cOmplete protease inhibitor cocktail (Roche)) at 0.18 OD600 / µL. Resuspended yeast (2 mL) were lysed using 1 mL of glass beads. Cells were vortexed at room temperature for 1 min followed by cooling for 1 min on ice. The vortexing-cooling cycle was completed five total times. Lysate was centrifuged at 10,000 × g at 4°C for 20 min. Clarified lysate (750 µL) was combined with 375 µL calmodulin binding buffer (10 mM Tris–HCl, pH 8.0, 150 mM NaCl, 1 mM Mg(OAc)2, 1 mM imidazole, 2 mM CaCl2, 0.1% NP-40, 1 mM DTT). An additional 3.8 µL of 1 M CaCl2 was added per sample. Calmodulin resin (60 µL, 75% slurry, Cytiva) was equilibrated in 5 column volumes of calmodulin binding buffer then added to each sample and the mixture was incubated overnight at 4°C on a nutator.

The resin was transferred to a spin column (Thermo Scientific cat. no. 69725) then washed with 3 × 1 mL calmodulin binding buffer and then with 5 × 1 mL 100 mM HEPES, pH 8 on a vacuum manifold. Resin-bound proteins were resuspended in 180 µL 100 mM HEPES, pH 8 and transferred to a 1.5 mL Eppendorf LoBind tube then reduced and alkylated with 5 mM TCEP and 10 mM chloroacetamide for 1 h at room temperature with rotation. Trypsin/Lys-C (2 µg per sample, Promega) was added directly to the resin, and digestion was performed overnight at room temperature with rotation. The digested peptides were desalted using SOLA HRP SPE cartridges prior to LC-MS/MS.

### TurboID sample preparation

Yeast strains used for TurboID experiments were grown for 5 h in 200 mL of SC-Leu supplemented with biotin at a final concentration of 50 µM. Cells were resuspended in urea lysis buffer (100 mM HEPES, pH 8, 8 M urea, 75 mM NaCl, 100 µM phenylmethylsulfonyl fluoride, Halt Protease Inhibitor Cocktail (Thermo Fisher Scientific), 1 mM EDTA) at 0.09 OD600 / µL. Resuspended cells (1 mL) were combined with 500 µL of glass beads and vortexed at room temperature for 1 min followed by cooling for 1 min on ice. Vortexing followed by cooling was completed five times. Lysate was clarified by centrifugation at 8,000 × g at 4°C for 20 min. The protein concentrations of clarified lysates were determined using the Pierce BCA Protein Assay Kit (Thermo Fisher Scientific). Lysates were diluted with 100 mM HEPES, pH 8 to a urea concentration of 1 M. For each sample, 600 µg of lysate protein was incubated with Pierce High Capacity NeutrAvidin Agarose (Thermo Fisher Scientific, 160 µL of 50% resin slurry) overnight at 4°C. The resin was washed sequentially on a vacuum manifold with 10 resin volumes of each of the following buffers: 100 mM HEPES, pH 8; 2 M urea; and 100 mM ammonium bicarbonate. After the final wash, the resin was resuspended in 100 mM HEPES, pH 8. Samples were reduced and alkylated with 5 mM TCEP and 10 mM chloroacetamide for 1 h at room temperature with rotation. Resin was pelleted via centrifugation at 500 × g for 2 min. The supernatant was removed and the resin was resuspended in 400 µL of 100 mM HEPES, pH 8. Resuspended samples were digested with 6 µg of trypsin/Lys-C (Promega) at room temperature with rotation. The digested peptides were desalted using SOLA HRP SPE cartridges and resuspended in 50 µL LC-MS grade water prior to LFQ LC-MS/MS and TMT labeling.

For TMT TurboID samples, TMT labeling and high pH fractionation was performed as described for knockout yeast TMT quantitative proteomics sample preparation, with the exception of the sample input amount and concatenation scheme. Peptide sample (19 µL, 10 µg) was combined with 80 µg TMT11plex dissolved in 5 µL acetonitrile and 8 µL 500 mM HEPES, pH 8. After fractionation, the TMT TurboID sample was concatenated by combining every 10 fractions down to 10 final pooled samples. Replicate samples were labeled as follows: Dph2-TurboID: 126, 127N, 127C, 128N; TurboID: 128C, 129N, 129C, 130N.

### TPP sample preparation

Yeast cultures (50 mL) were grown to mid-log phase in synthetic complete medium. Cells were resuspended at 0.125 OD600 / µL in cold PBS. 250 µL of resuspended yeast was combined with 375 µL of cold zymolyase lysis buffer (PBS with final concentrations 1 mM MgCl₂, 1× cOmplete protease inhibitor cocktail (Roche), 250 U/mL benzonase (Sigma-Aldrich), and 0.5 mg/mL Zymolyase 100T (Amsbio)) and incubated at 30°C for 30 min with mixing. Samples were subjected to five freeze-thaw cycles where samples were frozen in liquid nitrogen, heated at 25°C for 3 min in a Thermomixer (Eppendorf) then shaken at 25°C for 1 min, 2000 rpm. Lysates were clarified by centrifugation at 14,000 × g for 20 min at 4°C. 50 µL of clarified lysate was separated into 11 aliquots for temperature treatment. The aliquots were then incubated at each of the following temperatures for 3 min: 37°C, 40.5°C, 43°C, 46.2°C, 49.8°C, 52°C, 53.9°C, 55.5°C, 58.1°C, 61.2°C and 64.9°C. Samples were cooled and then centrifuged at 20,000 × g for 20 mins at 4°C. The soluble portion was carefully extracted. Protein concentrations of each biological replicate were estimated with the 37°C treated sample using a BCA assay. The same volume used to obtain 25 µg of protein for the 37°C treated sample was used for all temperature samples for a given biological replicate to add to new tubes for SP3 cleanup (36). Sera-Mag beads (25 µg, 1:1 ratio of hydrophobic:hydrophilic, Cytiva) were added to each sample. Protein was precipitated onto the magnetic beads by addition of 75% acetonitrile with mixing at 25°C for 30 mins, 1000 rpm (Eppendorf Thermomixer). Tubes were placed in a magnetic rack and liquid was discarded. Magnetic beads were washed with 3 × 30 µL of 80% ethanol then resuspended in 40 µL of digest solution (100 mM HEPES pH 8, 2.5 mM TCEP, 10 mM chloroacetamide, 1 µg trypsin/Lys-C (Promega)). Beads were sonicated in a water bath for 30 s. Digestion was carried out at 37°C overnight at 1000 rpm in a Thermomixer (Eppendorf). Peptides from each of the 11 temperatures were then labeled with 0.1 mg of TMT11plex reagent per channel as described for knockout yeast TMT quantitative proteomics sample preparation. TMT channels were assigned in order of ascending temperature as follows: 37°C, 126; 40.5°C, 127N; 43°C, 127C; 46.2°C, 128N; 49.8°C, 128C; 52°C, 129N; 53.9°C, 129C; 55.5°C, 130N; 58.1°C, 130C; 61.2°C, 131N; and 64.9°C, 131C. Labeled peptides were pooled, desalted using SOLA HRP SPE cartridges, and fractionated by high-pH reversed-phase HPLC as described for knockout yeast TMT quantitative proteomics sample preparation.

### TMT LC-MS/MS data acquisition

An UltiMate 3000 RSLCnano system (Thermo Fisher Scientific) coupled to an Exploris 480 orbitrap mass spectrometer (Thermo Fisher Scientific) was used for LC-MS/MS. Peptide sample (1 µg) was applied to an Acclaim PepMap C18 100 column (75 μm × 500 mm, 2 µm particle size, 100 Å pore size) for 15 min in 97% mobile phase A (0.1% FA) and 3% mobile phase B (0.1% FA, 80% acetonitrile) at 0.3 µL/min. Peptides were eluted using a 120 min linear gradient from 3% to 50% mobile phase B at 0.3 µL/min. The Exploris 480 was operated in positive ion mode with a spray voltage of 2 kV and an ion transfer tube temperature of 325°C. MS1 spectra were acquired over m/z 400-1400 at a resolution of 60,000 (at 200 m/z), with a normalized automatic gain control (AGC) target of 300% and a maximum injection time of 250 ms. MS2 spectra were acquired in data-dependent mode at a resolution of 30,000, with a normalized AGC target of 200% and a maximum injection time of 120 ms. The top 20 most intense precursor ions per MS1 scan with charge states of 2-5 and intensities above 5 × 10^3^ were selected for higher-energy collisional dissociation (HCD) using an isolation width of 0.7 m/z and a normalized collision energy of 36%. Dynamic exclusion was set to 30 s.

### LFQ LC-MS/MS data acquisition

Peptides were loaded and separated by LC using the same conditions as for TMT samples. A spray voltage of 2 kV was applied to the nanospray emitter. MS1 spectra were acquired over m/z 350-1,200 at a resolution of 60,000 (at m/z 200). The AGC target was set to 300%, and the maximum injection time was set to ‘Auto’. MS2 spectra were acquired in data-dependent mode at a resolution of 15,000, with AGC target set to ‘Standard’ and a maximum injection time of 22 ms. The top 20 most intense precursor ions per MS1 scan with charge states of 2-6 and intensities above 5 × 10^3^ were selected for higher-energy collisional dissociation (HCD) using an isolation width of 1.4 m/z and a normalized collision energy of 30%. Dynamic exclusion was set to 20 s.

### Knockout yeast TMT data processing and analysis

LC-MS/MS data were processed in Proteome Discoverer 2.4 (Thermo Fisher Scientific) using SEQUEST HT (37). Spectra were searched against the *Saccharomyces cerevisiae* S288C SwissProt FASTA database (downloaded from Uniprot on October 22, 2020) (38). Precursor and fragment mass tolerances were 10 ppm and 0.02 Da, respectively. Static modifications were TMT6plex (+229.163 Da at peptide N termini and lysine residues) and carbamidomethylation (+57.021 Da on cysteine). Dynamic modifications were protein N-terminal acetylation (+42.011 Da), initiator methionine loss (-131.040 Da), initiator methionine loss with acetylation (-89.030 Da), and methionine oxidation (+15.995 Da). A maximum of 2 missed cleavages was allowed. Percolator was used to assess peptide-spectrum match confidence (39). The target FDR thresholds for high- and medium-confidence identifications were 1% and 5%, respectively. TMT reporter ion quantification was performed in Proteome Discoverer 2.4 using unique and razor peptides, a maximum co-isolation threshold of 50%, and a minimum average reporter ion signal-to-noise ratio of 10. Quantification values were corrected for isotopic impurities based on the TMT lot number specification sheet. Reporter ion abundances were normalized across channels using the Total Peptide Amount setting. Protein abundance ratios were calculated from the sum of all unique and razor peptide quantification values. P-values were calculated using an ANOVA test based on individual proteins.

### TAP AP-MS data processing and analysis

LC-MS/MS data were processed in Proteome Discoverer 2.4 using SEQUEST HT (37). In addition to the *Saccharomyces cerevisiae* S288c SwissProt FASTA database, the sequence for bovine calmodulin was included in the search. Search settings were as described for the TMT data, except that the TMT6plex modification was omitted. Label-free quantification was performed using precursor ion intensities in the Precursor Ions Quantifier node preceded by Feature Mapper node retention time alignment. Missing values were imputed using low-abundance resampling. Abundances were analyzed without normalization. Replicates from Xks1-TAP and Gal83-TAP pulldowns were grouped and compared to Dph2-TAP. Protein abundance ratios were calculated directly from the summed abundances of all connected peptide groups. P-values were calculated based on an ANOVA test of individual proteins.

### LFQ TurboID data processing and analysis

LC-MS/MS data were processed in Proteome Discoverer 2.4 using SEQUEST HT (37). In addition to the *Saccharomyces cerevisiae* S288c SwissProt FASTA database, the sequence for TurboID-V5 was included in the search. Search settings were as described for TAP AP-MS data processing. Label-free quantification was performed using precursor ion intensities in the Precursor Ions Quantifier node preceded by Feature Mapper node retention time alignment. Data were normalized using the constitutively expressed endogenously biotinylated yeast proteins Acc1, Hfa1, Pyc1, Pyc2, and Arc1 to account for variations in sample loading. A sixth endogenously biotinylated, Dur1,2, was excluded from the reference set because its expression is sensitive to cellular stress and catabolite repression, which can lead to fluctuations in its abundance. Missing values were imputed using low-abundance resampling. Protein abundance ratios were calculated directly from the summed abundances of all connected peptide groups. P-values were calculated based on an ANOVA test of individual proteins.

### TMT TurboID data processing and analysis

LC-MS/MS data was searched similarly to the LFQ TurboID dataset with the addition of the static modification TMT6plex (+229.163 Da at peptide N termini and lysine residues). TMT reporter ion quantification was performed in Proteome Discoverer 2.4 using unique and razor peptides, a maximum co-isolation threshold of 50%, and a minimum average reporter ion signal-to-noise ratio of 10. Quantification values were corrected for isotopic impurities based on the TMT lot number specification sheet. TMT channels were normalized based on the endogenously biotinylated yeast proteins Acc1, Hfa1, Pyc1, Pyc2, and Arc1. No scaling or imputation was used during quantification. Protein abundance ratios were calculated from the sum of all unique and razor peptide quantification values. P-values were calculated based on an ANOVA test of individual proteins.

### TPP data processing and analysis

Initial protein identification and quantification were performed in Proteome Discoverer 2.4. The same search parameters were used as described above for TMT knockout quantitative proteomics, except that normalization was set to None. For each protein, the abundance at each temperature was divided by its abundance at the lowest temperature in the same replicate. The relative abundances were normalized using the tpptrNormalize() function in the TPP R package (40, 41). Proteins were used for normalization if they met the following criteria: relative abundance of 0.4-0.6 at 55.5°C, relative abundance of 0-0.35 at 61.2°C, and relative abundance of 0-0.25 at 64.9°C. Proteins quantified in at least six samples were further analyzed using NPARC (42, 43). Normalized relative abundance was fit as a function of temperature using the equation

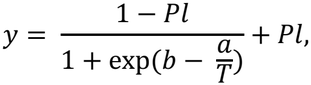

where y is the normalized relative protein abundance, T is temperature, Pl is the lower plateau, and a and b are shape parameters that control the slope and inflection point of the curve. For each protein, a single curve was fit jointly to the wt and *dph2*Δ data (null model), and separate curves were fit to the wt and *dph2*Δ data (alternative model). The models were compared using an *F*-test, with the *F*-statistic calculated in the NPARC package using the ‘empirical’ method for estimation of degrees of freedom. The melting temperature (Tm) was defined at the temperature at which the curve-fit relative abundance was equal to 0.5. Goodness of fit was calculated for each of the two strain-specific fits using the equation

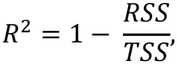

where *RSS* is the residual sum of squares and *TSS* is the total sum of squares. RSS values were obtained from the NPARC model output. For each strain, TSS values were calculated by summing the squared deviations of all nonmissing normalized relative abundances from their mean across temperatures and replicates. Proteins were kept for further analysis if the WT and *dph2*Δ fits each had R^2^ > 0.8 and a lower plateau below 0.3.

### Yeast spot assays

Yeast strains were grown to mid-log phase then four-fold serial dilutions were performed in sterilized water. An aliquot of each dilution (5 µL) was spotted onto appropriate agar media. After the droplets were absorbed into the agar, the plates were sealed with Parafilm and incubated at 30°C, except for brefeldin A and monensin assay plates, which were incubated at grown at the indicated temperature (30°C with the exception of brefeldin A and monensin assays, which were incubated at 25°C). Growth was assessed at days 3 through 6 after plating. Sordarin assays for knockout and TAP tagged strains were spotted onto SC + 5 µg/mL sordarin, whereas plasmid transformed TurboID and complementation strains were spotted onto SC-Leu + 2.5 µg/mL sordarin. For ergosterol pathway drug assays, the following concentrations in SC agar were used: 150 µg/mL activated lovastatin, 150 µM fluconazole, 2.5 µM fenpropimorph and 1 µM nystatin. The same ergosterol pathway drug concentrations were used in complementation assays in SC-Leu agar. Lovastatin was activated by resuspending lovastatin at 20 mg/mL in 96% ethanol, 4% water, 200 mM NaOH. The resuspended lovastatin was heated at 65°C for 40 mins with 500 rpm shaking (Eppendorf Thermomixer). Buffer (100 mM Tris-HCl, pH 8) was added at an equal volume to the lovastatin stock solution and further adjusted with HCl until the pH was 8. Additional protein trafficking pathway drug assays were performed on SC agar containing the following drug concentrations: 500 µg/mL brefeldin A and 25 µg/mL monensin. The control SC plate contained 4.6% ethanol, equivalent to the ethanol concentration in the brefeldin A plate. The canavanine assay was carried out on SC-Arg agar in the presence of 2 µg/mL canavanine. Strains were grown in SC liquid media prior to the canavanine assay. Calcofluor white sensitivity was assessed on YPD agar supplemented with 50 µg/mL calcofluor white.

### Western blotting

Yeast strains expressing TurboID were grown overnight in SC-Leu liquid medium then diluted to an OD600 of 0.1 in fresh SC-Leu medium with or without 50 µM biotin. The yeast were grown for 8 hr then harvested by centrifugation at 4,000 × g for 10 min at 10°C. Yeast were resuspended in water at a concentration of 1 OD600 per 50 µL. Resuspended yeast (400 µL) were combined with 400 µL of 200 mM NaOH. Yeast were then incubated at room temperature for 5 min. Cells were pelleted by centrifugation, resuspended in 160 µL SDS extraction buffer (60 mM Tris pH 6.8, 5% glycerol, 2% SDS, 1 mM DTT) and boiled for 3 min. The concentration of the extracted supernatant was measured using a BCA assay. Proteins (20 µg per lane) were separated by SDS-PAGE and then transferred to a nitrocellulose membrane via wet transfer. Membranes were blocked using Intercept Blocking Buffer (LiCor). V5-tagged proteins were detected using a mouse V5 tag monoclonal antibody (Thermo Fisher Scientific #R960-25) and and IRDye 680RD goat anti-mouse IgG (LiCor #926-68070) secondary antibody diluted at 1:20,000. Biotinylated proteins were detected using IRDye 800CW streptavidin (LiCor #926-32230) at a 1:5,000 antibody dilution. Western blots were imaged using an Amersham Typhoon biomolecular imager with automatic settings for the 650 nm and 750 nm detection channels.

### PCR verification of knockout strains

Genomic DNA was extracted from a saturated yeast culture as previously described (44). YPD broth (5 mL) was inoculated with a single yeast colony and grown overnight. Saturated culture (200 µL) was pelleted at 15,000 × g for 30 s at room temperature. The supernatant was removed and the cell pellet was resuspended in 100 µL of 200 mM LiAc, 1% SDS. The resuspended cells were heated at 70°C for 5 min. Ice-cold ethanol (300 µL) was added to each sample and the samples were vortexed for 1 min and centrifuged at 15,000 × g for 3 min at room temperature. The ethanol was decanted and the pellet was resuspended in 1 mL of 70% (v/v) ethanol followed by 1 min of vortexing. The samples were centrifuged at 15,000 × g for 3 min at room temperature. The liquid was decanted and the pellet was dried by vacuum centrifugation for 15 min. The pellet was resuspended in 100 µL water and insoluble material was removed by centrifugation at 15,000 × g for 15 s. Genomic DNA in the resulting supernatant (50 µg per reaction) was used as a template for amplification with Phusion DNA polymerase (New England Biolabs) according to the manufacturer’s instructions. PCR products were separated on a 1% agarose gel and the gel was stained with 3× GelGreen (Millipore Sigma) in water for 1-2 h until the ladder (1 kb Plus DNA Ladder, New England Biolabs) became clearly visible (**Supplementary Figure S1**).

### Yeast fluorescence microscopy

All brightfield and fluorescence images were acquired using a Nikon Eclipse Ti2 microscope equipped with an ORCA camera. Filipin and Can1-GFP images were acquired using a 100× oil-immersion objective, whereas FM4-64 images were acquired using a 40× objective.

For filipin staining (45), saturated overnight yeast cultures were used to inoculate SC medium to an OD600 of 0.15. Yeast were grown for approximately 4 h to an OD600 of 0.4-0.6. Aliquots of cells (450 µL) were mixed with 50 µL 37.5% formaldehyde (3.75% final concentration) and fixed by incubation for 10 min at room temperature with mixing. Cells were pelleted by centrifugation and the supernatant was discarded. The cell pellet was washed twice with 500 µL of sterile water, with centrifugation at 10,000 × g for 1 min at room temperature between each wash. Cells were resuspended in 50 µL of sterile water and incubated with 0.1 mg/mL filipin complex (Sigma-Aldrich) for 15 min at room temperature with mixing. Filipin labeling and subsequent steps were performed in the dark or with minimal direct light exposure. After staining, cells were pelleted by centrifugation and washed with 450 µL of sterile water. For preparation of concanavalin A-coated imaging plates, a 2 mg/mL solution of concanavalin A was centrifuged at 10,000 × g for 5 min at room temperature to remove insoluble material. Wells of a glass-bottom 96-well plate were incubated with 100 µL of the concanavalin A solution for 2 min at room temperature, followed by aspiration of the liquid. The washed cells were resuspended at an OD600 of 0.2 in sterile water, and 100 µL of the cell suspension were added to each well of the concanavalin A-coated plate. Cells were allowed to settle for at least 20 min prior to imaging.

For FM4-64 labeling (46), YPD medium was inoculated with a saturated overnight yeast culture to an OD600 of 0.2. Yeast were grown to an OD600 of 0.5-0.7 and harvested by centrifugation at 4,000 × g for 10 min at room temperature. Cells were resuspended in YPD at a density of 20 OD600 units/mL. Aliquots of cell suspension (200 µL) were incubated with FM4-64 at a final concentration of 30 µM for 10 min at 30°C with shaking at 300 rpm in a Thermomixer (Eppendorf). Cells were then pelleted by centrifugation at 700 × g for 3 min, resuspended at 20 OD600 units/mL in 200 μL fresh YPD, and incubated for an additional 30 min at 30°C with shaking at 300 rpm. FM4-64-labeled cells were diluted to an OD600 of 0.2 by adding 10 µL of cell suspension to 990 µL of SC low-fluorescence medium (MP Biomedicals). The cell suspension was then added to wells of concanavalin A-coated plates prepared as described above. Cells were allowed to settle for 7 min, then the liquid was aspirated and replaced with 100 µL of fresh low fluorescence medium.

For Can1-GFP imaging, yeast strains transformed with pRS415-CAN1pr-CAN1-GFP were grown overnight in SC-Leu or SC-Leu/-Arg medium. The saturated starter culture was used to inoculate SC-Leu or SC-Leu/-Arg dropout medium at an OD600 of 0.2. Cultures were grown for 22.5 h and then added to wells of a concanavalin A-coated plate prepared as described above at an OD600 of 0.3 and allowed to settle for 10 min. The medium was aspirated and 100 µL of fresh SC-Leu or -Leu/-Arg media was added to the plate prior to imaging.

## Results

### *DPH2* deletion and *DPH3* deletion lead to distinct changes in global protein abundance

Dph modification of EF2 involves four biosynthetic steps and requires at least seven proteins (**Fig. 1A**) (1). Some enzymes in the Dph pathway, including Dph2, have no established functions outside of diphthamide biosynthesis, whereas others, including Dph3, have additional cellular functions (22, 24). To compare the proteomic consequences of disrupting a pathway-specific Dph protein to those associated with loss of a more pleiotropic pathway component, we examined *DPH2* and *DPH3* deletion strains of *S. cerevisiae*. The impact of gene deletion on diphthamide modification of EF2 can be assessed using sordarin, an antifungal compound whose activity requires diphthamide-modified EF2 (**Fig. 1B**) (7). Deletion of any of the seven canonical Dph pathway genes therefore confers sordarin resistance (**Fig. 1C**). Consistent with disruption of diphthamide biosynthesis, both the *dph2Δ* and *dph3Δ* strains showed the expected resistance to sordarin (**Fig. 1D**).

To assess the proteomic impact of deletion of these genes, we used 11-plex tandem mass tag (TMT) quantitative proteomics, in which three biological replicates of wild-type yeast (BY4742), four biological replicates of *dph2Δ* yeast (BY4742 *dph2Δ*), and four biological replicates of *dph3Δ* yeast (BY4742 *dph3Δ*) were assessed in a single TMT experiment (**Fig. 1E**, **Supplementary Fig. S2-S7**, **Supplementary Table S6**). In *dph2Δ* cells, Dph2 was the protein most significantly decreased in abundance, consistent with its deletion (**Fig. 1F**). Dph1 was also significantly decreased in abundance. Because Dph1 and Dph2 physically interact and function as a heterodimer (47), decreased Dph1 abundance may be a consequence of reduced stability in the absence of its binding partner. Dph3 was not quantified because it was not detected in wild-type cells, potentially due to its small size and the limited number of tryptic peptides that it produces (**Fig. 1G**). Dph8 (also known as Ats1 and Kti13) was modestly increased in abundance (1.26-fold, p = 0.027) in *DPH3* deletion cells. Dph8 is known to form a heterodimer with Dph3 and was recently reported to be involved in the first step of diphthamide biosynthesis (48). Neither deletion of *DPH2* nor *DPH3* led to significant changes in abundance of Eft1, the yeast homolog of eEF2 that is the only known substrate of diphthamide modification.

Beyond proteins involved in the diphthamide biosynthetic pathway, deletion of *DPH2* produced relatively modest changes in global protein abundance, with 27 proteins decreased and 33 proteins increased based on our significance criteria (p ≤ 0.05, fold-change ≥ 2σ, **Fig. 1F**). In contrast, *DPH3* deletion resulted in broader proteome changes, with 47 proteins decreased and 117 proteins increased according to the same criteria (**Fig. 1G**). These results indicate that loss of Dph3 has a stronger impact on global protein abundance than loss of Dph2, consistent with its function in several different biological pathways.

To identify biological processes associated with these changes in protein abundance, we performed GO term enrichment analysis using the GO Term Finder from the *Saccharomyces* Genome Database (49, 50). Among proteins decreased in *dph2Δ* cells, polyphosphate metabolism (GO:0006797), acid phosphatase activity (GO:0003993), and the vacuolar transporter chaperone (VTC) complex (GO:0033254) GO terms were enriched (**Fig. 1F**, **Supplementary Fig. S8**). For the latter three GO terms, several of the proteins whose downregulation contributed to their enrichment are components of the phosphate metabolism (PHO) pathway (51), including the acid phosphatases Pho3, Pho5, Pho12, the phosphate transporter Pho84, and the VTC complex subunits Vtc3 and Vtc4, which function in vacuolar polyphosphate accumulation and synthesis (52). In *dph3Δ* cells, the related phosphorus metabolic process GO term (GO:0006793) was significantly enriched among downregulated proteins and encompasses several of the proteins that were also downregulated in *dph2Δ* cells, including Pho3, Pho5, Pho84, and Vtc3 (**Fig. 1G**, **Supplementary Fig. S8**). GO terms related to purine metabolism (GO:0072521) were also uniquely enriched among downregulated proteins in *dph3Δ* cells.

Together, these changes suggest that Dph proteins are connected to cellular phosphate homeostasis and vacuolar polyphosphate metabolism. The relationship between the protein abundance changes that we observed and the established role of the Dph pathway in modification of eEF2 is unclear. Because Dph2 has no known functions outside diphthamide biosynthesis, we chose to focus further studies on potential connections between Dph2 and other cellular processes.

### Proteomic interaction mapping links Dph2 and the ergosterol biosynthesis pathway

To gain additional insights into cellular processes associated with Dph2, we next sought to define the Dph2 interactome using two complementary interaction proteomics approaches, affinity enrichment-mass spectrometry (AE-MS) (53, 54) and TurboID proximity labeling (**Fig. 2**) (55). Previous large-scale yeast interactome studies used stringent two-step tandem affinity purification (TAP) workflows (56, 57), which may result in loss of weak or transient binding partners. We therefore applied AE-MS using a single-step affinity enrichment to preserve weaker binding partners while enabling identification of candidate interactors by comparing to control enrichments with unrelated baits. In parallel, we used TurboID proximity labeling, which covalently biotinylates proteins in the local environment of the Dph2 bait.

**Figure 2.**
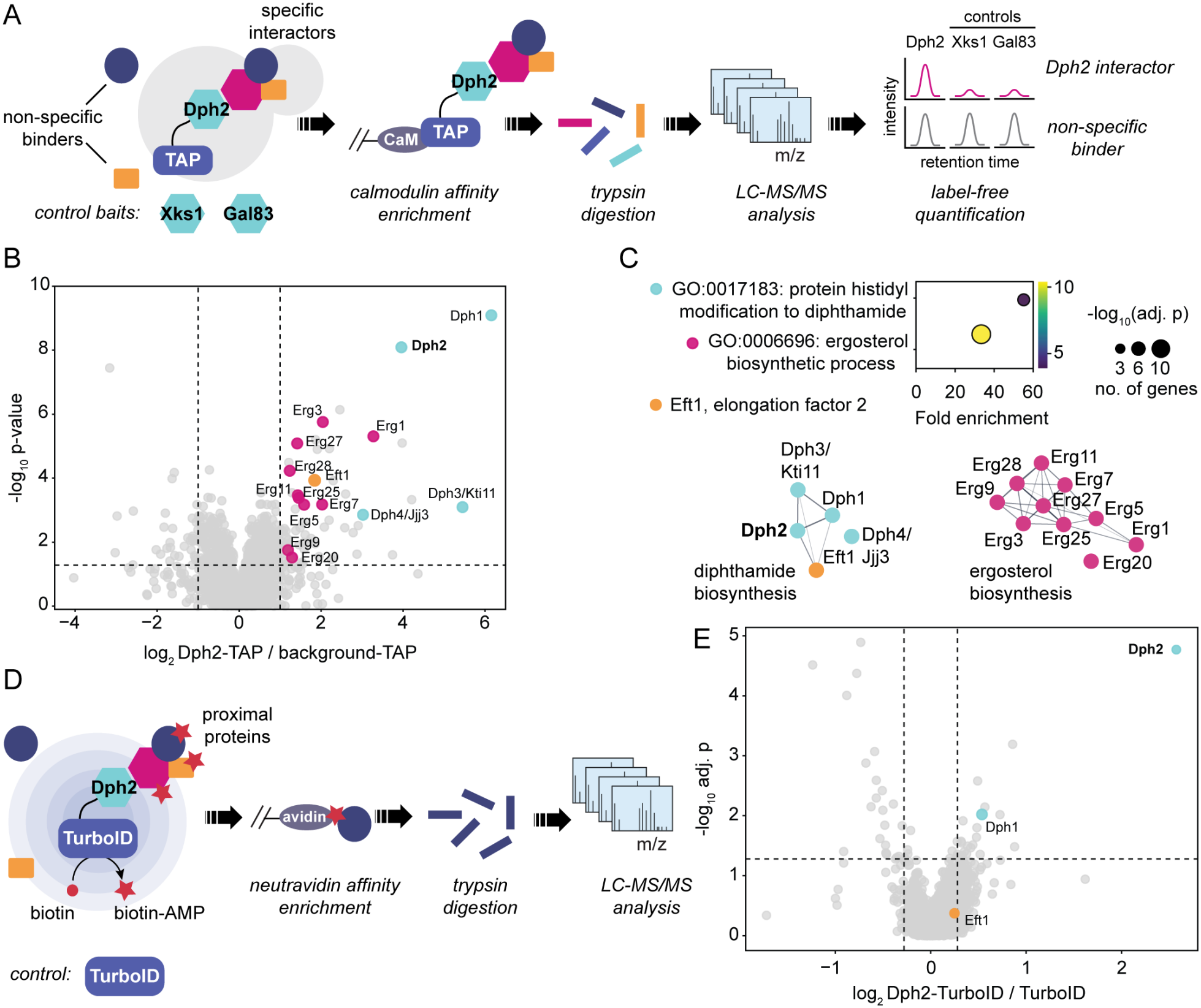
Proteomic interaction mapping links Dph2 and enzymes of the ergosterol biosynthesis pathway. (A) Affinity enrichment-mass spectrometry (AE-MS) workflow. Dph2 modified with a tandem affinity purification (TAP) tag was enriched based on binding of calmodulin-binding peptide to immobilized calmodulin (CaM). Enriched proteins were analyzed by LC-MS/MS and quantified using label-free quantification. (B) Volcano plot showing proteins specifically enriched in the Dph2-TAP pulldown compared to pulldown of the control proteins Xks1-TAP and Gal83-TAP. Vertical lines indicate a log_2_ fold-change of ≥1 and the horizontal line indicates -log_10_ p-value = 1.3, corresponding to p = 0.05. (C) GO term enrichment analysis of significantly enriched proteins from the Dph2-TAP pulldown sample (top) and STRING networks of significant proteins annotated with significantly enriched GO terms. (D) TurboID-MS workflow. Dph2 modified at its C terminus with TurboID was used to biotinylate proximal proteins, which were enriched on immobilized NeutrAvidin. Unfused TurboID was used as a control. (E) Volcano plot showing proteins specifically enriched in the Dph2-TurboID sample compared to an unfused TurboID control.

To perform AE-MS, we used a yeast strain (BY4741) carrying a gene encoding a C-terminally TAP tagged Dph2 at the endogenous *DPH2* locus. We confirmed that Dph2-TAP retained its catalytic function by comparing its sordarin sensitivity to wild-type yeast and *dph2Δ* yeast. In contrast to *dph2Δ* yeast, which were resistant to sordarin, Dph2-TAP yeast exhibited sordarin sensitivity similar to wild-type yeast, indicating that the TAP tag did not disrupt Dph2 function (**Supplementary Fig. S9**). As unrelated control baits, we selected proteins that, like Dph2, are primarily localized in the cytoplasm. These were Xks1, an enzyme involved in xylulose fermentation (58), and Gal83, the β subunit of the SNF1 kinase complex, which is involved in the response to glucose limitation (59). We enriched bait-interacting proteins on calmodulin beads, digested the isolated proteins with trypsin, and analyzed them by LC-MS/MS (**Fig. 2A**, **Supplementary Fig. S10-S14**).

To identify candidate Dph2 interactors in our dataset, we performed label-free quantification and compared proteins enriched in Dph2-TAP samples to those enriched in Xks1-TAP and Gal83-TAP samples (collectively denoted “other-TAP”). We identified 66 potential interactors with log2 (Dph2-TAP / other-TAP) ≥ 1 and p ≤ 0.05 (**Fig. 2B**). This group included Dph1, Dph3, and Dph4, which function together to catalyze the first step of Dph biosynthesis (1), as well as Eft1 (yeast eEF2), the only known substrate of Dph modification. Among this group, Dph1, Dph3, and Eft1 had been previously identified as physical interactors of Dph2, whereas Dph4 had not been detected in prior large-scale AP-MS studies (54, 56, 57). Outside proteins and substrates involved in Dph biosynthesis, one additional established Dph2 interactor, Kae1, was enriched by Dph2-TAP. Kae1 is a member of the EKC/KEOPS complex involved in t6A tRNA modification and telomere maintenance (60). These results gave us confidence that AE-MS could recover both established Dph2 interaction partners and other functionally associated proteins.

In addition to known Dph pathway components and interactors, the AE-MS dataset identified 61 candidate interactors linked to various other cellular processes, including ergosterol biosynthesis (Erg1, Erg11, Erg20, Erg25, Erg27, Erg28, Erg3, Erg5, Erg7, and Erg9); amino acid metabolism (Aat1, Adh1, Aro10, Aro7, Hom3, Met5); DNA replication, repair, and damage response (Mec1, Npl4, Slx1, Slx4, Ckb1, Plm2, Ctr9, Rad23, Rnr4); protein targeting and transport (Cog4, Bud23, Hes1, Ast1, Vps62, Ric1); transcription (Ctr9, Kae1, Mpe1, Rad23, Rxt2, Ckb1, Rxt3); RNA modification (Bud23, Kae1, Dph3, Nbp35); and organelle organization (Bem1, Rxt2, Uip4, Flc2, Pmi40). Among these, enzymes involved in ergosterol (Erg) biosynthesis were a particularly prominent group, with 10 Erg proteins represented. GO term enrichment analysis revealed a significant enrichment of the ergosterol biosynthetic process GO term (GO:0006696) as well as several related sterol biosynthesis terms (**Fig. 2C**, **Supplementary Fig. S15**). The abundance of Erg proteins was not significantly altered in *dph2Δ* cells, indicating that their enrichment is unlikely to reflect altered protein expression. However, we note that Erg9 and Erg25 increased in abundance in *dph3*Δ cells (log2 fold-change of 0.55 and 0.53, respectively). Because Erg enzymes are known to associate with one another (**Fig. 2C**) (61), our data cannot distinguish between direct interactions with Dph2 and indirect interactions through higher-order Erg enzyme complexes. Interestingly, many of the enriched Erg enzymes are annotated as ER membrane-localized proteins, whereas Dph2 is cytoplasmic (62). However, the ER membrane-localized Erg proteins are multipass, single-pass, or peripheral membrane proteins with large portions of their structures exposed to the cytosol (34), providing a potential interaction surface for cytosolic Dph2. In addition to Erg enzymes, Hes1, a protein homologous to human oxysterol binding protein that has been implicated in regulation of ergosterol biosynthesis (63), was also observed among the candidate interactors. Although physical associations between Dph2 and Erg proteins have not been previously reported, a large-scale genetic interaction screen identified a positive genetic interaction between *DPH2* and *ERG5* (64), supporting a functional relationship between diphthamide biosynthetic enzymes and ergosterol biology.

As a complementary approach to AE-MS, we also applied TurboID proximity labeling with Dph2 as bait (**Fig. 2D**). We expressed either Dph2-TurboID or unfused TurboID under the native *DPH2* promoter and validated that the expression levels of fused and unfused TurboID were similar by Western blotting and LC-MS/MS (**Supplementary Fig. S16-S17**). We also tested the sordarin sensitivity of *dph2Δ* yeast expressing Dph2-TurboID and found that the fusion construct restored sordarin sensitivity to wild-type levels (**Supplementary Fig. S18**). To perform Turbo-ID proximity labeling, we grew yeast expressing TurboID or Dph2-TurboID in the presence of 50 µM exogenous biotin for 5 h. We then enriched biotinylated proteins on NeutrAvidin resin and prepared them for LC-MS/MS analysis with TMT or label-free quantification.

To identify candidate interactors, we compared proteins enriched from Dph2-TurboID samples to those enriched in the unfused TurboID control. In TMT samples, we identified 20 candidate interactors with log_2_(Dph2-TurboID/TurboID) ≥ 2 standard deviations above the mean ratio and p ≤ 0.05 (**Fig. 2E**, **Supplementary Fig. S19-S23**, **Supplementary Table S7**). While Dph1 was among these candidates, this method failed to enrich other known interactors observed by AE-MS, including Dph3, Dph4, and Eft1. In LFQ experiments, we identified four candidate interactors with log_2_(Dph2-TurboID/TurboID) ≥ 1 and p ≤ 0.05 (**Supplementary Fig. S24-S28**). Notably, Dph1, Dph3, Dph4, and Eft1 were not among these proteins. Together, these results suggest that, under our experimental conditions, TurboID captured a more limited subset of Dph2-associated proteins than AE-MS. Although TurboID was engineered to improve proximity labeling activity in yeast relative to the original BioID enzyme (55), labeling efficiency is influenced by factors including expression level, fusion orientation, and lysine accessibility, and has recently been demonstrated to be contact-dependent (65, 66). Nevertheless, both the TMT and LFQ datasets showed positive, although nonsignificant, Dph2-TurboID/TurboID ratios for multiple proteins involved in diphthamide biosynthesis, including Dph5, Dph6, and Cbr1 (the NADH-dependent reductase for Dph3 (67)), as well as several ergosterol biosynthetic enzymes.

### Dph proteins influence cellular responses to drugs that target ergosterol biosynthesis

The enrichment of multiple ergosterol biosynthetic enzymes in the Dph2 AE-MS dataset, in combination with previous evidence of a genetic interaction between *DPH2* and *ERG5*, suggested a functional relationship between diphthamide biosynthetic enzymes and ergosterol biology. Ergosterol is the main sterol component of fungal membranes and is important for membrane integrity, fluidity, and permeability, with additional roles in lipid raft formation and regulation of membrane-bound enzymes and transporters (34). Ergosterol biosynthesis is targeted by multiple classes of antifungal compounds, enabling us to probe the functional connection between Dph enzymes and ergosterol biology by asking whether deletion of *DPH* genes alters sensitivity to these drugs.

The ergosterol biosynthetic pathway can be divided into three functional modules (**Fig. 3A**) (34). In the first module, two molecules of acetyl-CoA are converted to mevalonate. This module is conserved in eukaryotes and its rate-limiting enzymes, the 3-hydroxy-3-methylglutaryl-CoA reductases (Hmg1 and Hmg2) are inhibited by statins such as lovastatin. In the second module, mevalonate is converted to farnesyl pyrophosphate (PP). The third module, which occurs primarily in the ER membrane, converts two molecules of farnesyl-PP to ergosterol. Notably, nine of the ten candidate Dph2 interactors from the Erg biosynthetic pathway function in this late stage of ergosterol biosynthesis. Multiple steps in the third module are targeted by antifungal drugs.

**Figure 3.**
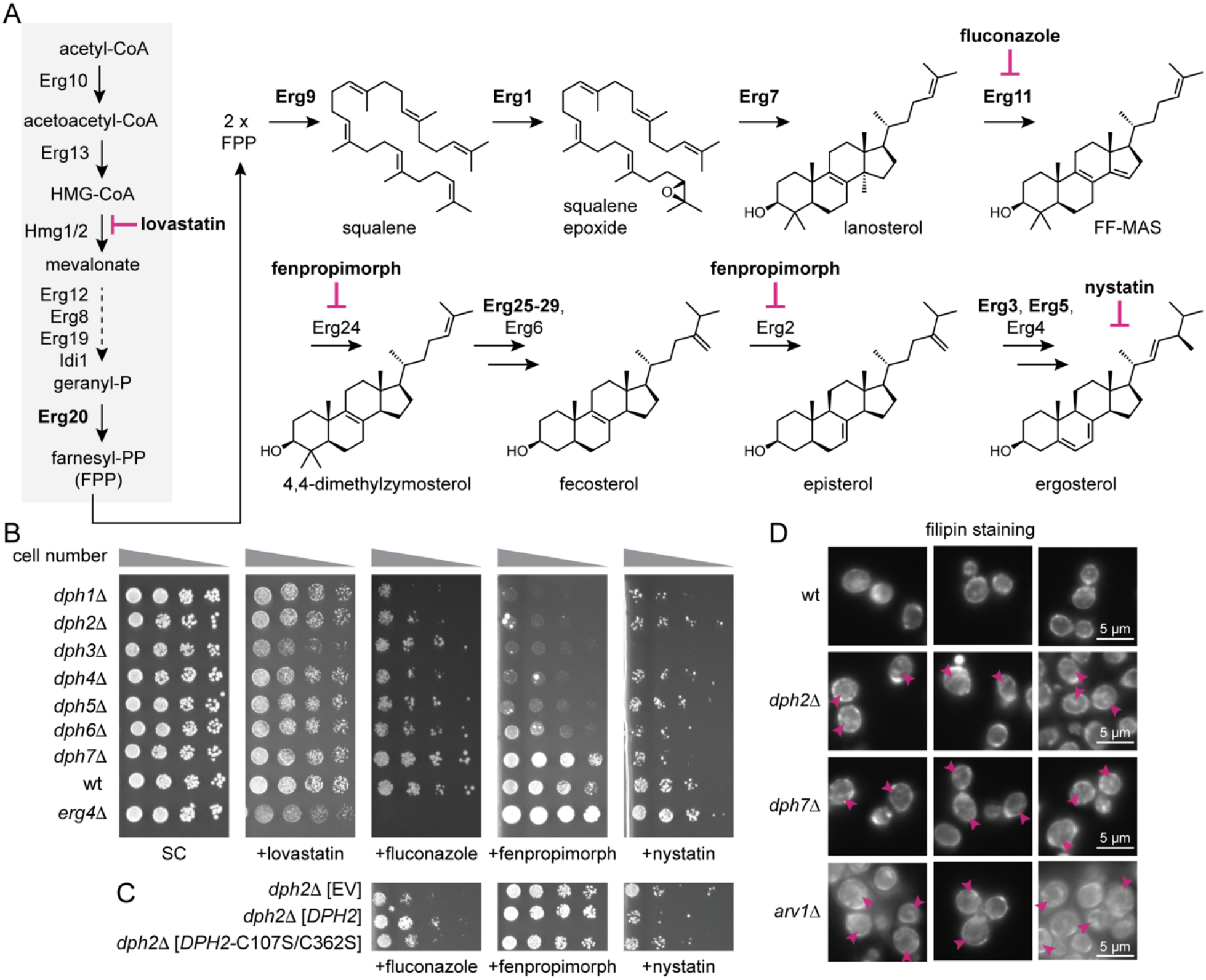
Deletion of *DPH* genes alters sensitivity to ergosterol-targeting drugs and affects the subcellular distribution of ergosterol. (A) The ergosterol biosynthesis pathway in *S. cerevisiae*. The first and second modules are shared in grey; the third module converts two molecules of farnesyl-PP (FPP) to ergosterol. Enzymes that were significantly enriched in the AE-MS dataset are bolded. Steps targeted by inhibitors are indicated with magenta inhibitory arrows. (B) Serial dilution spot assays to measure the sensitivity of *DPH* deletion strains to lovastatin, fluconazole, fenpropimorph, and nystatin. (C) Plasmid complementation of increased sensitivity to drugs that target the ergosterol pathways. An empty plasmid (EV) fails to complement; a plasmid carrying wild-type *DPH2* complements; and a plasmid carrying a mutant allele of *DPH2* encoding Dph2-C107S/C362S fails to complement. (D) Filipin staining of ergosterol in wild-type (wt), *dph2Δ* yeast, *dph7Δ* yeast, and *arv1Δ* yeast. Ring- and strand-like structures are indicated with magenta arrows.

Allylamines such as terbinafine inhibit Erg1, while azoles such as fluconazole inhibit Erg11 and morpholines such as fenpropimorph inhibit both Erg2 and Erg24. Following biosynthesis, ergosterol is primarily transported to the plasma membrane, where it is the target of polyene antifungals including nystatin and amphotericin B.

To probe the functional role of the *DPH* genes in ergosterol biology, we tested the sensitivity of *DPH* deletion strains to a panel of four antifungal compounds targeting different steps of ergosterol biosynthesis and ergosterol-dependent membrane function (**Fig. 3B**, **Supplementary Fig. S29**). As a positive control for altered ergosterol biosynthesis, we also tested an *erg4Δ* strain as *ERG4* is one of the few non-essential genes in the pathway and its deletion is known to alter sensitivity to these compounds (68). Drug sensitivity was assessed using serial dilution spot assays on synthetic complete (SC) agar plates in the presence or absence of each drug. In the absence of drug, all strains exhibited growth comparable to wild-type yeast, except for *dph3Δ*, which has a known slow-growth phenotype (69). Consistent with its defect in ergosterol biosynthesis, *erg4Δ* exhibited increased sensitivity to lovastatin and fluconazole and increased resistance to fenpropimorph and nystatin relative to wild-type cells. The *dph1Δ*-*dph6Δ* strains displayed increased sensitivity to fenpropimorph, fluconazole, and nystatin, suggesting that these genes broadly influence ergosterol biology rather than affecting a single step in the pathway. In contrast, *dph7Δ* exhibited a distinct phenotypic pattern characterized by resistance to fenpropimorph, wild-type-like sensitivity to fluconazole, and increased sensitivity to nystatin.

To determine whether these phenotypes were attributable to loss of *DPH* genes and to begin probing the underlying mechanism, we next performed plasmid complementation experiments (**Fig. 3C**, **Supplementary Fig. S30**). We first examined whether plasmid expression of wild-type *DPH1*, *DPH2*, *DPH6* under their native promoters in the corresponding deletion strains restored wild-type-like sensitivity to drugs targeting the ergosterol pathway. Expression of each wild-type gene restored wild-type ergosterol drug phenotypes across all drugs tested (**Supplementary Fig. S30**), indicating that altered drug sensitivity is attributable to loss of the corresponding *DPH* genes.

To assess whether Dph enzyme activity is required to restore wild-type-like sensitivity to ergosterol drugs, we next generated variants of Dph1, Dph2, and Dph6 predicted to be catalytically impaired. For Dph1 and Dph2, we introduced substitutions in conserved Cys residues that are required for iron-sulfur cluster coordination (70). For Dph6, we used the E220A variant, which has been reported previously to be catalytically impaired (16). To determine whether these mutants are defective in diphthamide biosynthesis, we examined their ability to confer resistance to sordarin (**Supplementary Fig. S30**). Each catalytically impaired variant had sordarin resistance comparable to the corresponding deletion strain, consistent with loss of diphthamide biosynthesis activity. We then tested the ability of these mutants to complement the ergosterol drug phenotypes that we observed (**Fig. 3C**, **Supplementary Fig. S30**). For all three genes, we found that the mutant *DPH* alleles failed to complement and produced ergosterol drug sensitivity similar to the deletion strains. Together, these results suggest that Dph enzymatic activity is required to maintain wild-type-like sensitivity to drugs that target ergosterol biosynthesis. However, although the substitutions we introduced were selected to disrupt catalytic activity, we note that we cannot exclude additional effects on protein structure, stability, or interactions that may contribute to loss of function.

### Dph proteins regulate the subcellular distribution of ergosterol

The broad sensitivity of *dph1Δ*-*dph7Δ* strains to drugs that target both ergosterol biosynthesis and ergosterol localization at the plasma membrane is in contrast to the phenotypic profiles reported for strains with deletions of ergosterol biosynthetic genes. Deletion of genes involved in ergosterol biosynthesis can confer resistance to polyenes such as nystatin and to drugs that target other stages in the biosynthetic pathway (68). This difference raised the possibility that Dph proteins may influence the cellular distribution of ergosterol. To investigate this possibility, we examined the subcellular distribution of ergosterol in wild-type, *dph2Δ*, and *dph7Δ* strains by staining with filipin, a fluorescent polyene that binds free, unesterified ergosterol (**Fig. 3D**) (71). As a positive control for altered ergosterol organization, we also examined the *arv1Δ* strain, which has well-characterized defects in ergosterol distribution and exhibits an ergosterol pathway drug sensitivity profile similar to that of *DPH* deletion strains (72).

In wild-type cells, filipin staining was observed primarily at the plasma membrane (**Fig. 3D**). Consistent with previous reports, *arv1Δ* cells exhibited increased intracellular filipin staining, including perinuclear rings and strand-like structures (72). Compared with wild-type cells, both *dph2Δ* and *dph7Δ* strains displayed an increased fraction of cells containing intracellular ring and strand-like structures resembling those observed in *arv1Δ* cells. Although these phenotypes were less pronounced than those of *arv1Δ*, they are consistent with altered subcellular distribution of ergosterol in the *DPH* deletion strains. Together, these observations support the hypothesis that Dph proteins contribute to maintaining the subcellular organization of ergosterol.

### *DPH* gene deletion alters membrane-associated cellular processes

The altered filipin staining observed in *dph2Δ* and *dph7Δ* strains suggested that loss of Dph protein function perturbs the subcellular organization of ergosterol. Because ergosterol contributes to membrane permeability, intracellular trafficking, and the localization and function of plasma membrane proteins, we next examined how Dph2 loss affects membrane-associated cellular processes (**Fig. 4A**). We first tested whether deletion of *DPH2* produced broad defects in membrane permeability. Disruption of ergosterol composition at the plasma membrane can increase membrane permeability and sensitize yeast to brefeldin A, a drug that targets Golgi-associated trafficking and that is not normally permeable to yeast cells (73). Because the sterol composition of their membranes is altered, *ERG* gene deletion strains are permeable to brefeldin A and therefore sensitive to this drug. To test whether the *dph2Δ* strain had a similar phenotype, we tested its sensitivity to brefeldin A using a serial dilution spot assay (**Fig. 4B**, **Supplementary Fig. S31**). No substantial difference in sensitivity was observed between the wild-type and *dph2Δ* strains, while an *erg4Δ* strain that we tested as a positive control was sensitive to brefeldin A. This result suggested that loss of Dph2 does not produce the severe increase in permeability that is observed in sterol biosynthesis mutants.

**Figure 4.**
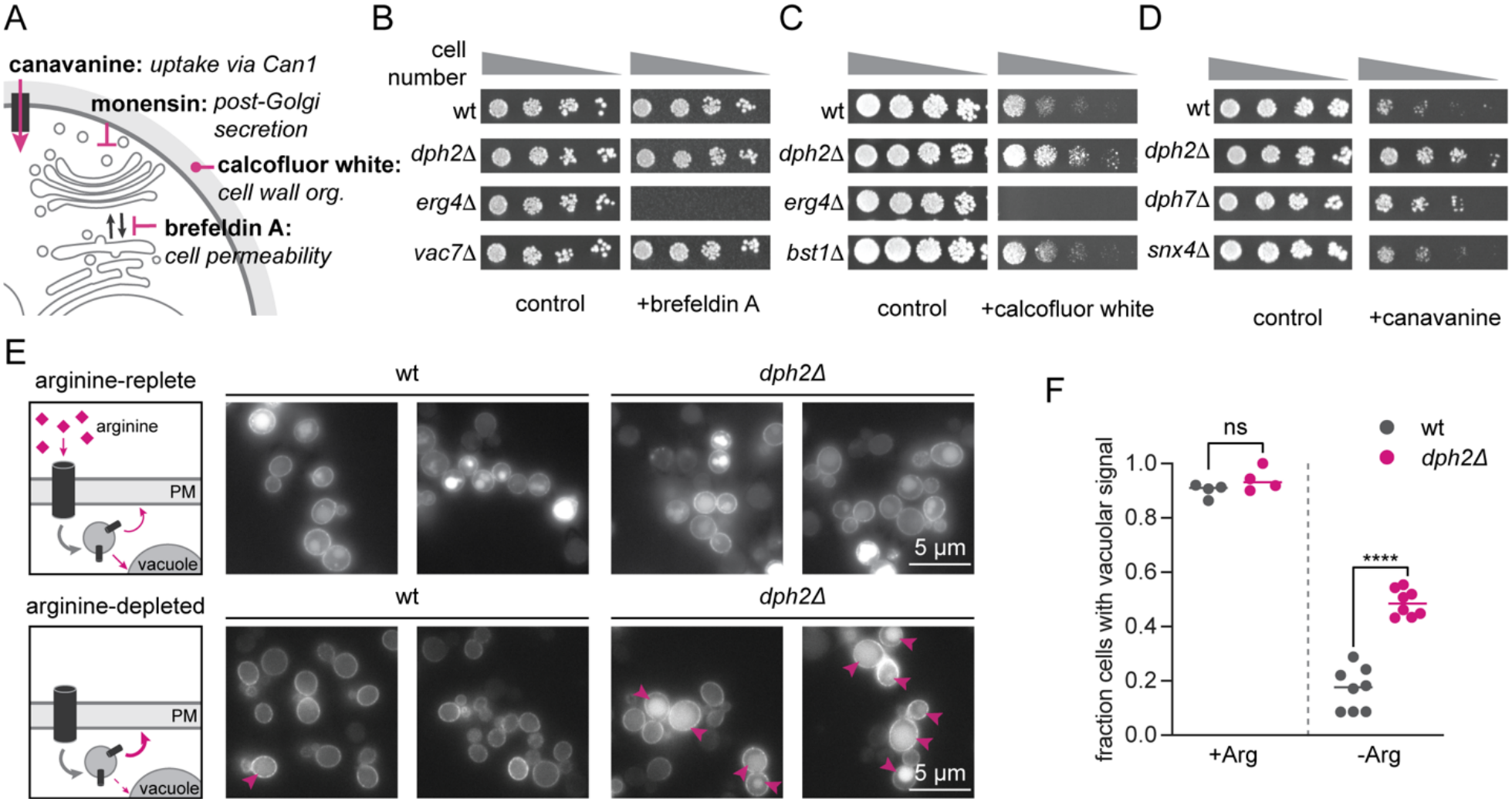
Dph2 influences canavanine resistance and Can1 subcellular localization. (A) Drugs selected to assess the impact of *DPH2* deletion on membrane-associated cellular processes. (B-D) Serial dilution spot assays testing the resistance of the *dph2Δ* strain and control strains to (B) brefeldin A, (C) monensin, and (D) canavanine. (E) Fluorescence microscopy of Can1-GFP under arginine-replete (top) and arginine-depleted (bottom) conditions in wild-type (left) and *dph2Δ* (right) yeast. (F) Fraction of cells with vacuolar Can1-GFP signal under arginine-replete (+Arg) or arginine-depleted (-Arg) conditions. Each point represents the fraction of cells exhibiting vacuolar fluorescence in a single field of view containing 27–67 cells. Data were obtained from two biological replicates for −Arg and one biological replicate for +Arg. Statistical significance was assessed using an unpaired t-test (****, p ≤ 0.0001).

Because ergosterol is needed for endocytosis and vacuolar protein sorting, we next tested the sensitivity of *dph2Δ* cells to monensin, a drug that inhibits receptor-mediated endocytosis and vacuolar protein sorting (**Supplementary Fig. 31**) (73). In agreement with previous results, we found that the *tlg2Δ* strain, which is deficient in late Golgi vesicle transport, was sensitive to monensin. In contrast, the *dph2Δ* strain had wild-type-like sensitivity to monensin, suggesting that deletion of *DPH2* does not significantly impair late secretory pathway trafficking or vacuolar protein sorting mechanisms. Consistent with these results, analysis of vacuolar morphology following staining with the styryl dye FM4-64 (46) revealed no obvious defects in vacuole organization in the *dph2Δ* strain (**Supplementary Fig. S32**).

Because the sterol composition of the plasma membrane can influence the localization and activity of enzymes involved in cell wall biosynthesis, we next tested the sensitivity of *dph2*Δ cells to calcofluor white, a fluorescent dye that binds chitin and disrupts cell wall assembly (**Fig. 4C**) (74). As controls, we tested two strains with previously reported calcofluor white phenotypes, *bst1*Δ, which is defective in ER-to-Golgi transport of GPI-anchored proteins including those involved in cell wall assembly (75); and *erg4*Δ, in which changes in plasma membrane sterol composition trigger compensatory chitin deposition (76). Consistent with previous reports, *bst1*Δ was hyperresistant to calcofluor white, while *erg4*Δ was hypersensitive. We found that, similar to *bst1*Δ, *dph2*Δ was hyperresistant to calcofluor white. To assess whether this phenotype is specific to *DPH2* deletion, we also tested the calcofluor white sensitivity of other *DPH* gene deletion strains (**Supplementary Fig. S33**). We found that except for *dph3*Δ, all of the *DPH* gene deletion strains were hyperresistant to calcofluor white. These results suggest that loss of the Dph biosynthetic enzymes impacts cell wall biosynthesis, organization, or regulation.

The plasma membrane of yeast is organized into distinct membrane domains including the membrane compartment of Can1 (MCC), an ergosterol-rich domain where several nutrient transporters are localized (77, 78). Ergosterol is required for organization of the MCC as well as targeting of these transporters and their stability at the plasma membrane (79, 80). The arginine permease Can1 is a component of the MCC that mediates uptake of canavanine, a toxic arginine analog (81). Canavanine sensitivity requires functional Can1 at the plasma membrane, and defects in Can1 function, targeting, or recycling can confer resistance (24). To test whether the observed altered ergosterol distribution in the *dph2Δ* strain affects Can1 function, we examined whether *DPH* gene deletion affected sensitivity to canavanine (**Fig. 4D**, **Supplementary Fig. S34**). We found that deletion of *DPH1*, *DPH2*, *DPH4*, *DPH5*, *DPH6*, or *DPH7* resulted in increased resistance to canavanine, while the *dph3Δ* strain had wild-type-like sensitivity. This result is consistent with altered Can1 function or localization in the *DPH* deletion strains, but does not distinguish among changes in Can1 activity, cell-surface targeting, recycling, or vacuolar degradation. Canavanine resistance has previously been reported in *dph7Δ* cells (24) and was attributed to the role of Dph7 in the retromer pathway, which mediates recycling of proteins from endosomes to the *trans*-Golgi network. Although the same study reported wild-type-like canavanine sensitivity in *dph2Δ* cells, we observed resistance in six of the seven *DPH* deletion strains. The mechanisms underlying canavanine resistance may differ among these strains, but our results indicate that this phenotype is not unique to loss of Dph7 and can also arise from loss of other Dph proteins.

To further investigate the canavanine resistance phenotype of *dph2*Δ yeast, we examined the localization of Can1, which is dynamically regulated by extracellular arginine availability (**Fig. 4E**) (82). In arginine-containing medium, Can1 is observed at both the plasma membrane and the vacuole, whereas arginine limitation favors Can1 localization at the plasma membrane. To examine the effect of Dph2 loss on Can1 localization, we transformed wild-type and *dph2*Δ yeast with a plasmid expressing Can1-GFP under the native *CAN1* promoter and cultured the cells in leucine dropout medium (SC-Leu) for plasmid maintenance under arginine-replete (∼100 µM arginine) or arginine-free conditions (SC-Leu-Arg) for 22.5 h before imaging. In arginine-replete medium, both strains exhibited plasma membrane and vacuolar Can1-GFP fluorescence, consistent with previously reported Can1 localization under these conditions in wild-type yeast (**Fig. 4E**, top). Following growth under arginine-free conditions, the fraction of cells with detectable vacuolar Can1-GFP fluorescence decreased in both strains, consistent with the expected increase in plasma membrane localization under arginine-limited conditions (**Fig. 4E**, bottom). However, a significantly higher fraction of *dph2*Δ cells exhibited vacuolar fluorescence compared with wild-type cells. These results suggest that loss of Dph2 alters Can1 localization or turnover under arginine-limited conditions, potentially contributing to the observed canavanine resistance of the *dph2*Δ strain. However, this experiment does not distinguish among changes in Can1 trafficking to the plasma membrane, endocytosis, recycling, or vacuolar degradation. These findings raise the possibility that loss of Dph2 influences the cellular distribution of proteins associated with the ergosterol-rich MCC.

### Thermal proteome profiling links Dph2 to membrane-associated biological processes

The observation of altered subcellular distribution of Can1-GFP in *dph2Δ* cells motivated us to more broadly examine whether other proteins associated with ergosterol-rich environments might experience changes in localization, function, or stability upon Dph2 loss. To investigate this possibility, we used thermal proteome profiling (TPP), which enables proteome-wide measurement of protein thermal stability (**Fig. 5**) (83). Protein thermal stability is influenced by interactions with proteins, nucleic acids, lipids, metabolites, and other ligands (56, 84, 85), and can also reflect post-translational modification state (31, 32). TPP can therefore provide information about functional changes in proteins that may not be captured by changes in protein abundance alone. We hypothesized that loss of Dph2 could alter the thermal stability of proteins whose interaction landscapes or cellular environments are changed in *dph2Δ* cells. To test this hypothesis, we performed TPP on wild-type and *dph2Δ* yeast by lysing them under native conditions, dividing the lysate into 11 aliquots, and subjecting each aliquot to a different temperature between 37°C and 65°C (**Fig. 5A**). Following this treatment, soluble protein was isolated and trypsin digested and the resultant peptides were labeled with TMT11plex reagents to isotopically encode each temperature. Samples were then combined for LC-MS/MS quantification of soluble protein abundance across the temperature range, enabling analysis of their thermal stability.

**Figure 5.**
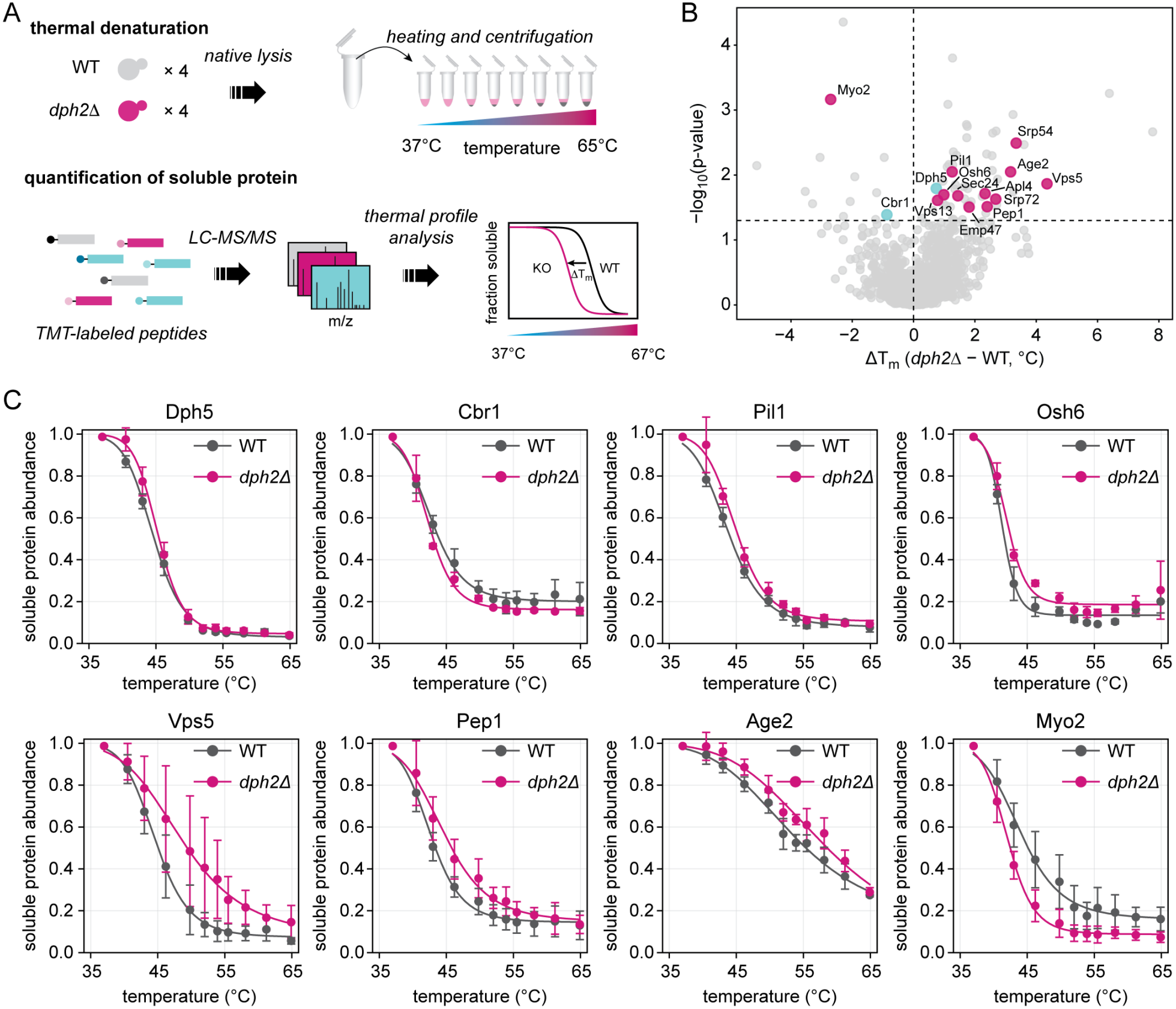
Loss of Dph2 alters the thermal behavior of proteins involved in membrane organization, lipid transfer and homeostasis, and protein trafficking. (A) Workflow for thermal proteome profiling. (B) Volcano plot showing shifts in melting temperature (Tm) between *dph2Δ* and wild-type yeast versus -log_10_ p-value. Melting temperatures and p-values were derived from NPARC analysis. (C) Representative melting curves for proteins with altered thermal behavior in *dph2Δ* yeast compared to wild-type yeast.

To analyze the results, we used nonparametric analysis of response curves (NPARC) (42) to identify candidate proteins with altered melting curves in *dph2Δ* cells compared to wild-type cells. In NPARC, a null model in which wild-type and *dph2Δ* relative abundance data for each protein are fit with a common melting curve is statistically compared to an alternative model in which separate curves are used to fit data from wild-type and *dph2Δ* lysates. Proteins with different thermal behavior between wild-type and *dph2Δ* cells show a significantly improved fit under the alternative model, allowing differences across the temperature range to be detected. After NPARC processing, proteins were filtered for well-defined melting behavior by requiring R^2^ > 0.8 and lower plateau < 0.3 for both the wild-type and *dph2Δ* conditions. After applying this analysis and filtering, we measured high-confidence melting curves for 1,197 proteins in both wild-type and *dph2Δ* cells (**Fig. 5B**, **Supplementary Fig. S35-S36**, **Supplementary Tables S8-S11**).

Among the proteins with high-quality melting curves, 75 had a nominal p-value ≤ 0.05 for the NPARC comparison, suggesting that they exhibit altered thermal behavior in the absence of Dph2 (**Fig. 5B**). These proteins include Dph5, the diphthine methyl ester synthase involved in Dph biosynthesis (14), and Cbr1, the NADH-dependent reductase for Dph3 (67), indicating that TPP can report on proteins with known functional relationships to Dph2. Based on their annotations in the *Saccharomyces* Genome Database (SGD), the remaining candidate proteins are associated with diverse biological processes including chromatin organization, tRNA processing, transcriptional regulation, and translational regulation. Many of the candidate proteins play roles in membrane organization, lipid transfer and homeostasis, and protein trafficking. These include the MCC-localized eisosome component Pil1, the lipid transfer proteins Osh6 and Vps13, and several proteins involved in Golgi vesicle transport (Age2, Apl4, Emp47, Sec24, Vps13), endocytosis (Myo2, Osh6, and Pil1), and protein targeting (Pep1, Srp54, Srp72, and Vps13) (**Fig. 5C**). Proteins associated with the retromer pathway (Vps5 and Pep1) also exhibited altered thermal profiles. Although Dph2 does not have a known role in this pathway, Dph7 has an established moonlighting function in retromer-mediated trafficking (24), connecting these candidates to a previously described Dph protein function.

The alterations in thermal behavior that we observed could arise through several mechanisms. Proteins with altered melting curves could be direct Dph2 interactors that were not detected by other methods; interactors of the Dph modification; proteins whose thermal stability is affected by changes in ergosterol organization; or proteins that respond to other changes induced by Dph2 loss. Several of the proteins with altered thermal stability have functions related to ergosterol and membrane biology. For example, Pil1 is required for assembly of the ergosterol-rich MCC/eisosome microdomain, Osh6 and Vps13 function in lipid transfer, and several proteins are involved in vesicle transport, a process that is dependent on membrane lipid organization. While TPP provides an independent line of evidence that loss of Dph2 affects membrane-associated biological processes, it does not allow us to directly distinguish between possible mechanisms underlying changes in protein thermal stability.

## Discussion

In this work, we used multiple complementary proteomics approaches to investigate the cellular functions of Dph2, leading us to find a previously unrecognized connection between the diphthamide biosynthetic proteins and proteins involved in ergosterol biosynthesis and other membrane-associated processes. Global quantitative proteomics revealed that *DPH2* deletion led to a decrease in abundance of components of the vacuolar transporter chaperone (VTC) complex, a vacuolar membrane complex involved in polyphosphate synthesis and translocation, as well as other proteins involved in phosphate homeostasis. Affinity enrichment-mass spectrometry identified physical associations between Dph2 and ten enzymes involved in ergosterol biosynthesis, while thermal proteome profiling identified that several proteins involved in lipid transfer, membrane organization, and protein trafficking had altered thermal behavior upon Dph2 loss. Our findings are consistent with observations from previous large-scale studies that revealed a genetic interaction between *DPH2* and *ERG5* (64) and co-fitness relationships between *DPH2* and genes involved in sterol transport (86). By providing additional molecular context for these observations, our proteomics datasets helped us to formulate and test hypotheses about the physiological roles of Dph2. Our proteomics-guided functional experiments revealed previously unappreciated effects of Dph2 loss on intracellular sterol distribution and membrane protein localization. Together, our results highlight how an enzyme-centric approach to proteomics can expand the study of post-translational modification enzymes beyond substrate characterization to investigate their broader cellular roles.

Changes in the intracellular distribution of ergosterol associated with Dph2 loss may provide a common molecular basis for several of our phenotypic and proteomic observations in the *dph2*Δ strain. Although Dph2 physically associates with a number of ergosterol biosynthetic enzymes, the sensitivity profiles of *DPH* gene deletion strains to drugs targeting ergosterol biosynthesis and function were distinct from that of the ergosterol biosynthesis mutant *erg4*Δ (68). Instead, the ergosterol drug sensitivity profiles of *DPH* deletion strains more closely resembled those of mutants defective in intracellular sterol distribution, such as *arv1*Δ (72), and the *dph2*Δ strain showed patterns of filipin staining similar to those reported for *arv1*Δ. The observed altered thermal behavior of the lipid transfer proteins Osh6 (45) and Vps13 (87) upon Dph2 loss also suggests a connection between Dph2 and intracellular sterol homeostasis. Ergosterol plays an important role in the lateral organization of both the plasma membrane and the vacuolar membrane into heterogeneous microdomains (34). At the plasma membrane, the ergosterol-rich membrane compartment of Can1 (MCC) has been implicated in the regulation of nutrient transporter localization and turnover, and defects in ergosterol biosynthesis have previously been shown to result in the mislocalization of MCC-associated transporters to the vacuole (80). The altered thermal behavior of the eisosome protein Pil1 (88) in the absence of Dph2 raises the possibility that MCC organization is affected in the *dph2*Δ strain. Changes in ergosterol distribution and MCC organization could therefore contribute to the altered partitioning of Can1-GFP between the plasma membrane and vacuole upon arginine starvation in the *dph2*Δ strain. Changes in plasma membrane ergosterol composition could also affect the localization or activity of proteins involved in cell wall biosynthesis, potentially contributing to the increased resistance of *DPH* deletion strains to calcofluor white. Similarly, changes in ergosterol distribution and vacuolar membrane organization could influence the abundance or turnover of the VTC complex, potentially connecting the effects of Dph2 loss on ergosterol organization to polyphosphate metabolism.

An alternative hypothesis is that, rather than arising as downstream consequences of altered intracellular ergosterol organization, the membrane- and cell surface-associated phenotypes of the *DPH2* deletion strain share a common molecular basis with changes in ergosterol distribution. Previous studies have implicated Dph7 in retromer-mediated trafficking (24) and Dph4 (Jjj3) in ER targeting of GPI-anchored proteins (23), many of which are involved in cell wall assembly. The guided entry of tail-anchored proteins (GET) pathway (89), which is also implicated in ER targeting of GPI-anchored proteins, also mediates ER targeting of the ergosterol biosynthetic enzyme Erg1 (90). Although a role for Dph2 in membrane protein targeting and trafficking has not been established, these observations raise the possibility that altered membrane protein targeting or trafficking could be the basis for several of the phenotypes that result from loss of Dph2.

A key question raised by our results is how the biochemical activities of the Dph enzymes contribute to intracellular ergosterol organization and other membrane-associated processes. The inability of catalytically impaired variants of Dph1, Dph2, and Dph6 to restore wild-type-like sensitivity to ergosterol-targeting drugs suggests that the enzymatic activities of these proteins are important for their roles in ergosterol homeostasis. One possibility is that the phenotypes we observed arise indirectly from changes in translation associated with loss of the diphthamide modification on eEF2. Loss of diphthamide has been shown to increase ribosomal frameshifting and dropoff (4), which could affect the expression of proteins involved in ergosterol biosynthesis or delivery of ergosterol to specific membranes. Changes in translational activity could also affect sterol organization, as inhibition of translation with cycloheximide has been shown to induce microdomain formation in the yeast vacuolar membrane (91). However, the physical association between Dph2 and multiple ergosterol biosynthetic enzymes raises the possibility that Dph2 plays a more direct role in ergosterol homeostasis. To date, eEF2 is the only known diphthamide-modified protein. Whether the roles of the Dph enzymes in ergosterol homeostasis are mediated by diphthamide modification of eEF2, modification of other, as-yet-unidentified substrates, or distinct biochemical activities remains to be determined.

## Acknowledgements

We thank members of the Weeks lab, A. Hoskins, and D. Bolshakov for helpful discussions. This work was supported in part by startup funds from the University of Wisconsin-Madison Department of Biochemistry by a Packard Fellowship in Science and Engineering (2021-73007) to A.M.W, and by a Packard Fellowship in Science and Engineering to S.M.C. L.E.M. was supported in part by the UW-Madison Biotechnology Training Program under grant number NIH 5 T32 GM135066 and by William H. Peterson and Dr. Steven Babcock Agricultural Chemistry Graduate Fellowships from the University of Wisconsin-Madison Department of Biochemistry.

## Author Contributions

**Lauren E. Mazurkiewicz:** Conceptualization, Data curation, Formal analysis, Funding acquisition, Investigation, Methodology, Software, Validation, Visualization, Writing – original draft, Writing – review & editing

**Zhejing Xu:** Formal analysis, Investigation, Methodology, Software, Visualization, Writing – review & editing

**Scott M. Coyle:** Formal analysis, Funding acquisition, Methodology, Software, Visualization, Writing – review & editing

**Amy M. Weeks:** Conceptualization, Data curation, Formal analysis, Funding acquisition, Methodology, Project administration, Software, Supervision, Validation, Visualization, Writing – original draft, Writing – review & editing

## Data Availability

LC-MS/MS raw, peak list, result and quantification files are deposited in the MassIVE/ProteomeXchange databases. The dataset identifiers are: MSV000103095 (DPH2 and DPH3 knockout TMT quantitative proteomics), PXD083617 (DPH2 TAP tag affinity purification mass spectrometry), PXD083707 (Dph2-TurboID proximity biotinylation in yeast with label free quantification), PXD083702 (Dph2-TurboID proximity biotinylation in yeast with TMT quantification), and PXD084092 (thermal proteome profiling of DPH2 knockout *S. cerevisiae*).

## Code Availability

The code used to generate quantitative plots for the manuscript and supplementary figures is available at https://github.com/aweeks8/Dph2-proteomics and has been archived on Zenodo with DOI: 10.5281/zenodo.25370757.

## Supplementary Material

Supplementary PDF: Supplementary Tables S1-S11 and Supplementary Figures S1-S36. S Supplementary Datasets S1-S5 are provided as Microsoft Excel (xlsx) files.

Supplementary Dataset S1: TMT quantitative proteomic analysis of *dph2*Δ and *dph3*Δ yeast compared to wild-type (BY4742). Protein identification and quantification results, including protein abundance measurements, abundance ratios, and p-values for *dph2*Δ and *dph3*Δ cells with wild-type cells, and Gene Ontology (GO) term annotations.

Supplementary Dataset S2: Label-free quantitative affinity enrichment-mass spectrometry (AE-MS) analysis of Dph2. Protein identification and quantification results, including protein abundance measurements, abundance ratios, p-values for comparison of Dph2-TAP samples with the combined Gal83-TAP and Xks1-TAP control group (other TAP), and Gene Ontology (GO) annotations.

Supplementary Dataset S3: TMT quantitative TurboID proximity labeling proteomic analysis of Dph2. Protein identification and quantification results, including protein abundance measurements, abundance ratios, p-values for comparisons of Dph2-TurboID samples with TurboID control samples, and Gene Ontology (GO) annotations.

Supplementary Dataset S4: LFQ quantitative TurboID proximity labeling proteomic analysis of Dph2. Protein identification and quantification results, including protein abundance measurements, abundance ratios, p-values for comparisons of Dph2-TurboID samples with TurboID control samples, and Gene Ontology (GO) annotations.

Supplementary Dataset S5: Thermal proteome profiling and NPARC analysis of wild-type and dph2Δ yeast. Contains the following worksheets: Normalized relative protein abundances, Model Metrics with R^2 (thermal melting curve fitting parameters), Statistical results (F-statistics and p-values), and Filtered NPARC results (a consolidated protein-level summary of NPARC results).

