## Supplementary Figures and Tables for "Proteomic and phenotypic profiling link diphthamide biosynthesis proteins to ergosterol and membrane biology"

*Correspondence: amweeks@wisc.edu

### Supplementary Table S1. Yeast strains used in this study.

| Strain | Genotype | Plasmid | Source[a] |
|---|---|---|---|
| BY4742 | *MATα his3Δ1 leu2Δ0 lys2Δ0 ura3Δ0* | None | YSC1049 |
| *dph1*Δ | *MATα dph1Δ::KanMX4* BY4742 | None | YSC6272-201918946 |
| *dph2*Δ | *MATα dph2Δ::KanMX4* BY4742 | None | YSC6272-201921053 |
| *dph3*Δ | *MATα dph3Δ::KanMX4* BY4742 | None | YSC6272-201922835 |
| *dph4*Δ | *MATα dph4Δ::KanMX4* BY4742 | None | YSC6272-201922409 |
| *dph5*Δ | *MATα dph5Δ::KanMX4* BY4742 | None | YSC6272-201920327 |
| *dph6*Δ | *MATα dph6Δ::KanMX4* BY4742 | None | YSC6272-201920312 |
| *dph7*Δ | *MATα dph7Δ::KanMX4* BY4742 | None | YSC6272-201919729 |
| BY4741 | *MATa his3Δ1 leu2Δ0 met15Δ0 ura3Δ0* | None | YSC1048 |
| *DPH2*-TAP | *MATa DPH2-TAP::HIS3MX6* BY4741 | None | YSC1178-202232124 |
| *GAL83*-TAP | *MATa GAL83-TAP::HIS3MX6* BY4741 | None | YSC1178-202230800 |
| *XKS1*-TAP | *MATa XKS1-TAP::HIS3MX6* BY4741 | None | YSC1178-202231324 |
| *erg4*Δ | *MATα erg4Δ::KanMX4* BY4742 | None | YSC6272-201920530 |
| *snx4*Δ | *MATα snx4Δ::KanMX4* BY4742 | None | YSC6272-201918311 |
| *bst1*Δ | *MATα bst1Δ::KanMX4* BY4742 | None | YSC6272-201921512 |
| *vac7*Δ | *MATα vac7Δ::KanMX4* BY4742 | None | YSC6272-201919432 |
| *tlg2*Δ | *MATα tlg2Δ::KanMX4* BY4742 | None | YSC6272-201918573 |
| *kes1*Δ | *MATα kes1Δ::KanMX4* BY4742 | None | YSC6272-201918573 |
| *vps29*Δ | *MATα vps29Δ::KanMX4* BY4742 | None | YSC6272-201918011 |
| *vps5*Δ | *MATα vps5Δ::KanMX4* BY4742 | None | YSC6272-201918698 |
| *vps11*Δ | *MATα vps11Δ::KanMX4* BY4742 | None | YSC6272-201917893 |
| *vps3*Δ | *MATα vps3Δ::KanMX4* BY4742 | None | YSC6272-201920493 |
| *vps4*Δ | *MATα vps4Δ::KanMX4* BY4742 | None | YSC6272-201921484 |
| *vps26*Δ | *MATα vps26Δ::KanMX4* BY4742 | None | YSC6272-201918299 |
| *arv1*Δ | *MATα arv1Δ::KanMX4* BY4742 | None | YSC6272-201921135 |
| *dph2*Δ | *MATα dph2Δ::KanMX4* BY4742 | pRS415-DPH2pr | This study |
| *dph2*Δ | *MATα dph2Δ::KanMX4* BY4742 | pRS415-DPH2pr-V5-TurboID | This study |
| *dph2*Δ | *MATα dph2Δ::KanMX4* BY4742 | pRS415-DPH2pr-TurboID-V5 | This study |
| *dph2*Δ | *MATα dph2Δ::KanMX4* BY4742 | pRS415-DPH2pr-V5-TurboID-DPH2 | This study |
| *dph2*Δ | *MATα dph2Δ::KanMX4* BY4742 | pRS415-DPH2pr-DPH2-TurboID-V5 | This study |
| *dph1*Δ | *MATα dph1Δ::KanMX4* BY4742 | pRS415-DPH1pr | This study |
| *dph1*Δ | *MATα dph1Δ::KanMX4* BY4742 | pRS415-DPH1pr-DPH1 | This study |
| *dph1*Δ | *MATα dph1Δ::KanMX4* BY4742 | pRS415-DPH1pr-DPH1(C239S/C368S) | This study |
| *dph2*Δ | *MATα dph2Δ::KanMX4* BY4742 | pRS415-DPH2pr-DPH2 | This study |
| *dph2*Δ | *MATα dph2Δ::KanMX4* BY4742 | pRS415-DPH2pr-DPH2(C107S/C362S) | This study |

| | | | |
|---|---|---|---|
| *dph6*Δ | *MATα dph6Δ::KanMX4* BY4742 | pRS415-DPH6pr | This study |
| *dph6*Δ | *MATα dph6Δ::KanMX4* BY4742 | pRS415-DPH6pr-DPH6 | This study |
| *dph6*Δ | *MATα dph6Δ::KanMX4* BY4742 | pRS415-DPH6pr-DPH6(E220A) | This study |
| *dph2*Δ | *MATα dph2Δ::KanMX4* BY4742 | pRS415-CAN1pr-CAN1-GFP | This study |
| *dph7*Δ | *MATα dph7Δ::KanMX4* BY4742 | pRS415-CAN1pr-CAN1-GFP | This study |
| BY4742 | *MATα his3Δ1 leu2Δ0 lys2Δ0 ura3Δ0* | pRS415-CAN1pr-CAN1-GFP | This study |
| *kes1*Δ | *MATα kes1Δ::KanMX4* BY4742 | pRS415-CAN1pr-CAN1-GFP | This study |

[a]Alphanumeric identifiers are catalog numbers for yeast strains obtained from Horizon Discovery.

**Supplementary Table S2. Primers used for gene deletion verification.**

| Primer | Sequence (5'-3') |
| --- | --- |
| DPH1_A | ATGATTATCTCTAAACCCACTGCAC |
| DPH1_B | AATGAGTAAATCAGCAAACCTTCAG |
| DPH1_C | GTATTCATCGGTGATGGTAGATTTC |
| DPH1_D | CTGGTTCTGTTTTAGGTGTATTGCT |
| DPH2_A | TCGGAGTGTATGTGTGAAAAGAATA |
| DPH2_B | GTGTCAGCTAAAACCCAAAACTTTA |
| DPH2_C | AAGGTACTGTATCCACTTCAGCATC |
| DPH2_D | TACTAGATGTTCCGTGTAAACCACA |
| DPH3_A | GAAAATAGGAACTTCTCACGCAATA |
| DPH3_B | TTCGTAGTACTCAGCCAAGTCTTCT |
| DPH3_C | AAGAAGACTTGGCTGAGTACTACGA |
| DPH3_D | TGATAATGTCAACAGAAAAATCCCT |
| DPH4_A | AAAGGAGCTGCTAGAGGTAGAAAAG |
| DPH4_B | CATATTCGCGACGAGTTTTTATATT |
| DPH4_C | TTTTCCTTAGACGATTTCTCATTTG |
| DPH4_D | ATGAAAGGCTTTTTATTCCTTTGTT |
| DPH5_A | GTAAGGGTGAGTTAGTGTGCATCTT |
| DPH5_B | GAGAACTAAATCTGTGTGTGTGGTG |
| DPH5_C | ACAAAGGCATACACTCCTGATACTC |
| DPH5_D | TCGCTTGTATACTACTTTGTGGTCA |
| DPH6_A | TGGGATACATAGTTTTCCAGTGTTT |
| DPH6_B | ATAAGATGGCACCTACACTAACAGC |
| DPH6_C | GAACACCTCTCACTGACCAAATAGT |
| DPH6_D | GGTCTTTAGCTTATTCAGGTGCTTT |
| DPH7_A | GATGTTCAAATCTTTTTGTAGTGCC |
| DPH7_B | TTGCATGAATATCTAGTTCGTTTGA |
| DPH7_C | TAACATTCGTTCTCTGGATTTAAGG |
| DPH7_D | TTTAATGATTGATGTCAATTGATGC |
| kanB | CTGCAGCGAGGAGCCGTAAT |
| kanC | TGATTTTGATGACGAGCGTAAT |

**Supplementary Table S3. Expected PCR product sizes (bp) for verification of *DPH* gene deletions.**

| Gene | A + B WT | C + D WT | A + D WT | A + kanB KO | kanC + D KO | A + D KO |
|---|---|---|---|---|---|---|
| *DPH1* | 671 | 913 | 2021 | 650 | 1019 | 2327 |
| *DPH2* | 586 | 426 | 2140 | 586 | 875 | 2119 |
| *DPH3* | 459 | 435 | 869 | 557 | 992 | 2207 |
| *DPH4* | 471 | 494 | 1034 | 556 | 885 | 2099 |
| *DPH5* | 570 | 683 | 1584 | 581 | 1026 | 2265 |
| *DPH6* | 580 | 941 | 2608 | 527 | 949 | 2134 |
| *DPH7* | 718 | 622 | 1822 | 686 | 898 | 2242 |

Note: No PCR product is expected for primer pairs A + kanB and kanC + D in WT strains or for primer pairs A + B and C + D in deletion strains.

**Supplementary Table S4. Plasmids used in this study.**

| Plasmid[a] | Plasmid Description |
| --- | --- |
| pRS415-DPH2pr | endogenous *DPH2* promoter empty vector |
| pRS415-DPH2pr-V5-TurboID | expression of N-terminal tagged TurboID with endogenous *DPH2* promoter |
| pRS415-DPH2pr-TurboID-V5 | expression of C-terminal tagged TurboID with endogenous DPH2 promoter |
| pRS415-DPH2pr-V5-TurboID-DPH2 | expression of N-terminal tagged TurboID-Dph2 fusion with endogenous DPH2 promoter |
| pRS415-DPH2pr-DPH2-TurboID-V5 | expression of C-terminal tagged Dph2-TurboID fusion with endogenous DPH2 promoter |
| pRS415-DPH1pr | endogenous DPH1 promoter empty vector |
| pRS415-DPH1pr-DPH1 | expression of WT Dph1 with endogenous *DPH1* promoter |
| pRS415-DPH1pr-DPH1(C239S/C368S) | expression of catalytic mutant Dph1 with endogenous *DPH1* promoter |
| pRS415-DPH2pr-DPH2 | expression of WT Dph2 with endogenous *DPH2* promoter |
| pRS415-DPH2pr-DPH2(C107S/C362S) | expression of catalytic mutant Dph2 with endogenous *DPH2* promoter |
| pRS415-DPH6pr | endogenous DPH6 promoter empty vector |
| pRS415-DPH6pr-DPH6 | expression of WT Dph6 with endogenous *DPH6* promoter |
| pRS415-DPH6pr-DPH6(E220A) | expression of catalytic mutant Dph6 with endogenous *DPH6* promoter |
| pRS415-CAN1pr-CAN1-GFP | expression of C-terminal GFP tagged Can1 with endogenous *CAN1* promoter |

[a]The native promoter of the specified gene is indicated with the suffix ‘pr’. Amino acid substitutions in the encoded proteins are indicated in parentheses using single-letter amino acid notation.

**Supplementary Table S5. Primers use for cloning and site-directed mutatgenesis.**

| Name | Sequence (5'-3') | Purpose[a] | Plasmids constructed |
| --- | --- | --- | --- |
| DPH2pr_pRS415_F | CGAATTGGGTACCGGGCCCCCCCTCGAGTAGTATTAACAGGGCTGGTTAT | DPH2 promoter amplification (XhoI) | pRS415-*DPH2*pr, pRS415-*DPH2*pr-*DPH2* |
| DPH2pr_pRS415_R | CCTACTAGTGGCCAGTGCGGCCGCTTTTCAACCTTTGCACGATCTTTC | DPH2 promoter amplification (NotI) | pRS415-*DPH2*pr |
| Dph2_BamHI_F | ACATTTTCAATTAAGATGGCTCGGGATCCATGGAAGTTGCACCGGCCTTATCGAC | DPH2 amplification (unused vector overhang) | for initial construction of DPH2-SGlinker-TurboID-V5 |
| Dph2_SGlinker_R | TCCTGATCCGCTTCCTGATCCGCTTCCTGATTTGTTTTCCTTTTTCATAGCGTCTTCG | DPH2 amplification (C-terminal 5×SG linker) | for initial construction of DPH2-SGlinker-TurboID-V5 |
| TurboID-V5_F | TCAGGAAGCGGATCAGGAAGCGGATCAGGAATGAAAGACAATACTGTGCCTCTGAAG | TurboID-V5 amplification (N-terminal 5×SG linker) | for initial construction of DPH2-SGlinker-TurboID-V5 |
| TurboID-V5_R | AAGCGTGACATAACTAATTACATGACTCGAGCTATTAGGTGCTGTCCAGGCCCAGC | TurboID-V5 amplification (unused vector overhangs) | for initial construction of DPH2-SGlinker-TurboID-V5 |
| Dph2_pRS415-DPH2pr_F | GAAAGATCGTGCAAAGGTTGAAAAGCGGCCGCATGGAAGTTGCACCGGCCTT | DPH2-SGlinker-TurboID-V5 amplification (DPH2 promoter overhang, NotI) | pRS415-*DPH2*pr-*DPH2*-TurboID-V5 |
| TurboID-V5_pRS415_R | CCTACTAGTGGCCAGTGCGGCCGCCTATTAGGTGCTGTCCAGGCCC | DPH2-SGlinker-TurboID-V5 amplification (NotI) | pRS415-*DPH2*pr-*DPH2*-TurboID-V5, pRS415-*DPH2*pr-TurboID-V5 |
| TurboID_pRS415-DPH2pr_F | ATCGTGCAAAGGTTGAAAAGCGGCCGCATGAAAGACAATACTGTGCC | TurboID-V5 amplification (DPH2 promoter overhang, NotI) | pRS415-*DPH2*pr-TurboID-V5 |
| V5-TurboID_pRS415-DPH2pr_F1 | CCCCTGCTGGGCCTGGACAGCACCATGAAAGACAATACTGTGCC | V5-TurboID amplification (DPH2 promoter overhang) | pRS415-*DPH2*pr-V5-TurboID-D*PH2*, pRS415-*DPH2*pr-V5-TurboID |
| V5-TurboID_pRS415-DPH2pr_F2 | CGTGCAAAGGTTGAAAAGCGGCCGCATGGGCAAGCCCATCCCCAACCCCCTGCTGGG | V5-TurboID amplification (DPH2 promoter overhang) | pRS415-*DPH2*pr-V5-TurboID-D*PH2*, pRS415-*DPH2*pr-V5-TurboID |

| **Name** | **Sequence (5'-3')** | **Purpose[a]** | **Plasmids constructed** |
| --- | --- | --- | --- |
| TurboID-SGlinker_R | TCCTGATCCGCTTCCTGATCCGCTTCCTGAGCTAGCCTTTTCGGCAGACC | TurboID amplification (C-terminal 5×SG linker) | pRS415-*DPH2*pr-V5-TurboID-D*PH2* |
| SGlinker-Dph2_F | TCAGGAAGCGGATCAGGAAGCGGATCAGGAATGGAAGTTGCACCGGCCTTAT | DPH2 amplification (N-terminal 5×SG linker) | pRS415-*DPH2*pr-V5-TurboID-D*PH2* |
| Dph2_pRS415_R | GCCTACTAGTGGCCAGTGCGGCCGCCTATTATTTGTTTTCCTTTTTCATA | DPH2 amplification (NotI) | pRS415-*DPH2*pr-V5-TurboID-D*PH2* |
| TurboID_pRS415_R | CCGCCTACTAGTGGCCAGTGCGGCCGCCTATTAGCTAGCCTTTTCGGC | TurboID amplification (NotI) | pRS415-*DPH2*pr-V5-TurboID |
| pRS415-DPH1pr_F | ATTGGGTACCGGGCCCCCCCTCGAGACGATCGAAGGTGTAAACTTCAGTA | DPH1 promoter amplification (XhoI) | pRS415-*DPH1*pr, pRS415-*DPH1*pr-*DPH1* |
| pRS415-DPH1_R | GCCTACTAGTGGCCAGTGCGGCCGCCTATTCAATCGCATGTTTCGGAGTT | DPH1 amplification (NotI) | pRS415-*DPH1*pr-*DPH1* |
| pRS415-DPH1pr_R | GCCTACTAGTGGCCAGTGCGGCCGCTACGAAAAAGAAATGCTTCAAGCTA | DPH1 promoter amplification (NotI) | pRS415-*DPH1*pr |
| pRS415_DPH2_R | GCCTACTAGTGGCCAGTGCGGCCGCTCATTTGTTTTCCTTTTTCATAGCG | DPH2 amplification (NotI) | pRS415-*DPH2*pr-*DPH2* |
| pRS415-DPH6pr_F | ATTGGGTACCGGGCCCCCCCTCGAGCAAATGCTCGTTACTAATTTGCTAA | DPH6 promoter amplification (XhoI) | pRS415-*DPH6*pr, pRS415-*DPH6*pr-*DPH6* |
| pRS415-DPH6_R | GCCTACTAGTGGCCAGTGCGGCCGCTTAGGAACGAATATGCAACCCAAAG | DPH6 amplification (NotI) | pRS415-*DPH6*pr-*DPH6* |
| pRS415-DPH6pr_R | GCCTACTAGTGGCCAGTGCGGCCGCGATACTGACTTATTGGGCTTTGAAT | DPH6 promoter amplification (NotI) | pRS415-*DPH6*pr |
| Dph1_C239S_F | GGGTGAAGTATTGGGGAGTACTTCTGAAAGATTAG | Dph1 C239S mutagenesis | pRS415-*DPH1*pr-$DPH1^{C239S\ C368S}$ |

| Name | Sequence (5'-3') | Purpose[a] | Plasmids constructed |
| --- | --- | --- | --- |
| Dph1_C239S_R | CTAATCTTTCAGAAGTACTCCCCAATACTTCACCC | Dph1 C239S mutagenesis | pRS415-*DPH1*pr-$DPH1^{C239S\ C368S}$ |
| Dph1_C368S_F | TTTTGTTCAGGTCGCAAGTCCTAGACTGTCCATCG | Dph1 C368S mutagenesis | pRS415-*DPH1*pr-$DPH1^{C239S\ C368S}$ |
| Dph1_C368S_R | CGATGGACAGTCTAGGACTTGCGACCTGAACAAAA | Dph1 C368S mutagenesis | pRS415-*DPH1*pr-$DPH1^{C239S\ C368S}$ |
| Dph2_C107S_F | AGCGTACAGTGCATGCAGTGTAGACGAGGTCGCTG | Dph2 C107S mutagenesis | pRS415-*DPH2*pr-$DPH2^{C107S\ C362S}$ |
| Dph2_C107S_R | CAGCGACCTCGTCTACACTGCATGCACTGTACGCT | Dph2 C107S mutagenesis | pRS415-*DPH2*pr-$DPH2^{C107S\ C362S}$ |
| Dph2_C362S_F | TTGGTGCATTCTCGGTAGTAGCCAAAGCGGTATCA | Dph2 C362S mutagenesis | pRS415-*DPH2*pr-$DPH2^{C107S\ C362S}$ |
| Dph2_C362S_R | TGATACCGCTTTGGCTACTACCGAGAATGCACCAA | Dph2 C362S mutagenesis | pRS415-*DPH2*pr-$DPH2^{C107S\ C362S}$ |
| Dph6_E220A_F | AGAGGGTGGGGAGTTTGCGACAATGGTCTTGGATG | Dph6 E220A mutagenesis | pRS415-*DPH6*pr-$DPH6^{E220A}$ |
| Dph6_E220A_R | CATCCAAGACCATTGTCGCAAACTCCCCACCCTCT | Dph6 E220A mutagenesis | pRS415-*DPH6*pr-$DPH6^{E220A}$ |
| Can1pr_LEM_pRS415_F | ATTGGGTACCGGGCCCCCCCTCGAGATGGAACACGGAGTAAAATATTGTG | CAN1pr-CAN1-GFP amplification[b] | pRS415-*CAN1*pr-*CAN1*-GFP |
| GFP_LEM_pRS415_R | GCCTACTAGTGGCCAGTGCGGCCGCCTATTTGTATAGTTCATCCATGCCA | CAN1pr-CAN1-GFP amplification[b] | pRS415-*CAN1*pr-*CAN1*-GFP |

[a]Restriction sites in parentheses were introduced in primer overhangs

[b]CAN1pr-CAN1-GFP was amplified from yeast GFP collection genomic DNA (Invitrogen, ORF YEL063C)

**Supplementary Table S6. TMT labeling efficiency for TMT-based quantitative proteomics of WT, *dph2*Δ, and *dph3*Δ cells.**

| Labeling site | Total sites | Labeled sites | Labeling efficiency (%)* |
|---|---|---|---|
| N terminus | 27440 | 26869 | 97.92 |
| lysine | 20967 | 19584 | 93.40 |
| overall | 48407 | 46453 | 95.96 |

*To calculate labeling efficiencies, LC-MS/MS data were searched against the *Saccharomyces cerevisiae* S288C SwissProt FASTA database (downloaded October 22, 2020) as described in Methods, but with TMT6plex on N-termini and lysine specified as a dynamic modification. Labeling efficiency was calculated using Peptide Groups as the percentage of potential labeling sites modified with TMT6plex. Acetylated N termini were excluded as potential labeling sites.

**Supplementary Table S7. TMT labeling efficiency for TurboID experiments.**

| Labeling site | Total sites | Labeled sites | Labeling efficiency (%) |
| --- | --- | --- | --- |
| N-terminus | 34014 | 32964 | 96.91 |
| Lysine | 25207 | 24520 | 97.27 |
| Overall | 59221 | 57484 | 97.07 |

*To calculate labeling efficiencies, LC-MS/MS data were searched against the *Saccharomyces cerevisiae* S288C SwissProt FASTA database (downloaded October 22, 2020) as described in Methods, but with TMT6plex on N-termini and lysine specified as a dynamic modification. Labeling efficiency was calculated using Peptide Groups as the percentage of potential labeling sites modified with TMT6plex. Acetylated N termini were excluded as potential labeling sites.

**Supplementary Table S8. Summary of protein quantification in thermal proteome profiling experiments.** Protein counts were determined from normalized relative abundance measurements for each TMT experiment.

| Genotype | Replicate | Proteins quantified | Quantified at all 11 temperatures (n) | Quantified at all 11 temperatures (%) |
| --- | --- | --- | --- | --- |
| WT | A | 2,133 | 2,133 | 100 |
| WT | B | 2,163 | 2,162 | 99.95 |
| WT | C | 2,187 | 2,185 | 99.91 |
| WT | D | 2,084 | 2,084 | 100 |
| *dph2*Δ | A | 2,105 | 2,103 | 99.9 |
| *dph2*Δ | B | 2,138 | 2,137 | 99.95 |
| *dph2*Δ | C | 2,122 | 2,122 | 100 |
| *dph2*Δ | D | 2,103 | 2,102 | 99.95 |

**Supplementary Table S9. TMT labeling efficiencies for thermal proteome profiling experiments.** Labeling efficiencies were calculated from high-confidence peptide groups as the percentage of available labeling sites modified by TMT. Acetylated peptide N-termini were excluded from the number of available N-terminal labeling sites. Overall labeling efficiency was calculated by combining N-terminal and lysine labeling site counts.

| Genotype | Replicate | N-terminal labeling (%) | Lysine labeling (%) | Overall labeling (%) |
| --- | --- | --- | --- | --- |
| WT | A | 96.2 | 90.72 | 93.62 |
| WT | B | 96.51 | 91.99 | 94.41 |
| WT | C | 94.72 | 86.49 | 90.82 |
| WT | D | 96.05 | 88.04 | 92.21 |
| *dph2*Δ | A | 94.31 | 86.82 | 90.75 |
| *dph2*Δ | B | 96.85 | 91.18 | 94.16 |
| *dph2*Δ | C | 95.8 | 89.61 | 92.83 |
| *dph2*Δ | D | 96.92 | 91.16 | 94.18 |

**Supplementary Table S10. Precursor isolation interference in thermal proteome profiling experiments.** Summary statistics for precursor isolation interference across peptide-spectrum matches (PSMs) in each of the eight TMT experiments, consisting of four biological replicates each of WT and *dph2*$\Delta$ cells.

| Sample | Mean interference (%) | Median interference (%) | SD (%) | Total PSMs |
| --- | --- | --- | --- | --- |
| DPH2_A | 12.80 | 4.42 | 17.00 | 31,020 |
| DPH2_B | 13.27 | 5.11 | 17.42 | 32,237 |
| DPH2_C | 13.13 | 4.90 | 17.26 | 30,417 |
| DPH2_D | 13.16 | 5.07 | 17.16 | 30,563 |
| WT_A | 13.21 | 4.98 | 17.25 | 34,990 |
| WT_B | 12.78 | 4.53 | 17.05 | 31,689 |
| WT_C | 13.23 | 4.71 | 17.45 | 33,278 |
| WT_D | 13.37 | 5.44 | 17.32 | 28,222 |

**Supplementary Table S11. Summary of NPARC analysis and protein filtering.** Curve-quality criteria (see table) were applied to the WT and *dph2*Δ melting curves generated by the NPARC alternative model. The numbers of proteins meeting individual and combined filtering criteria are shown.

| Criterion | Number of proteins |
| --- | --- |
| Proteins analyzed by NPARC | 1,904 |
| Proteins with calculated p-values | 1,889 |
| R-squared > 0.8 for both curves | 1,339 |
| Lower plateau < 0.3 for both curves | 1,290 |
| Proteins passing both curve-quality filters | 1,194 |
| Nominal p-value < 0.05 | 148 |
| Proteins passing both curve-quality filters and p-value < 0.05 | 68 |

**Supplementary Figure S1. PCR verification of *DPH* gene deletion strains.** (A) PCR strategy used to verify replacement of the targeted open reading frames (ORFs) with the kanMX deletion cassette. Arrows indicate primer binding sites and orientations. Schematics are not drawn to scale. Primer sequences used to verify each deletion are listed in **Supplementary Table S2**. (B-H) Agarose gel electrophoresis of PCR products obtained by amplification of genomic DNA from WT and deletion strains. Numbers above the lanes indicate the primer pairs used for amplification: 1, A + B; 2, A + kanB; 3, C + D; 4, kanC + D; and 5, A + D. Expected PCR product sizes are listed in **Supplementary Table S4** and were observed for all strains.

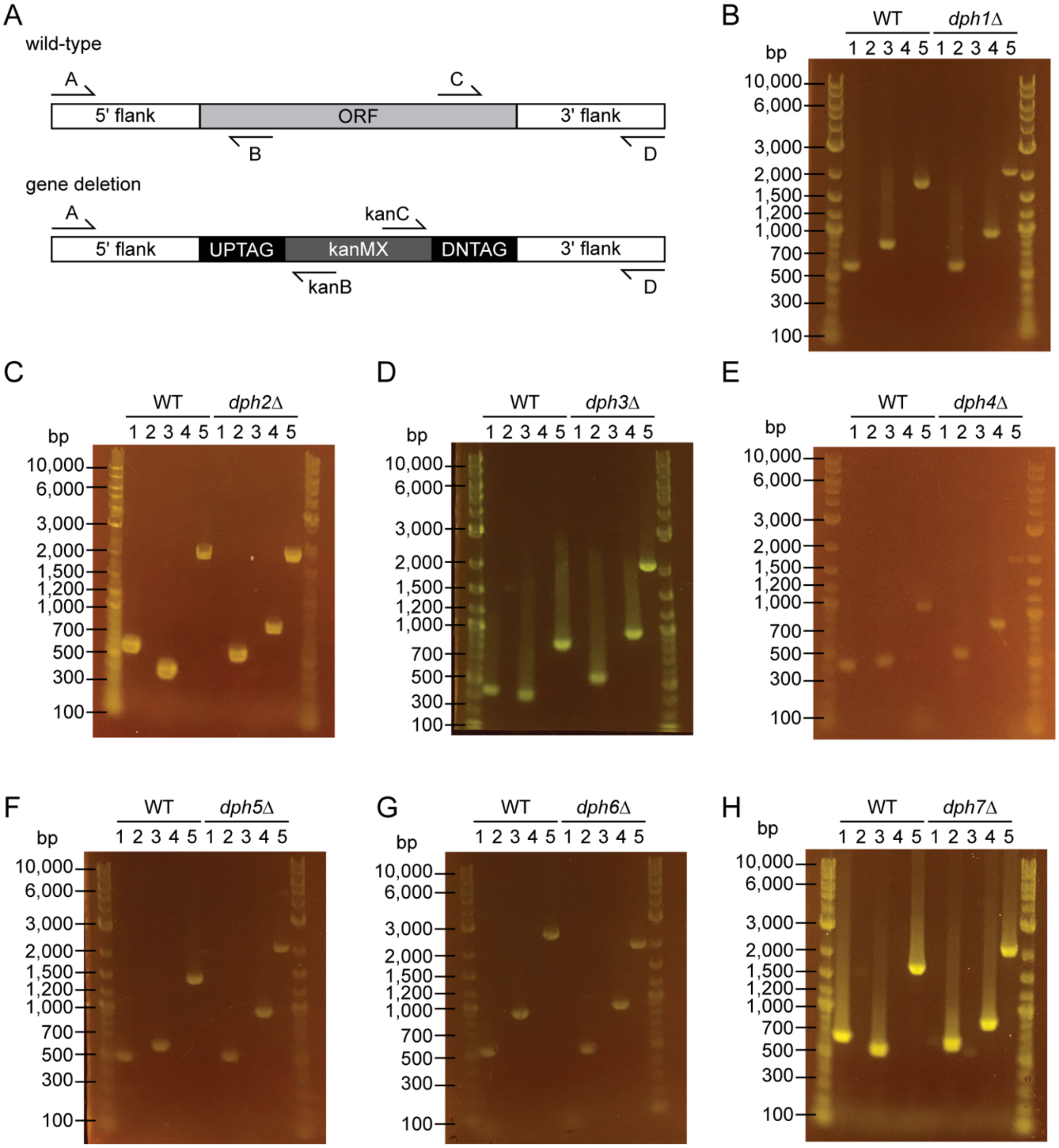

**Supplementary Figure S2. Pairwise comparison of protein abundances for *dph2*Δ biological replicates in TMT based quantitative proteomics.** Scatterplots show normalized protein abundances for each pair of biological replicates, with TMT channels indicated in parentheses. Pearson correlation coefficients (r) are shown for each comparison.

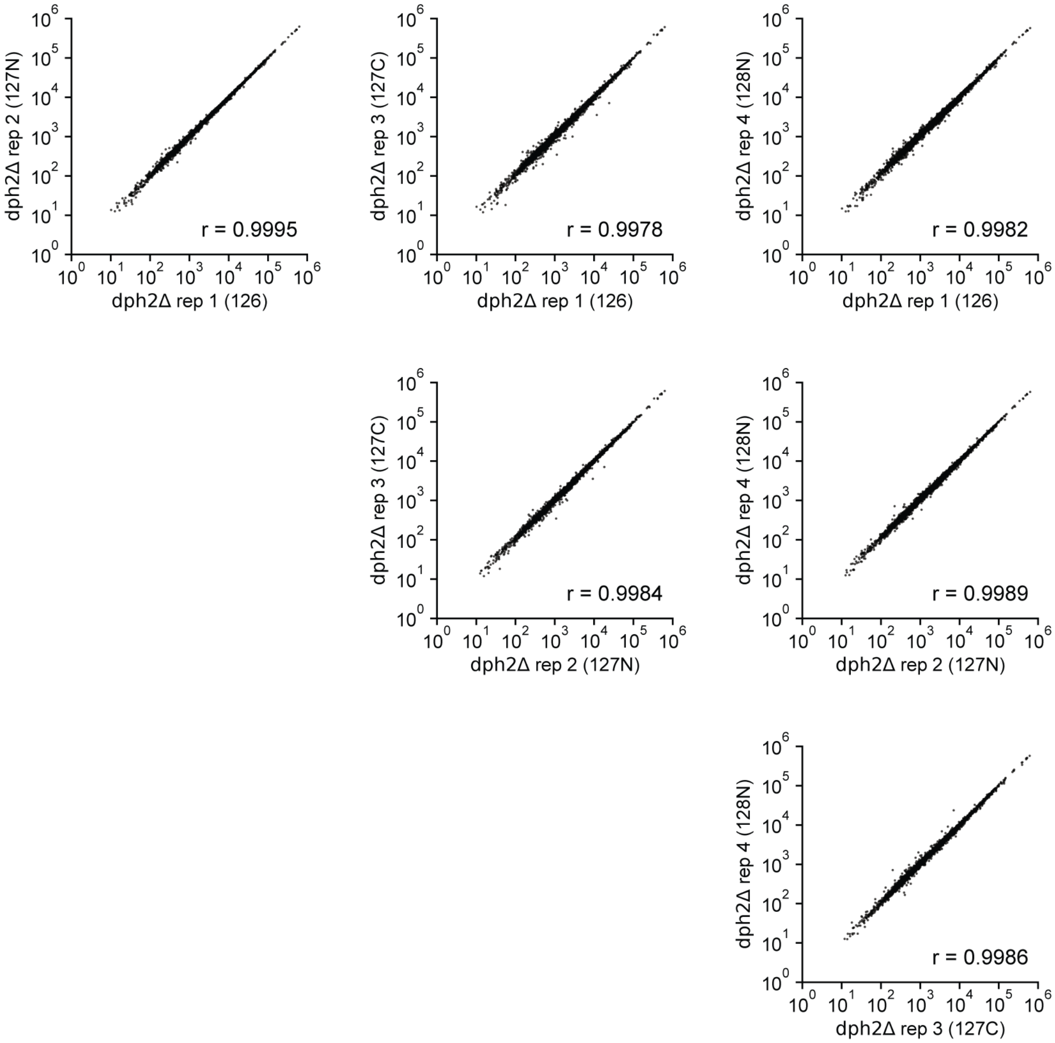

**Supplementary Figure S3. Pairwise comparison of protein abundances for *dph3*Δ biological replicates in TMT based quantitative proteomics.** Scatterplots show normalized protein abundances for each pair of biological replicates, with TMT channels indicated in parentheses. Pearson correlation coefficients (r) are shown for each comparison.

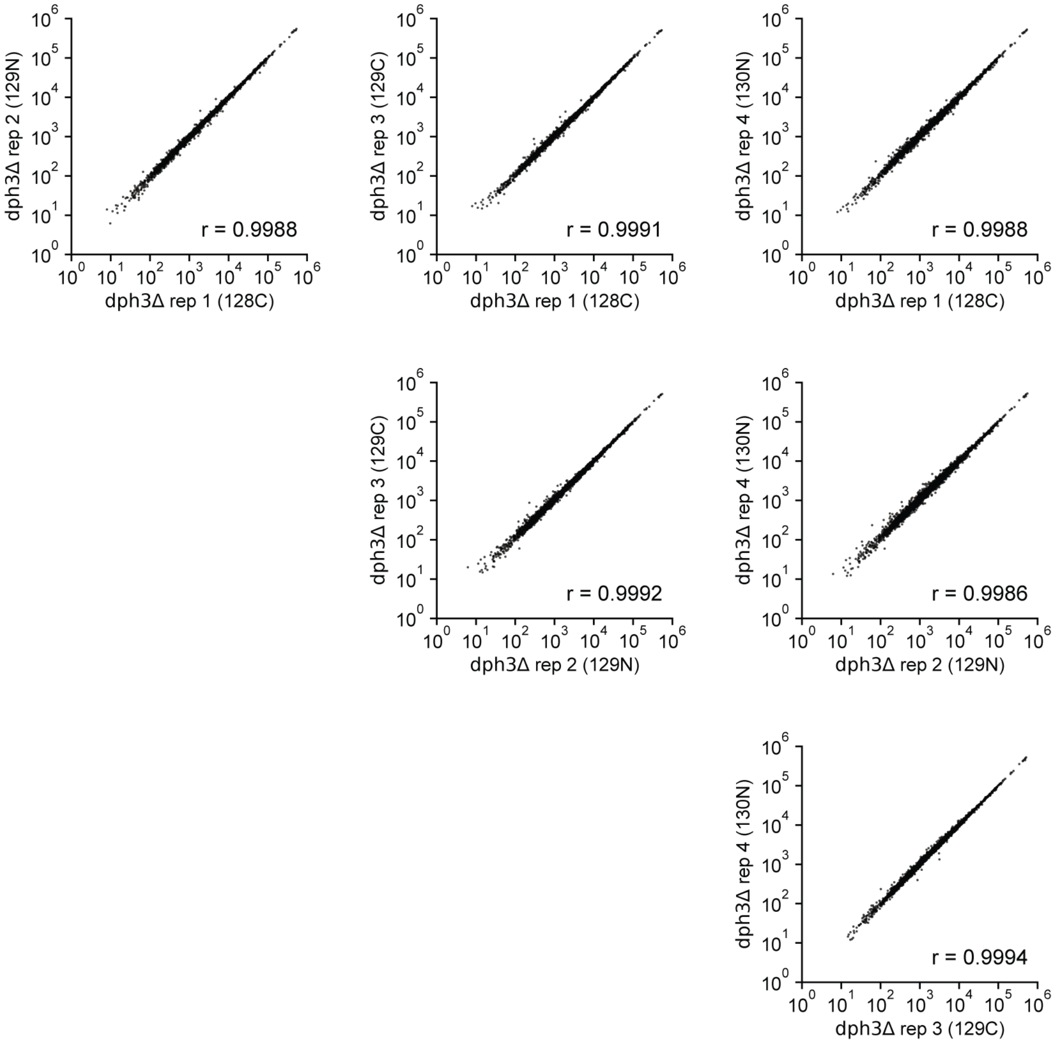

**Supplementary Figure S4. Pairwise comparison of protein abundances for wild-type BY4742 biological replicates in TMT based quantitative proteomics.** Scatterplots show normalized protein abundances for each pair of biological replicates, with TMT channels indicated in parentheses. Pearson correlation coefficients (r) are shown for each comparison.

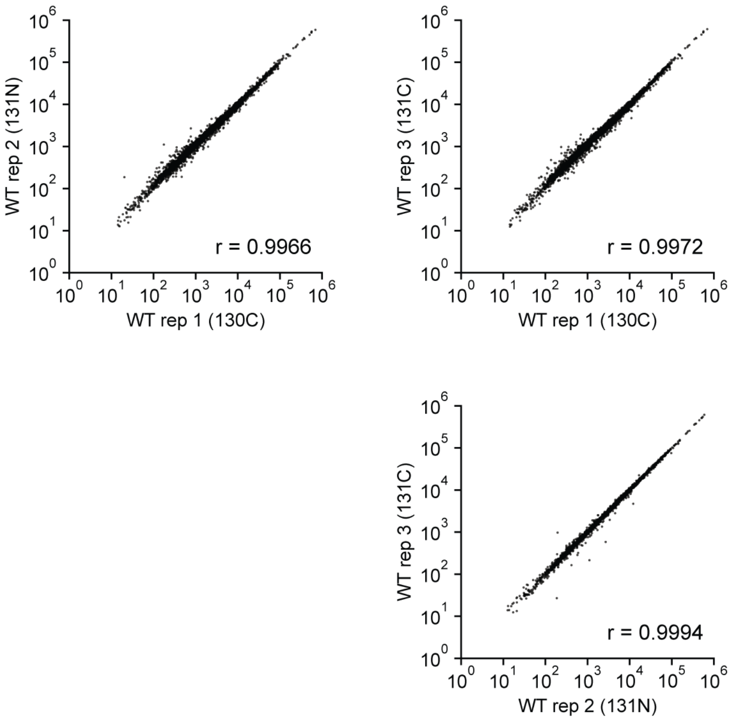

**Supplementary Figure S5. Grouped protein abundance histograms from TMT-based quantitative proteomics of WT, dph2Δ, and dph3Δ cells.** Histograms show the distributions of normalized and scaled protein abundances for (A) *dph2*Δ, (B) *dph3*Δ, and (C) WT yeast.

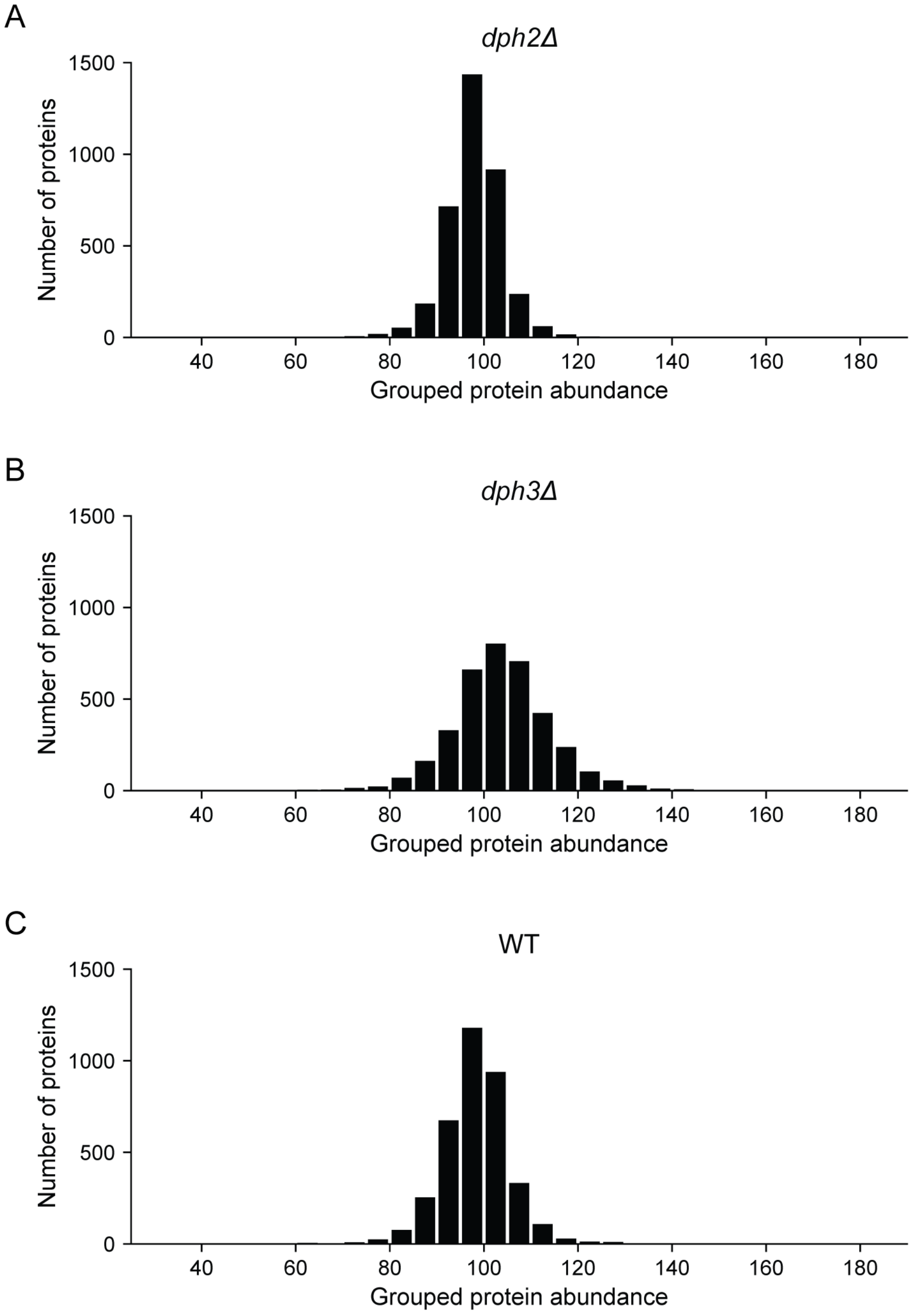

**Supplementary Figure S6. Coefficients of variation for TMT-based quantitative proteomics of WT, *dph2*Δ, and *dph3*Δ cells.** (A) Distributions of protein-level coefficients of variation (CVs) across biological replicates of each yeast strain. Boxes indicate the interquartile range, horizontal lines indicate the median, and whiskers extend to the most extreme values within 1.5 times the interquartile range of the box boundaries. (B) Summary statistics for the CV distributions shown in (A). Each distribution contains 3,671 proteins.

A

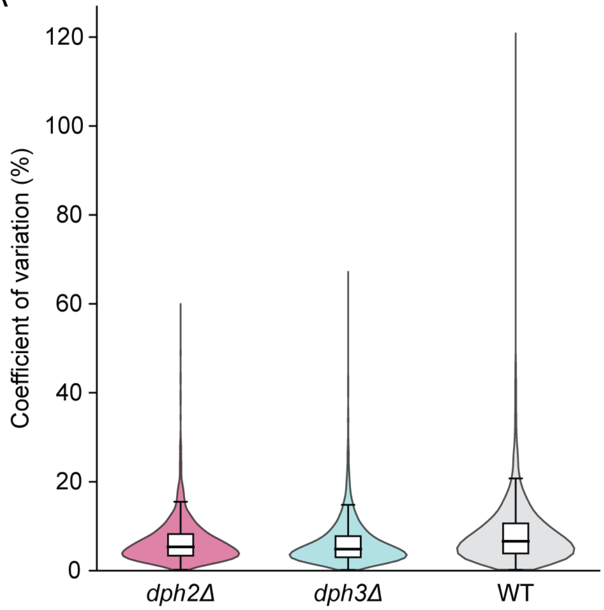


B

| | *dph2*Δ | *dph3*Δ | WT |
| --- | --- | --- | --- |
| Mean CV (%) | 6.49 | 6.2 | 8.28 |
| Median CV (%) | 5.35 | 4.83 | 6.61 |
| Proteins with CV < 10% (%) | 84.15 | 84.77 | 71.83 |
| Proteins with CV < 15% (%) | 94.8 | 94.58 | 88.37 |
| Proteins with CV < 20% (%) | 98.2 | 97.71 | 94.85 |

**Supplementary Figure S7. Precursor isolation interference for TMT-based quantitative proteomics of WT, *dph2*Δ, and *dph3*Δ cells.** (A) Distribution of isolation interference values across peptide-spectrum matches (PSMs). Isolation interference represents the percentage of ion current within the precursor isolation window that is not attributable to the target precursor. (B) Summary statistics for the isolation interference distribution shown in (A).

A

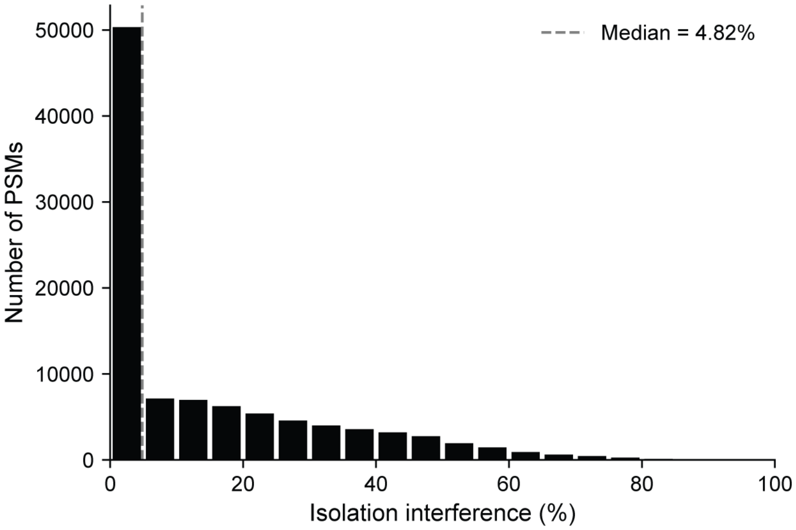


B

| **Statistic** | **Value** |
| --- | --- |
| Number of PSMs | 100,123 |
| Mean interference (%) | 13.97 |
| Median interference (%) | 4.82 |
| SD (%) | 18.33 |
| PSMs with 0% interference (%) | 46.37 |
| PSMs with interference < 10% (%) | 57.41 |
| PSMs with interference < 20% (%) | 70.63 |
| PSMs with interference < 30% (%) | 80.58 |

**Supplementary Figure S8. GO term analyses of significantly downregulated proteins in *dph2*Δ and *dph3*Δ cells compared to wild-type cells.** GO term analyses were performed using the *Saccharomyces* Genome Database GO Term Finder. (A) Enriched GO terms among proteins that were significantly decreased in abundance in *dph2*Δ cells vs. wild-type cells. (B) Enriched GO terms among proteins that were significantly decreased in abundance in *dph3*Δ cells vs. wild-type cells.

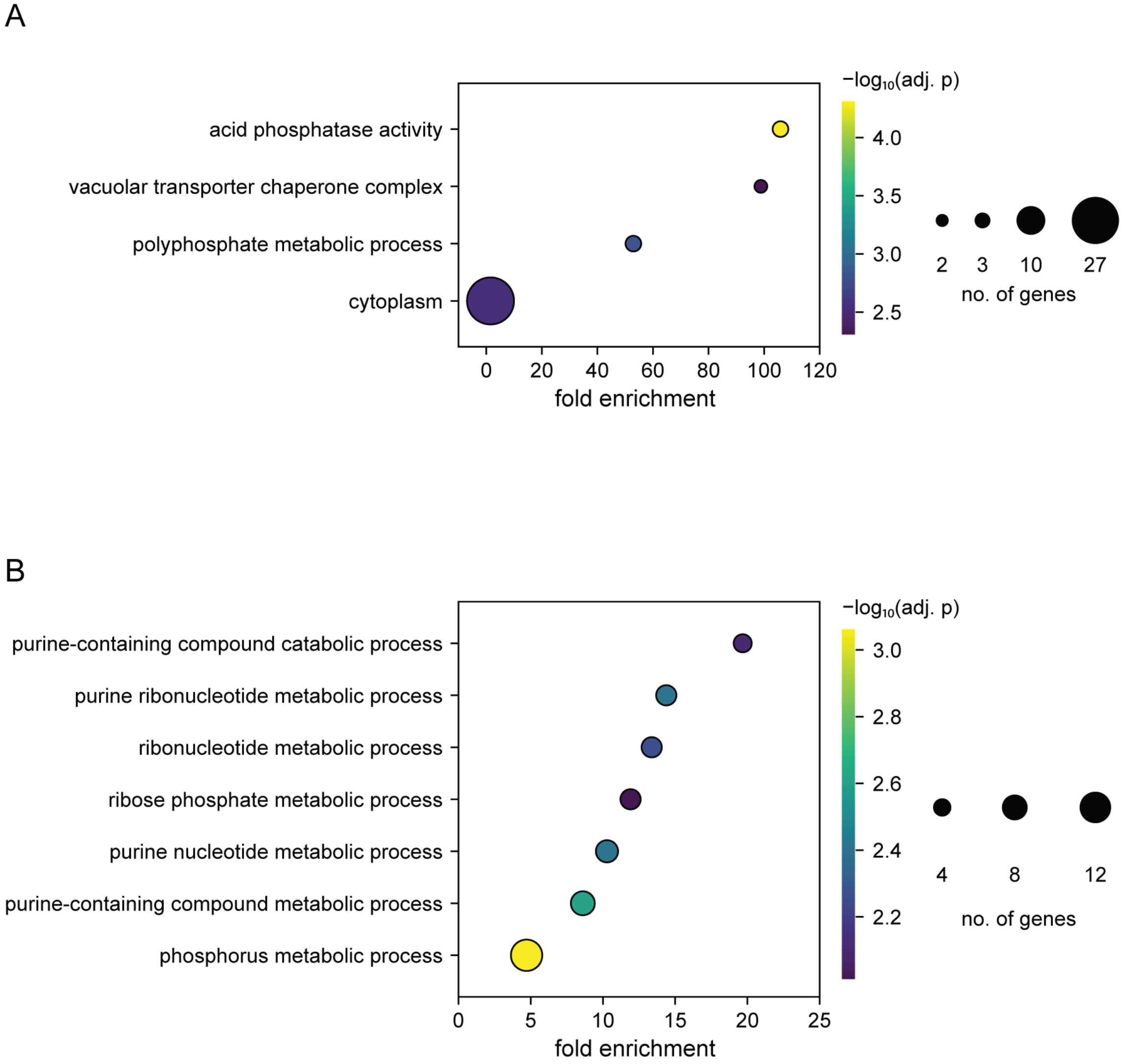

**Supplementary Figure S9. Sordarin sensitivity assays for yeast strains expressing TAP-tagged proteins from their endogenous loci.** Serial dilution spot assays were performed in the absence (left) or presence (right) of 5 µg/mL sordarin. As expected, *dph2*Δ and *dph7*Δ strains were sordarin resistant, indicating disrupted diphthamide biosynthesis, while DPH2-TAP, GAL83-TAP, and XKS1-TAP strains were sordarin sensitive, indicating intact diphthamide biosynthesis.

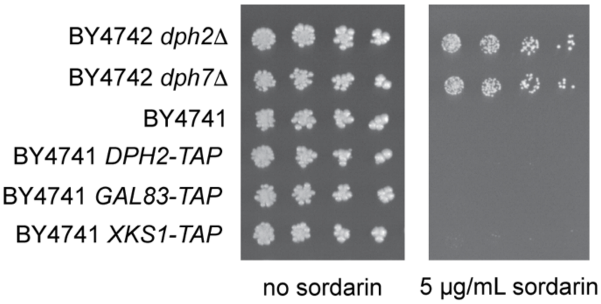

**Supplementary Figure S10. Pairwise comparison of LFQ protein abundances across DPH2-TAP biological replicates.** Scatterplots show protein abundances for the pairs of biological replicates indicated on the x- and y-axes. Only proteins with nonzero abundance values in both replicates were included in each comparison. Pearson correlation coefficients (r) are shown for each comparison.

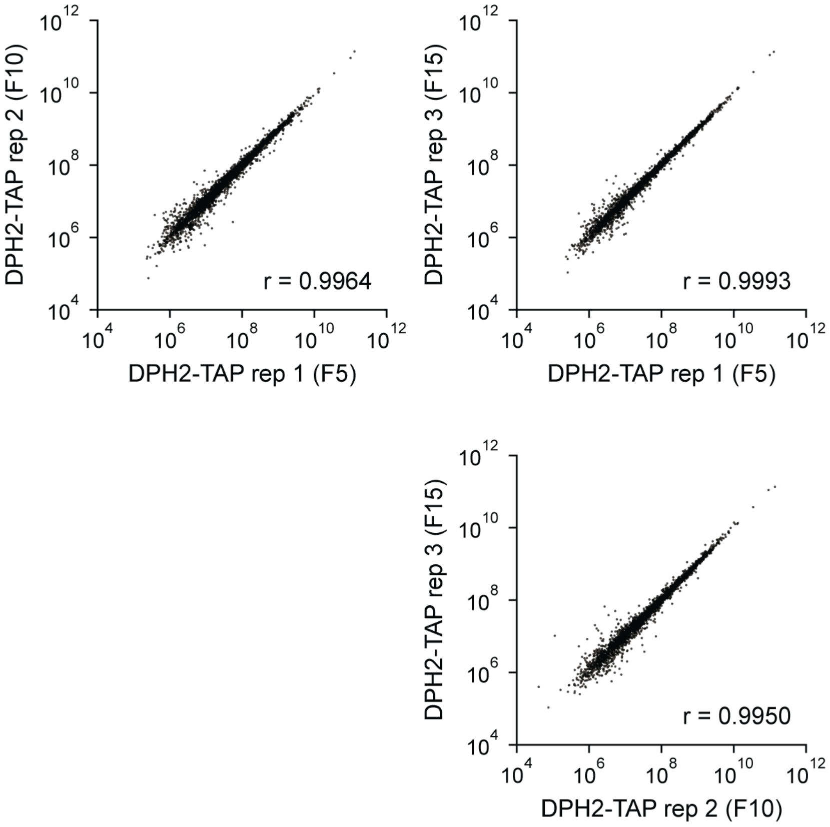

**Supplementary Figure S11. Pairwise comparison of LFQ protein abundances across GAL83-TAP biological replicates.** Scatterplots show protein abundances for the pairs of biological replicates indicated on the x- and y-axes. Only proteins with nonzero abundance values in both replicates were included in each comparison. Pearson correlation coefficients (r) are shown for each comparison.

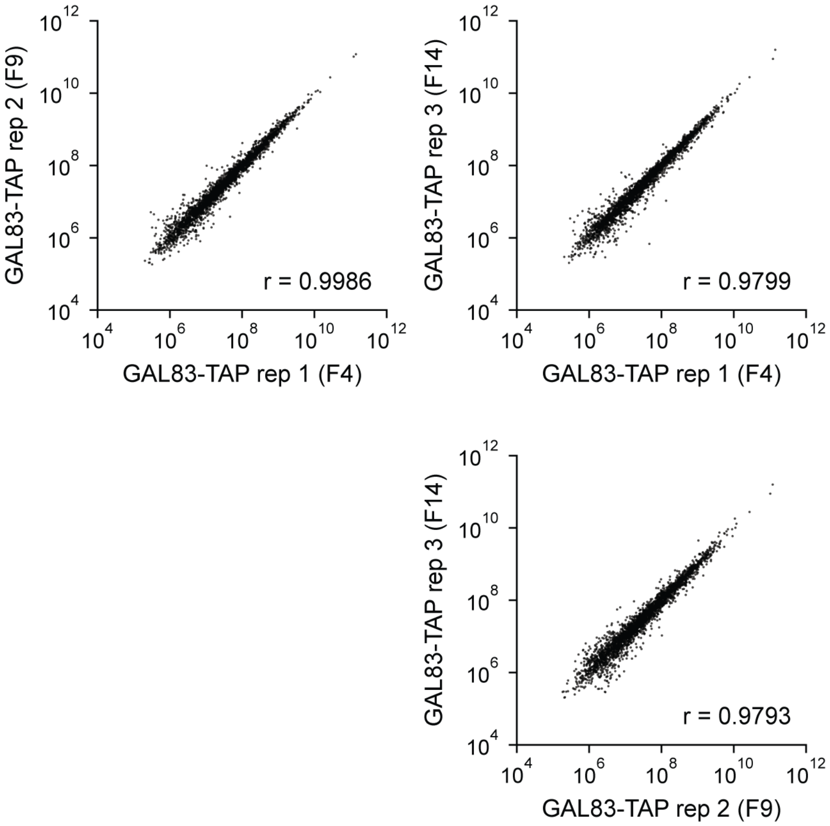

**Supplementary Figure S12. Pairwise comparison of LFQ protein abundances across XKS1-TAP biological replicates.** Scatterplots show protein abundances for the pairs of biological replicates indicated on the x- and y-axes. Only proteins with nonzero abundance values in both replicates were included in each comparison. Pearson correlation coefficients (r) are shown for each comparison.

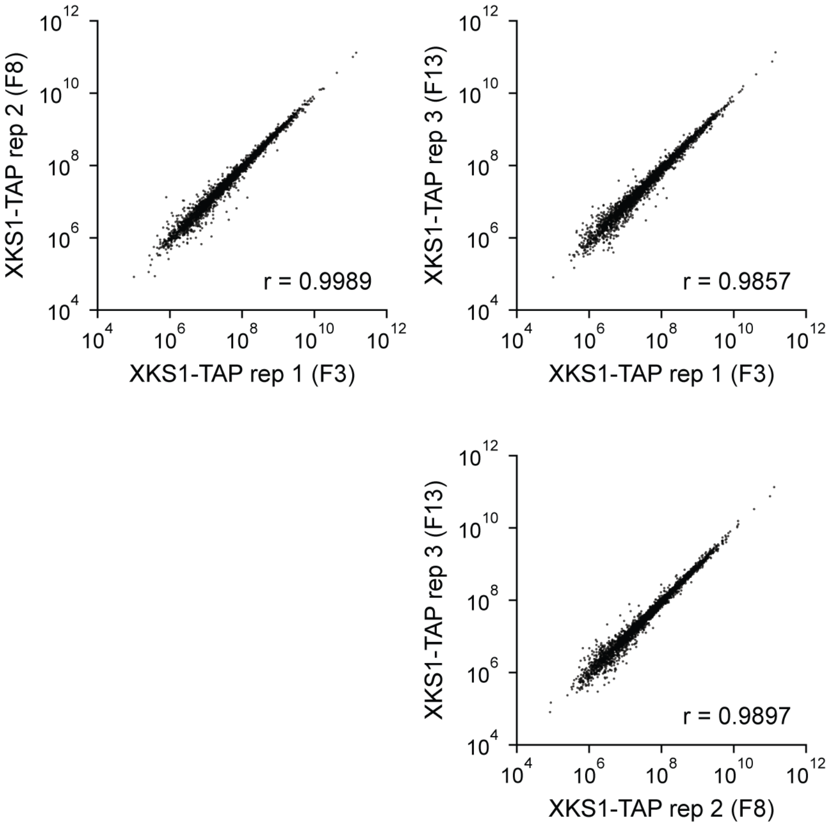

**Supplementary Figure S13. Grouped protein abundance histograms from LFQ-based affinity enrichment-mass spectrometry (AE-MS) of Dph2-TAP.** Histograms show the distributions of protein abundances for (A) DPH2-TAP and (B) the combined GAL83-TAP and XKS1-TAP controls (other TAP). Histogram bins are logarithmically spaced.

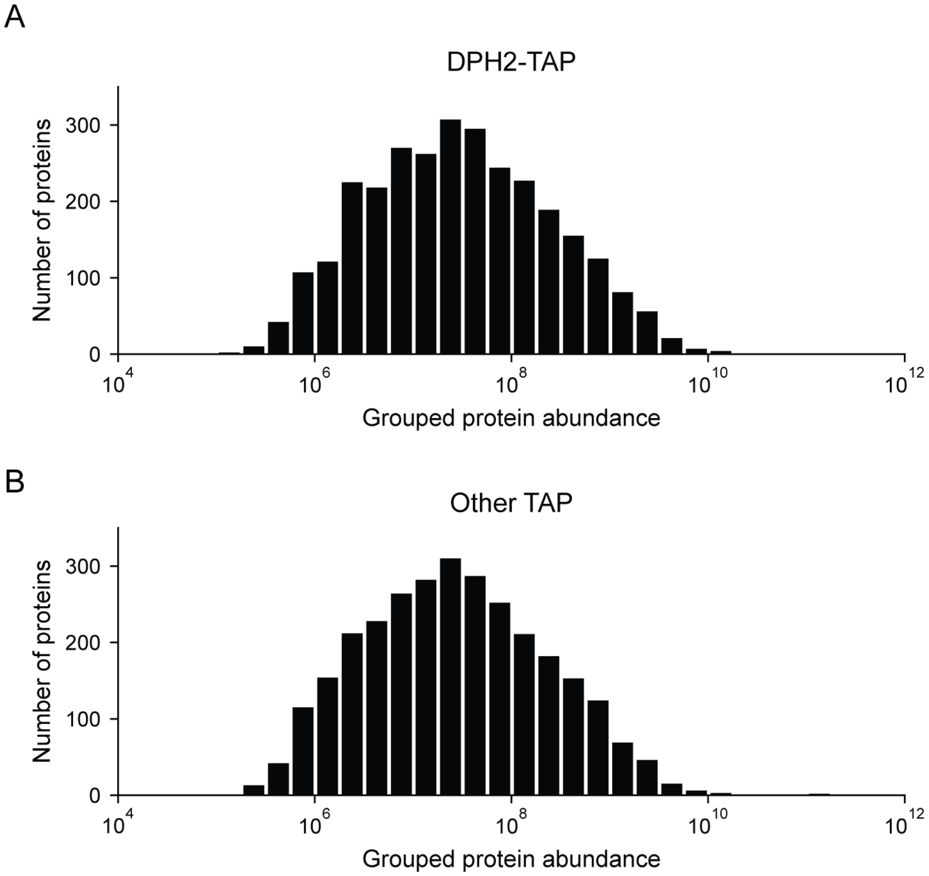

**Supplementary Figure S14. Coefficients of variation for LFQ-based affinity enrichment-mass spectrometry (AE-MS) of Dph2-TAP and controls.** (A) Distributions of protein-level coefficients of variation (CVs) across biological replicates of each yeast strain. Boxes indicate the interquartile range, horizontal lines indicate the median, and whiskers extend to the most extreme values within 1.5 times the interquartile range of the box boundaries. (B) Summary statistics for the CV distributions shown in (A). The distributions for DPH2-TAP, GAL83-TAP, and XKS1-TAP contain 2,937, 2,918, and 2,962 proteins, respectively.

A

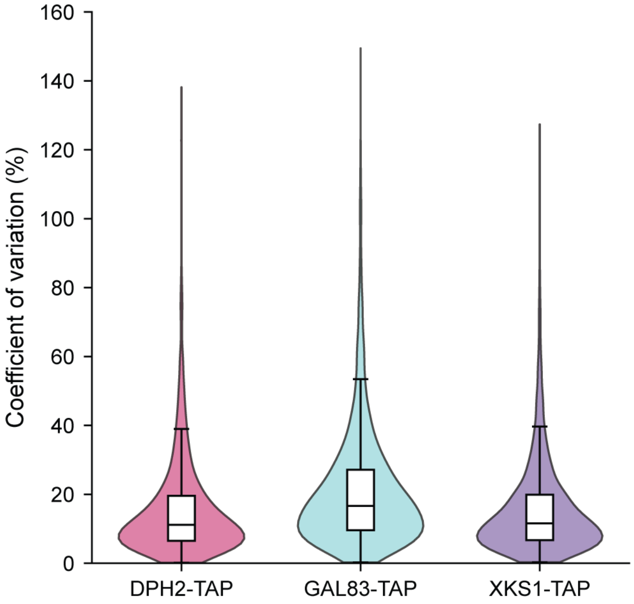


B

| Statistic | DPH2-TAP | GAL83-TAP | XKS1-TAP |
| --- | --- | --- | --- |
| Number of proteins | 2937 | 2918 | 2962 |
| Mean CV (%) | 15.99 | 21.08 | 15.89 |
| Median CV (%) | 11.17 | 16.64 | 11.59 |
| Proteins with CV < 10% (%) | 44.19 | 26.25 | 42.94 |
| Proteins with CV < 15% (%) | 63.98 | 44.35 | 62.73 |
| Proteins with CV < 20% (%) | 75.45 | 60.04 | 75.12 |

**Supplementary Figure S15. GO term analysis of proteins enriched in Dph2-TAP AE-MS experiments.** GO term analyses were performed using the *Saccharomyces* Genome Database GO Term Finder. All significantly enriched biological process (BP), molecular function (MF), and cellular component (CC) GO terms for proteins that were significantly enriched in Dph2-TAP vs. other TAP (Gal83-TAP and Xks1-TAP) are shown.

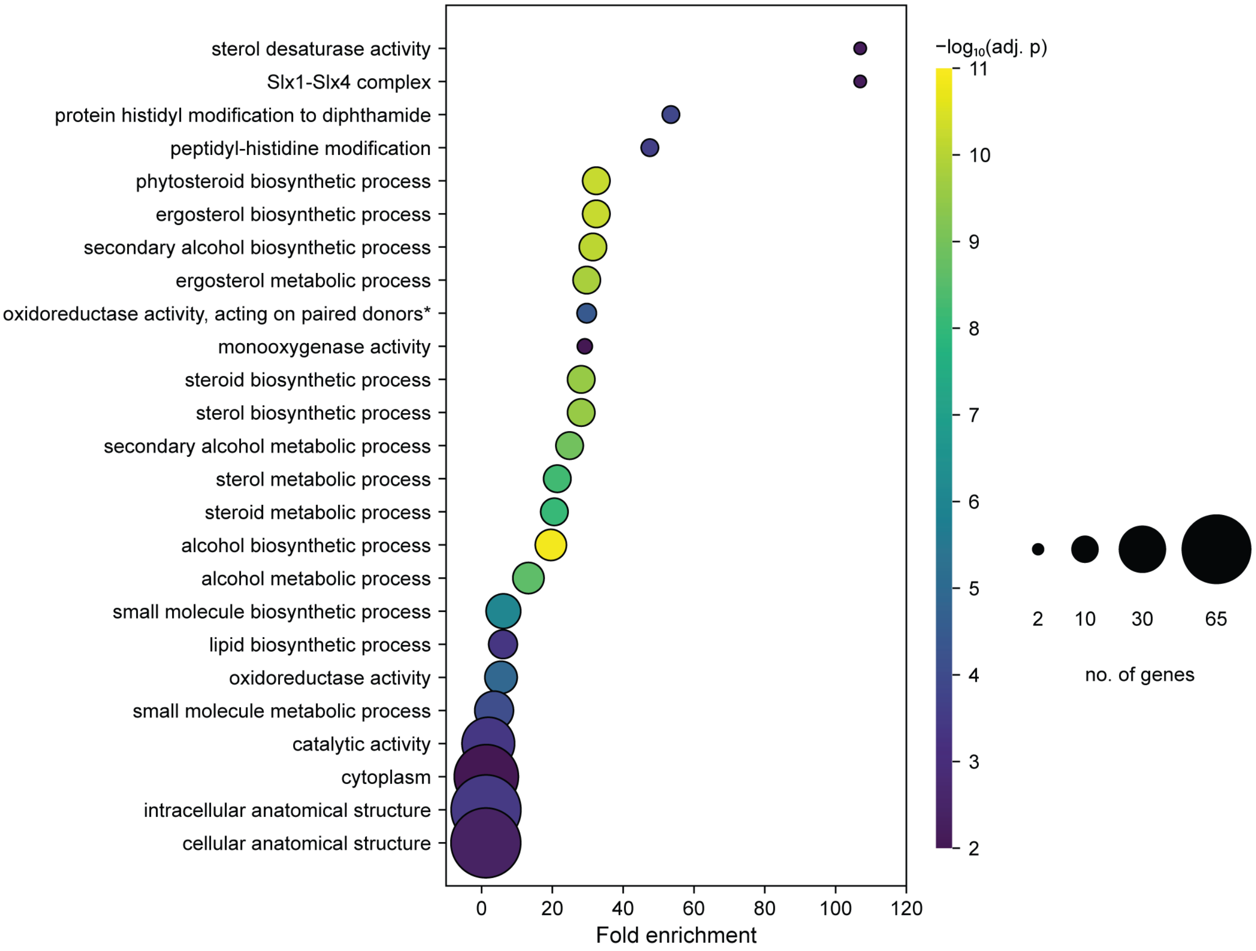

**Supplementary Figure S16. Expression and biotinylation activity of Dph2-TurboID fusion proteins.** The *dph2*Δ strain was transformed with Dph2-TurboID or TurboID constructs and grow in the presence or absence of biotin (50 µM). M, molecular weight markers; lane 1, Dph2-TurboID-V5; lane 2, V5-TurboID-Dph2; lane 3, TurboID-V5; lane 4, V5-TurboID; lane 5, empty vector. All fusion proteins were expressed under the control of the native *DPH2* promoter.

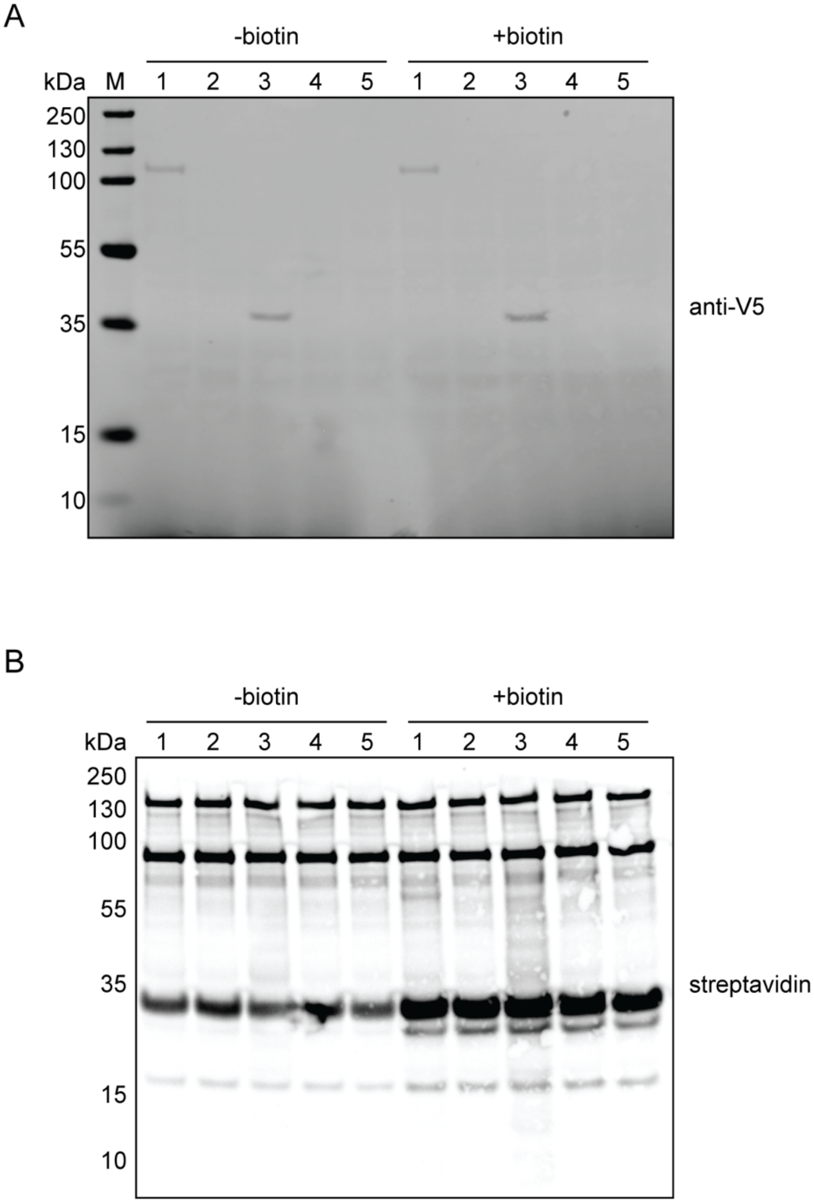

**Supplementary Figure S17. Quantification of TurboID in proximity labeling proteomics experiments.** Normalized TurboID protein abundances in Dph2-TurboID and TurboID samples from (A) TMT-based and (B) LFQ-based proteomics experiments. Bars are mean ± SD, and individual points represent biological replicates (n = 4 per condition). P-values were calculated using two-sided, unpaired Welch's t-tests.

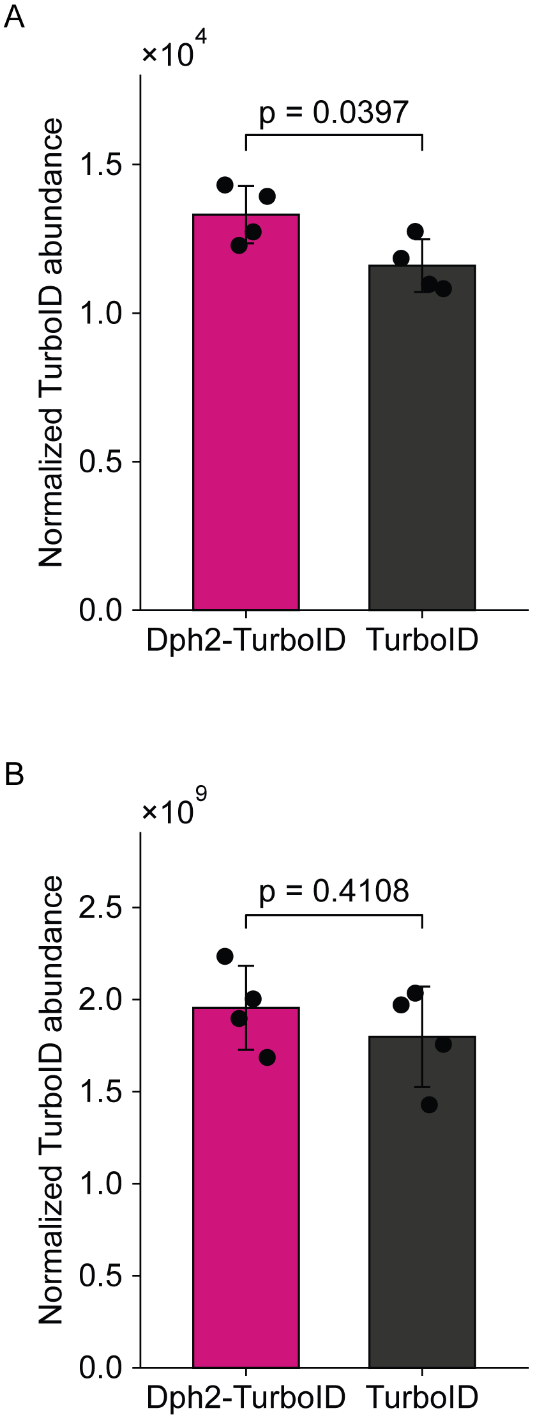

**Supplementary Figure S18. Sordarin sensitivity assays for yeast strains expressing TurboID and Dph2-TurboID fusion constructs.** Serial dilution spot assays were performed in the absence (left) or presence (right) of 2.5 µg/mL sordarin. The *dph2*Δ strain expressing Dph2-TurboID-V5 (top) was sordarin sensitive, indicating restoration of diphthamide biosynthesis, while *dph2*Δ strains transformed with plasmids encoding V5-TurboID-Dph2, TurboID-V5, V5-TurboID, or an empty vector (rows 2-5) were sordarin resistant, indicating disrupted diphthamide biosynthesis. All genes were placed under the native *DPH2* promoter.

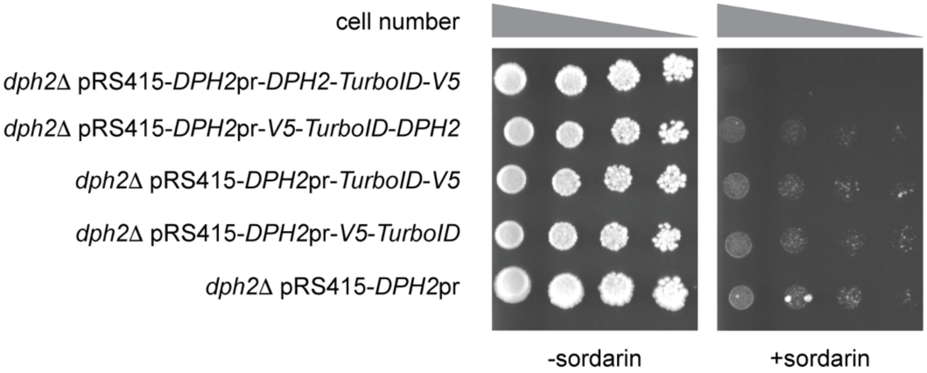

**Supplementary Figure S19. Pairwise comparison of TMT protein abundances across Dph2-TurboID proximity labeling biological replicates.** Scatterplots show normalized protein abundances for each pair of biological replicates, with TMT channels indicated in parentheses. Pearson correlation coefficients (r) are shown for each comparison.

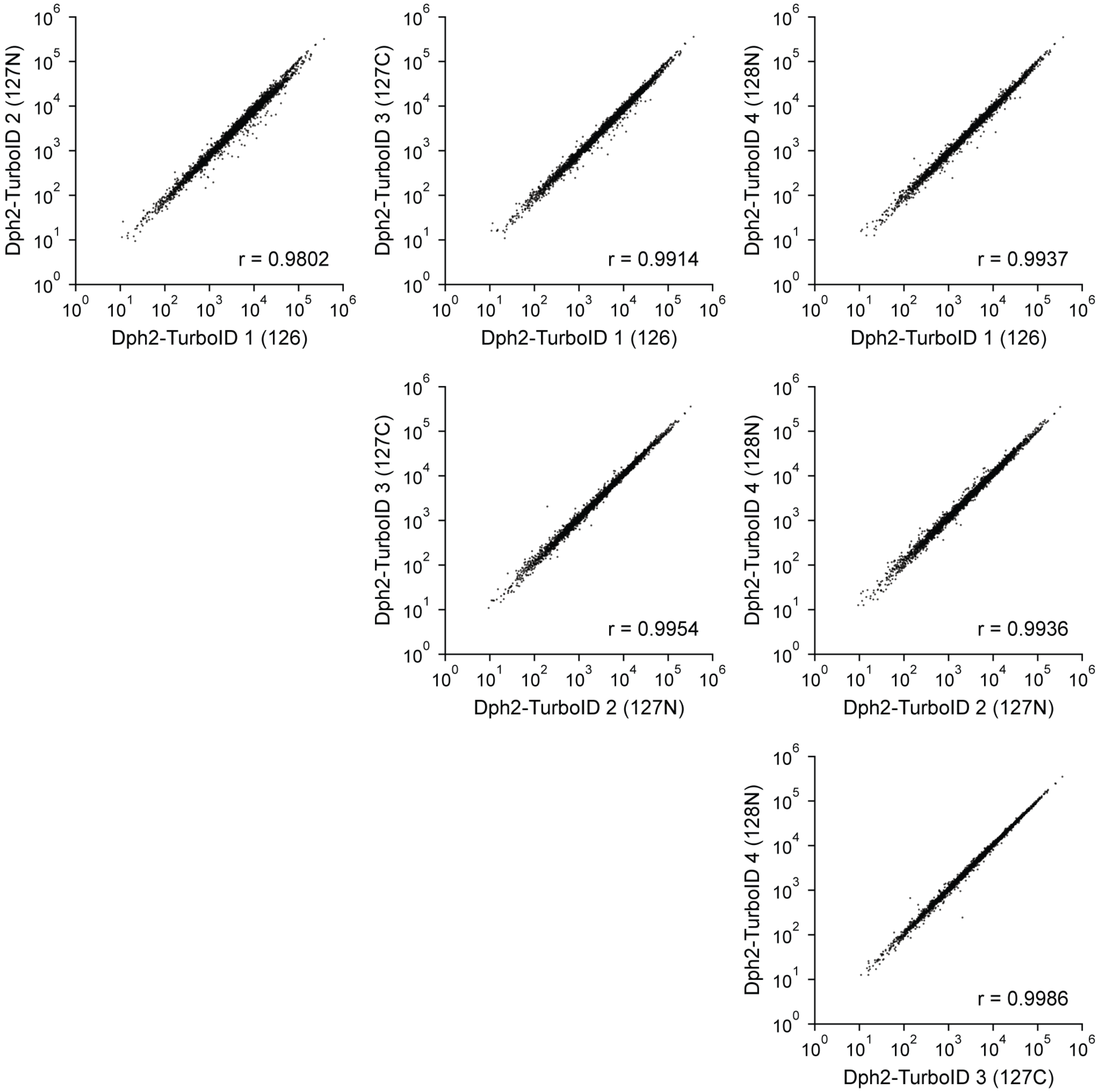

**Supplementary Figure S20. Pairwise comparison of TMT protein abundances across TurboID control proximity labeling biological replicates.** Scatterplots show normalized protein abundances for each pair of biological replicates, with TMT channels indicated in parentheses. Pearson correlation coefficients (r) are shown for each comparison.

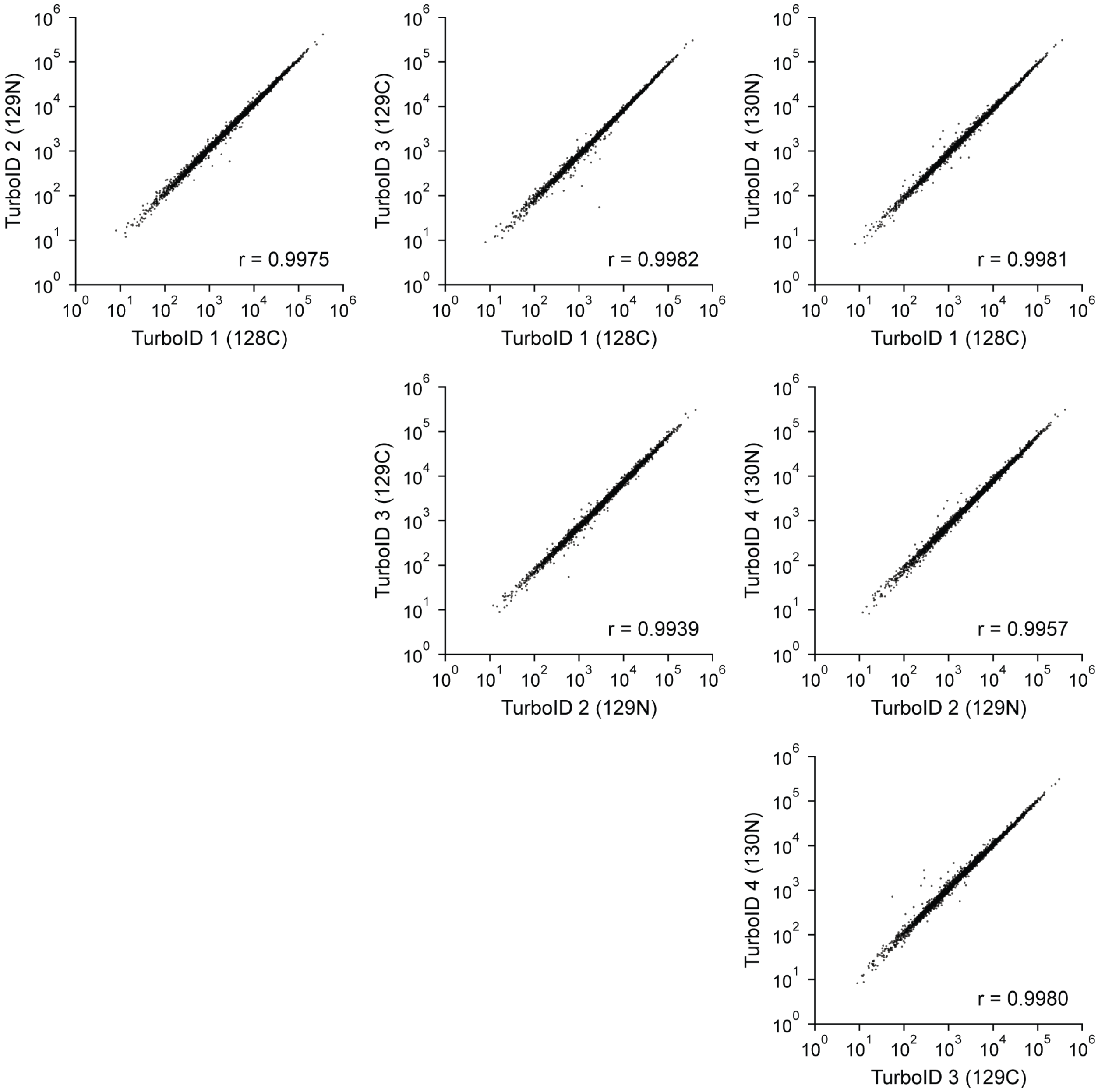

**Supplementary Figure S21. Grouped protein abundance histograms from TMT-based proximity labeling proteomics in cells expressing Dph2-TurboID or TurboID.** Histograms show the distributions of protein abundances for (A) Dph2-TurboID and (B) TurboID enrichment experiments.

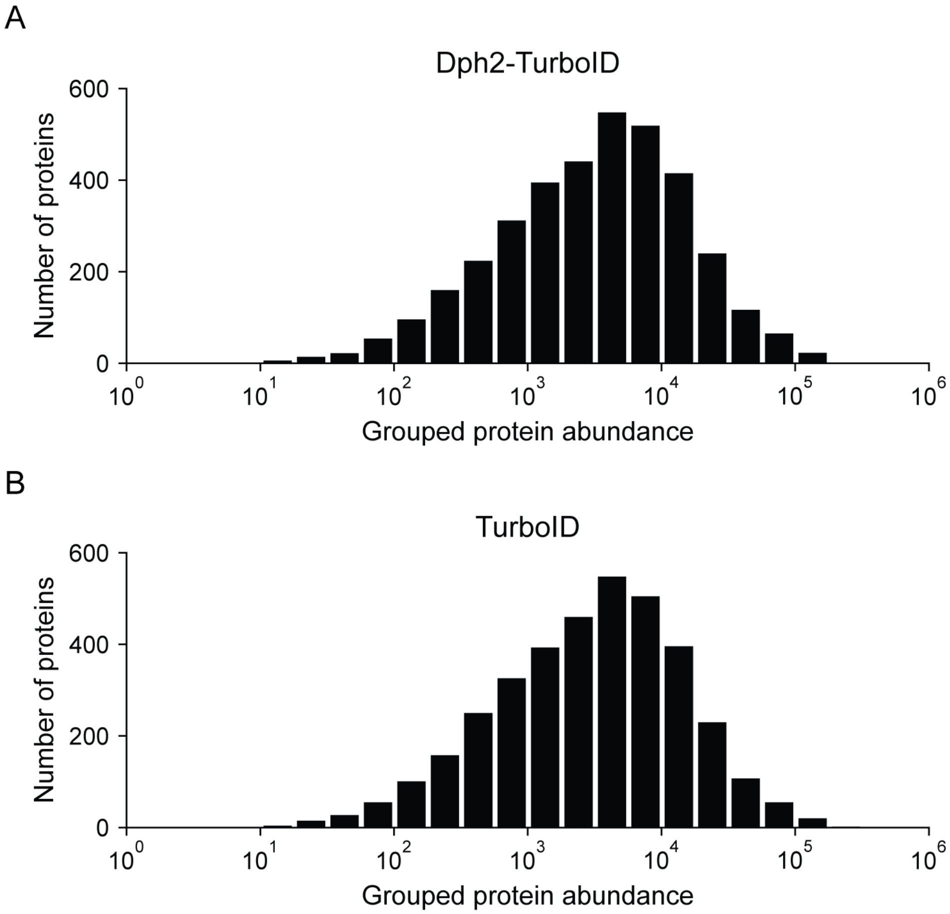

**Supplementary Figure S22. Coefficients of variation for TMT-based proximity labeling proteomics with Dph2-TurboID and TurboID.** (A) Distributions of protein-level coefficients of variation (CVs) across biological replicates of each yeast strain. Boxes indicate the interquartile range, horizontal lines indicate the median, and whiskers extend to the most extreme values within 1.5 times the interquartile range of the box boundaries. (B) Summary statistics for the CV distributions shown in (A). Distributions represent 3,654 proteins.

A

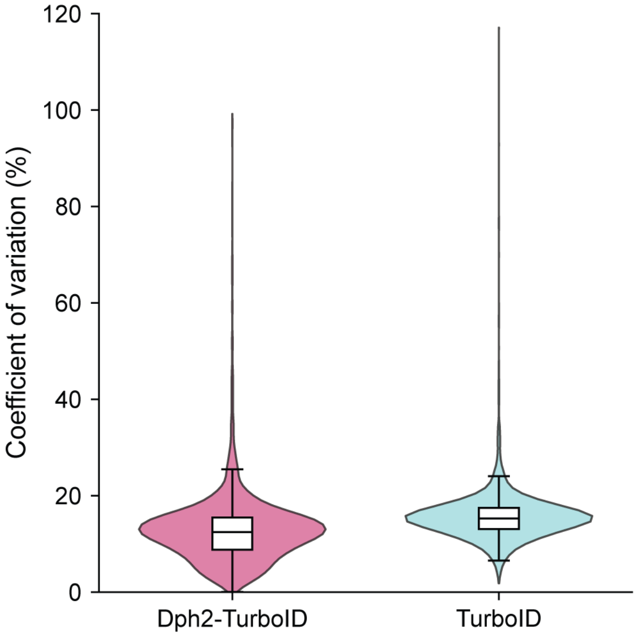


B

| | **Dph2-TurboID** | **TurboID** |
| --- | --- | --- |
| Number of proteins | 3,654 | 3,654 |
| Mean CV (%) | 12.84 | 15.61 |
| Median CV (%) | 12.45 | 15.29 |
| CV < 10% (%) | 30.98 | 7.14 |
| CV < 15% (%) | 70.99 | 46.09 |
| CV < 20% (%) | 92.06 | 90.18 |

**Supplementary Figure S23. Precursor isolation interference for TMT-based Dph2 proximity labeling proteomics.** (A) Distribution of isolation interference values across peptide-spectrum matches (PSMs). Isolation interference represents the percentage of ion current within the precursor isolation window that is not attributable to the target precursor. (B) Summary statistics for the isolation interference distribution shown in (A).

A

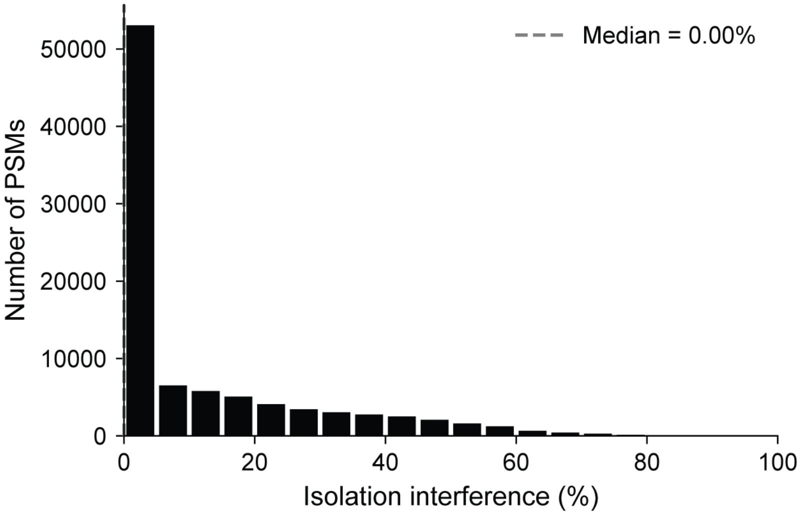



B

| Statistic | Value |
| --- | --- |
| Number of PSMs | 92,900 |
| Mean interference (%) | 11.69 |
| Median interference (%) | 0 |
| SD (%) | 17.23 |
| PSMs with 0% interference (%) | 52.46 |
| PSMs with interference < 10% (%) | 64.13 |
| PSMs with interference < 20% (%) | 75.83 |
| PSMs with interference < 30% (%) | 83.95 |

**Supplementary Figure S24. Proteomic interaction mapping of Dph2 using TMT-based TurboID enrichment.** Volcano plot showing relative protein abundance in Dph2-TurboID samples compared to unfused TurboID controls. The horizontal line indicates $p = 0.05$, and the vertical lines indicate ±2 SD of the $\log_2$ fold change distribution.

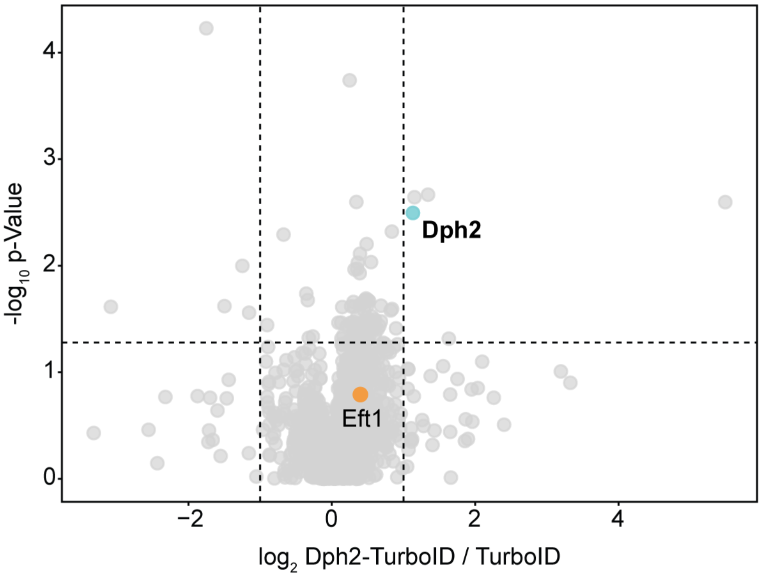

**Supplementary Figure S25. Pairwise comparison of LFQ protein abundances across Dph2-TurboID proximity labeling biological replicates.** Scatterplots show normalized protein abundances for each pair of biological replicates. Pearson correlation coefficients (r) are shown for each comparison.

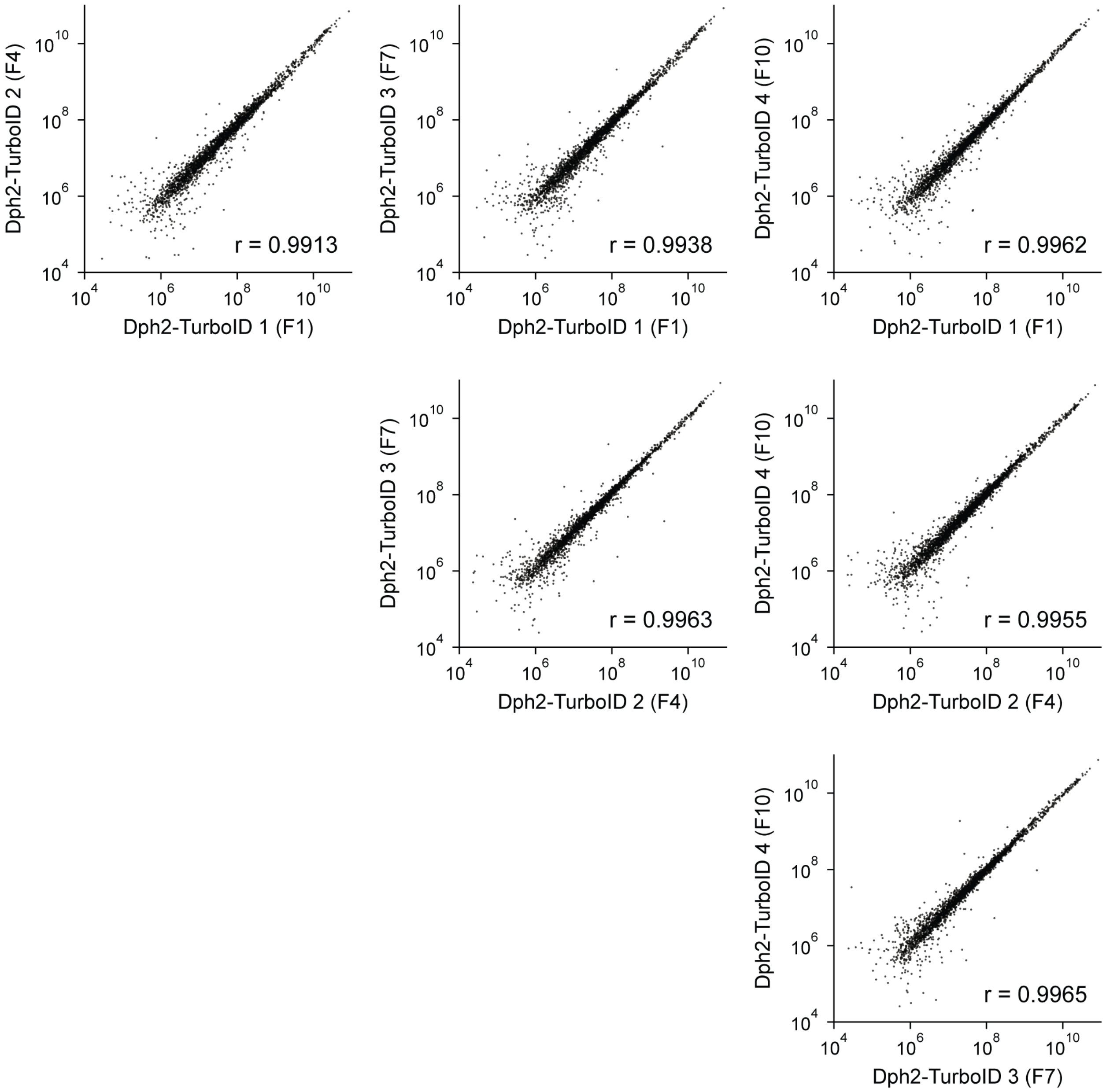

**Supplementary Figure S26. Pairwise comparison of LFQ protein abundances across unfused TurboID proximity labeling biological replicates.** Scatterplots show normalized protein abundances for each pair of biological replicates. Pearson correlation coefficients (r) are shown for each comparison.

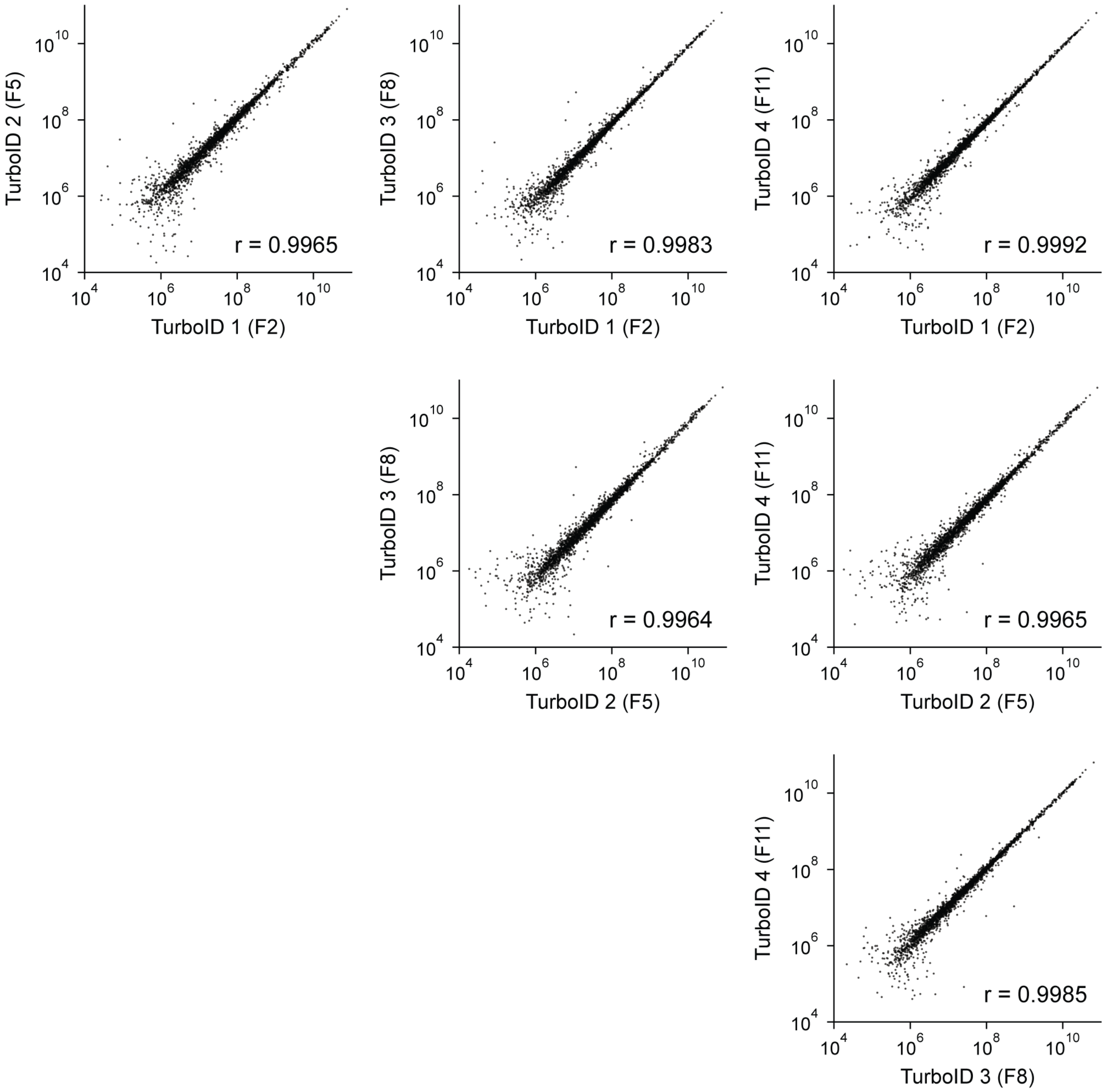

**Supplementary Figure S27. Grouped protein abundance histograms from LFQ-based proximity labeling proteomics in cells expressing Dph2-TurboID or TurboID.** Histograms show the distributions of protein abundances for (A) Dph2-TurboID and (B) TurboID enrichment experiments.

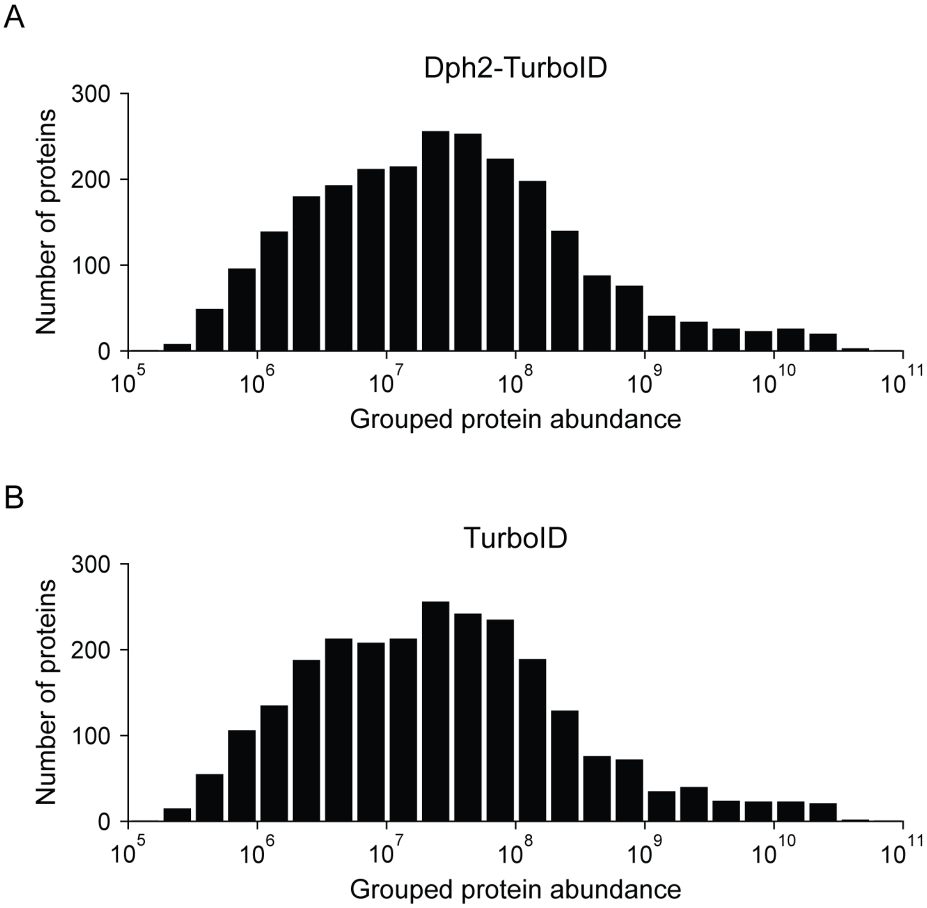

**Supplementary Figure S28. Coefficients of variation for LFQ-based proximity labeling proteomics with Dph2-TurboID and TurboID.** (A) Distributions of protein-level coefficients of variation (CVs) across biological replicates of each yeast strain. Boxes indicate the interquartile range, horizontal lines indicate the median, and whiskers extend to the most extreme values within 1.5 times the interquartile range of the box boundaries. (B) Summary statistics for the CV distributions shown in (A). Distributions represent 2,502 proteins.

A

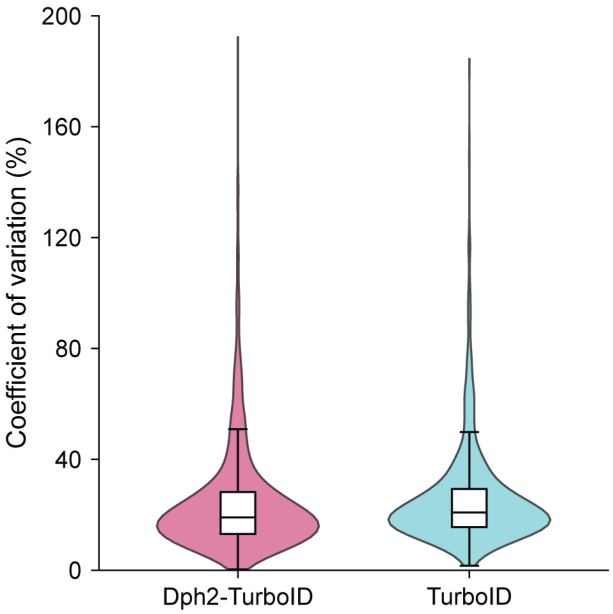


B

| | **Dph2-TurboID** | **TurboID** |
| --- | --- | --- |
| Number of proteins | 2,502 | 2,502 |
| Mean CV (%) | 25.04 | 26.15 |
| Median CV (%) | 19.03 | 20.84 |
| CV < 10% (%) | 14.15 | 6.39 |
| CV < 15% (%) | 33.01 | 22.1 |
| CV < 20% (%) | 53.24 | 45.76 |

**Supplementary Figure 29. Sensitivity of *dph1Δ-dph7Δ* strains to drugs targeting ergosterol biosynthesis or function.** Serial dilution spot assays showing growth in the presence of (A) lovastatin, (B) fluconazole, (C) fenpropimorph, and (D) nystatin. Control plates are shown on the left and treatment plates are shown on the right.

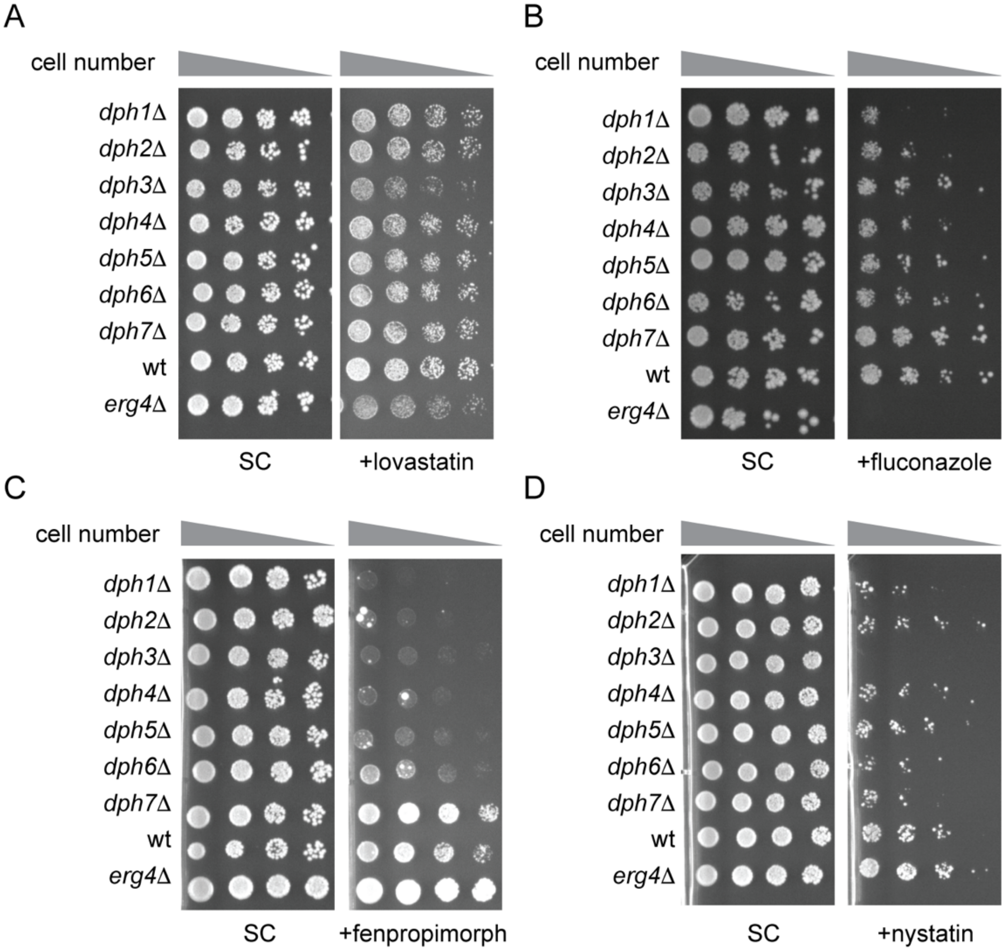

**Supplementary Figure S30. Ergosterol pathway drug sensitivity depends on Dph enzyme catalytic activity.** Serial dilution spot assays of *dph1*Δ, *dph2*Δ, and *dph6*Δ cells transformed with an empty vector (EV) or plasmids encoding the corresponding wild-type or catalytically inactive Dph enzyme. Cells were grown on SD -Leu medium in the presence or absence of sordarin, fluconazole, fenpropimorph, or nystatin. Sordarin served as a control to test whether wild-type and catalytically inactive variants restored diphthamide modification of EF2.

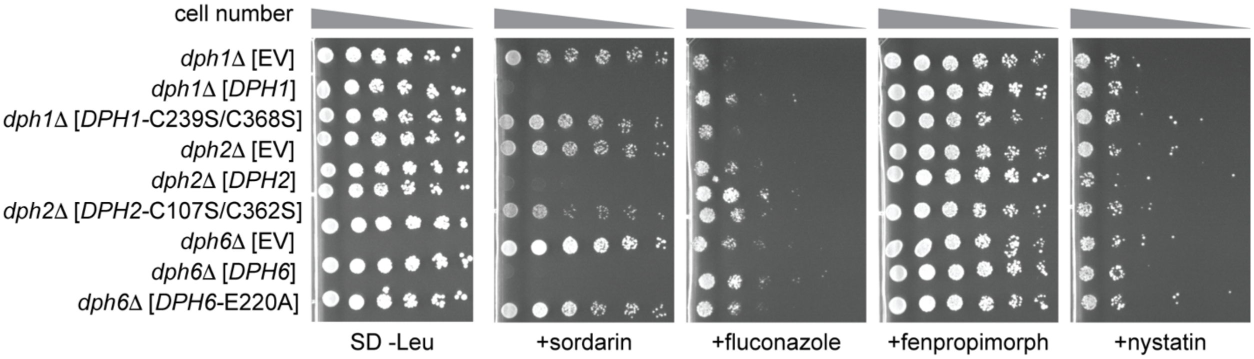

**Supplementary Figure S31. Sensitivity of *dph2*Δ to drugs that target protein trafficking.** Serial dilution spot assays of *DPH* deletion strains, wild-type yeast (BY4742), the brefeldin A sensitive mutant *erg4*Δ, and the monensin-sensitive mutant *tlg2*Δ. Cells were grown on synthetic complete (SC) medium in the absence (left) or presence of brefeldin A (center) or monensin (right). All plates contained 4.6% ethanol to control for the solvent used in drug treatments.

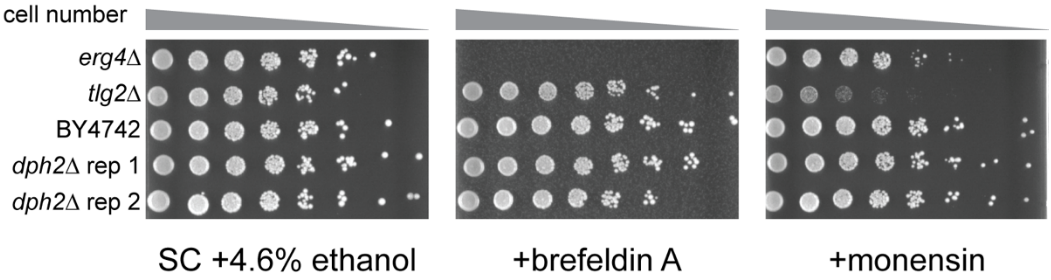

**Supplementary Figure S32. FM4-64 staining shows that *dph2Δ* has normal class A vacuolar morphology.** (A) FM4-64 pulse-chase labeling of vacuolar membranes in reference strains representing the different classes of vacuolar morphology (1, 2). (B) Vacuolar membrane labeling in WT, *dph2Δ*, and *dph7Δ* cells using the same approach.

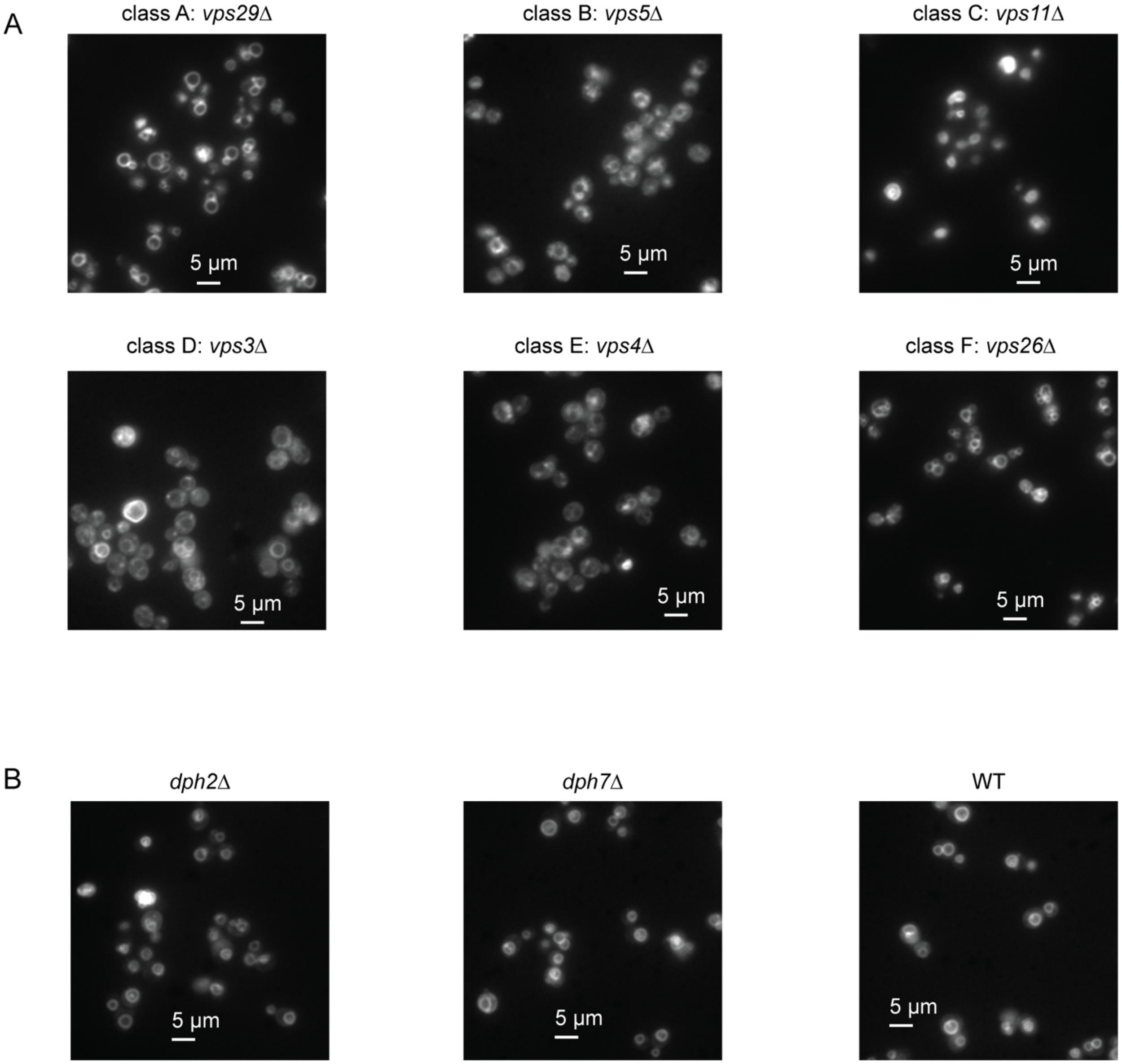

**Supplementary Figure S33. Calcofluor white sensitivity of *DPH1-7* deletion strains.** Serial dilution spot assays of *DPH* gene deletion strains (*dph1*Δ-*dph7*Δ), wild-type yeast (BY4742), the calcofluor white-sensitive mutant *erg4*Δ, and the calcofluor white resistant mutant *bst1*Δ. Cells were grown on YPD medium in the presence or absence of 50 µg/mL calcofluor white for 3 days prior to imaging.

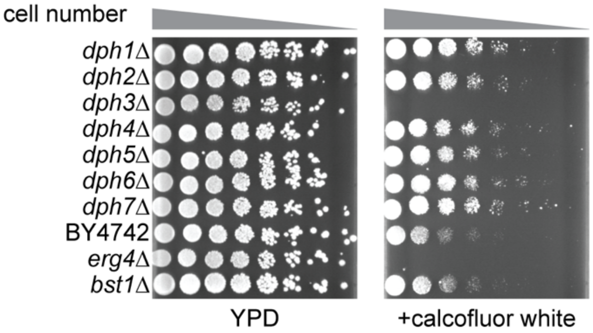

**Supplementary Figure S34. Canavanine sensitivity of *DPH1-7* deletion strains.** Serial dilution spot assays of *DPH* gene deletion strains (*dph1Δ-dph7Δ*), wild-type yeast (BY4742), and the canavanine-resistant mutant *snx4Δ*. Cells were grown on SC -Arg medium in the absence (left) or presence of canavanine (2, 2.5, or 3 µg/mL). Plates were imaged after 3, 4, and 5 days of growth.

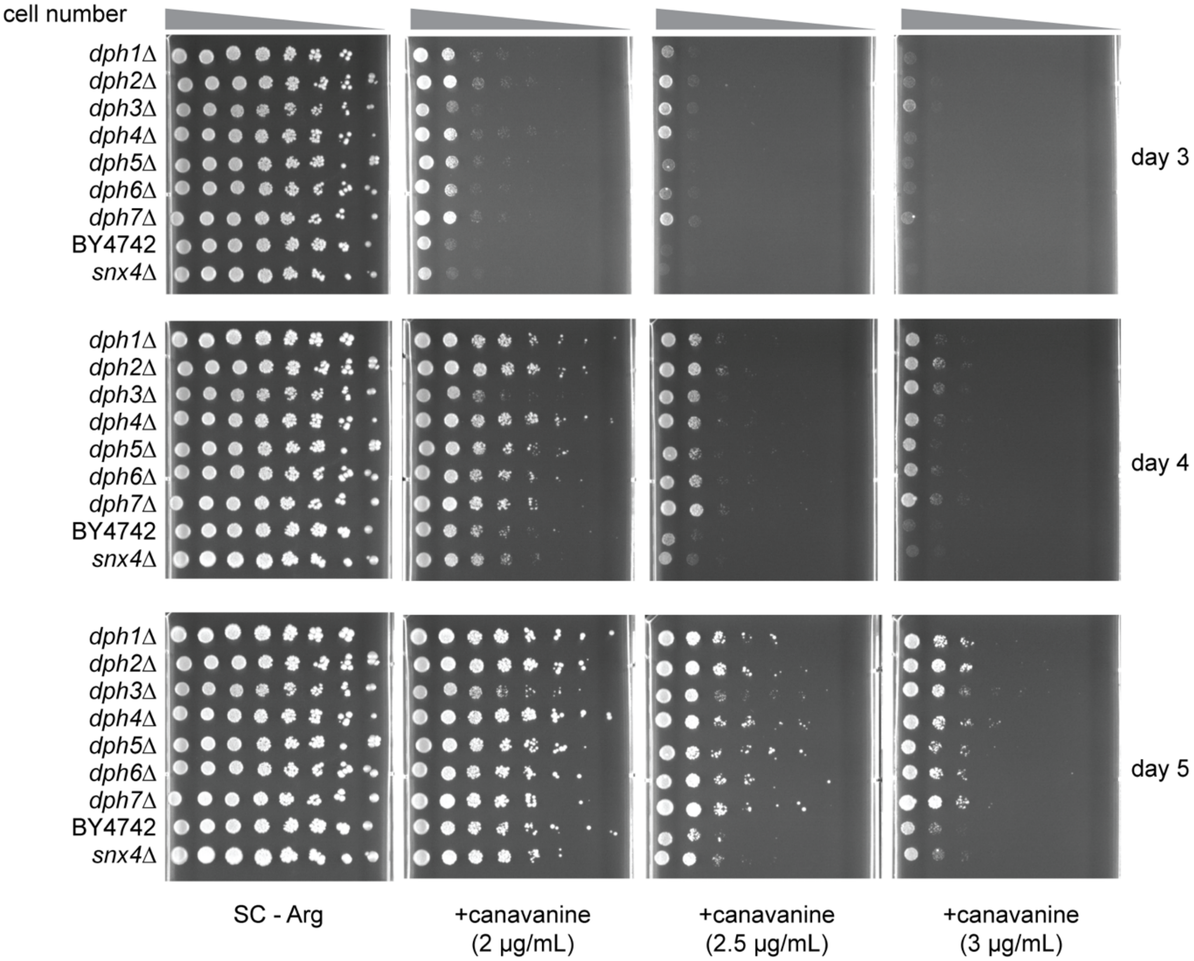

**Supplementary Figure S35. Global thermal melting profiles of WT and *dph2*Δ yeast proteomes.** Median normalized relative protein abundances at each temperature are shown for four biological replicates of (A) WT and (B) *dph2*Δ yeast. Each biological replicate was quantified in a separate TMT experiment.

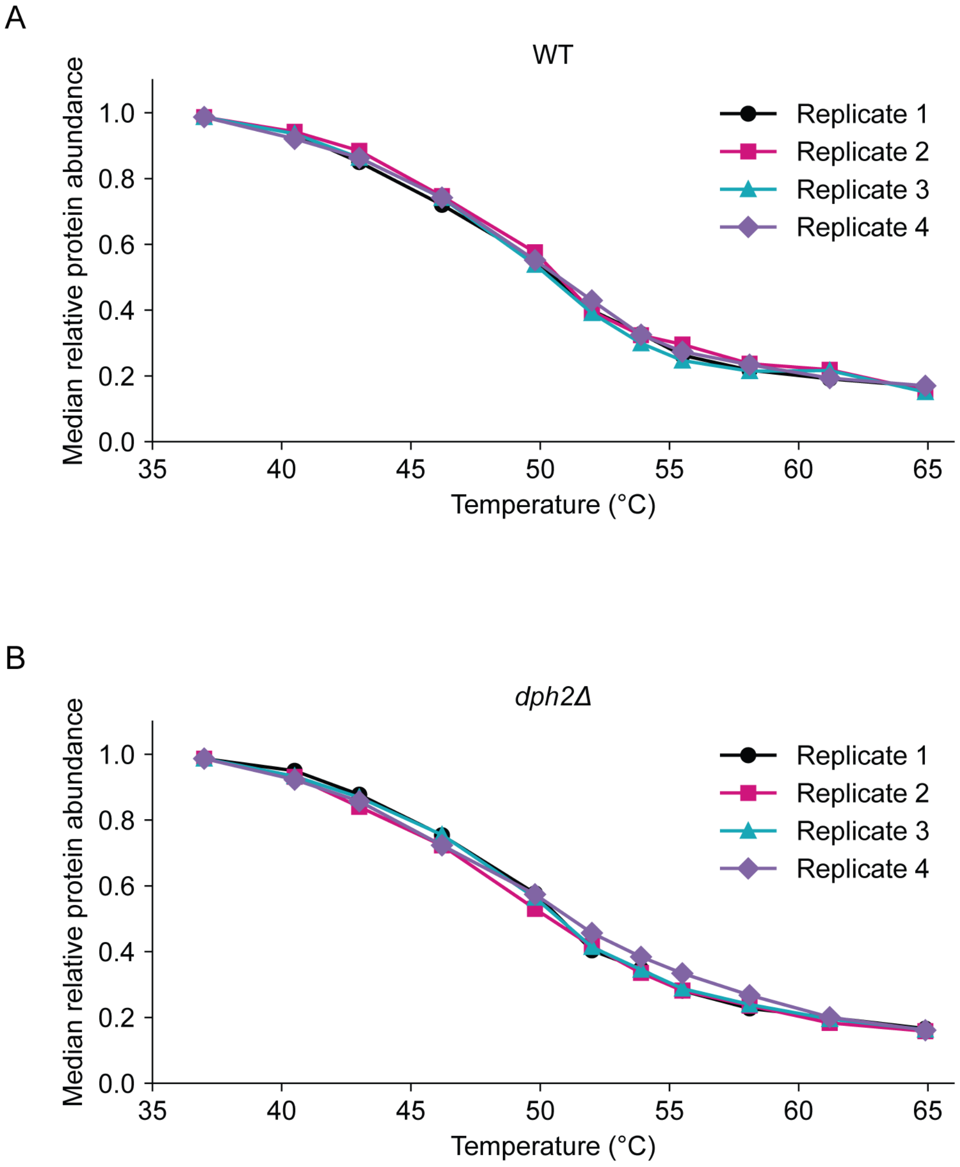

**Supplementary Figure S36. Statistical diagnostics for NPARC analysis of thermal proteome profiling data.** (A) Empirical distribution of *F*-statistics (gray) overlaid with the theoretical *F*-distribution calculated using empirically estimated degrees of freedom (magenta). (B) Distribution of unadjusted p-values obtained from NPARC analysis (gray). The horizontal magenta line indicates the expected probability density under the null hypothesis.

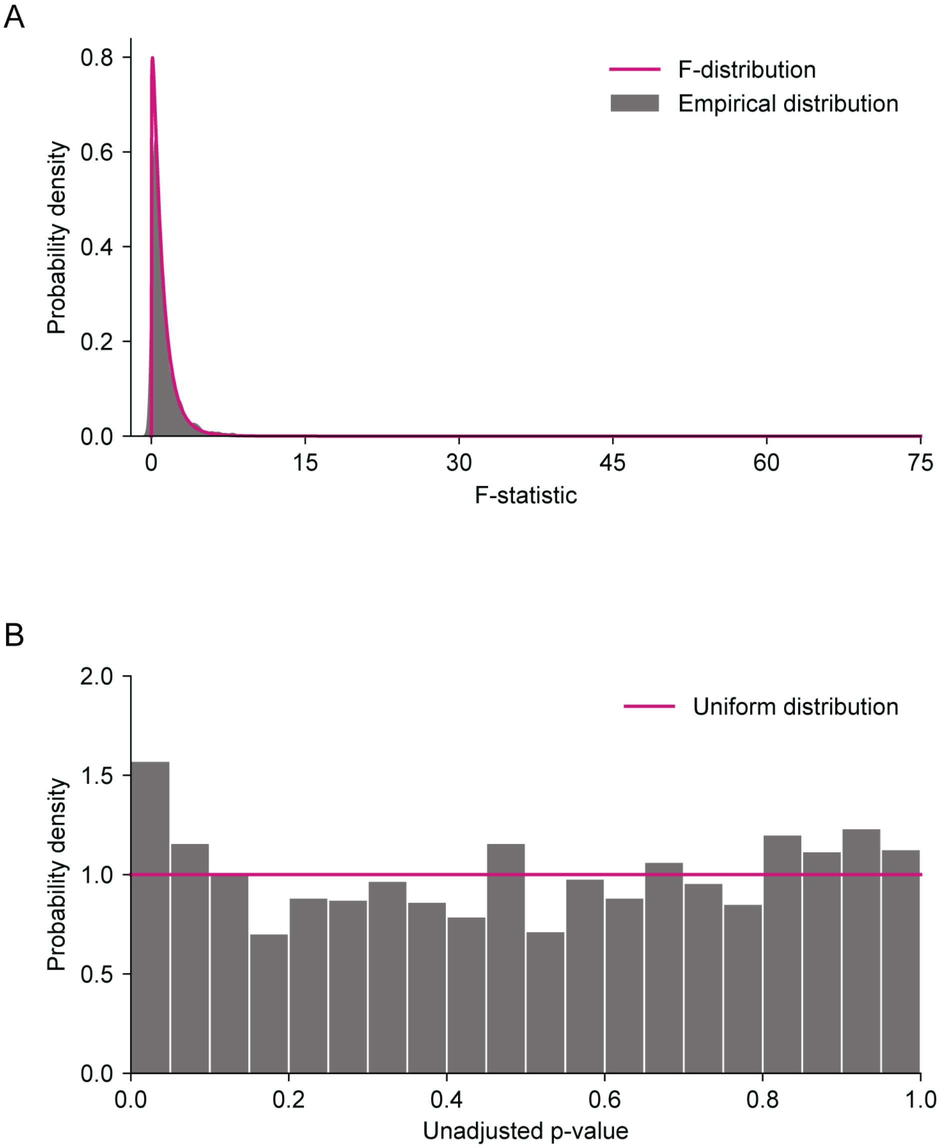
